# A cell-type-resolved expression map of the plasma proteomic signature of frailty

**DOI:** 10.64898/2026.12.17.775026

**Authors:** Yaoyao Dong, Mingzheng Li, Qianyu Wang, Mengyao Yin, Congying Xie, Linxi Li

## Abstract

Frailty is a multisystem syndrome of ageing, and a recent proteome-wide association study of 50,506 UK Biobank participants identified 1,339 plasma proteins associated with the frailty index. Which cells express these proteins is unresolved. We mapped the 1,339 proteins to the tissues and cell types whose gene expression is highest, using GTEx v8 (54 tissues), an organ-system expression dictionary (21 systems), the Human Protein Atlas (HPA) single-cell-type atlas (155 cell types) and Tabula Sapiens (182 cell types). At the organ-system level only liver survived multiple-testing correction (50 of 79 liver-specific genes; odds ratio [OR] 2.06, q = 0.027), and an independent HPA liver tissue-enriched list replicated the enrichment (OR 2.28, P = 5.3 × 10−5; empirical P = 0.0001). By count of top-expressing cell types, genes whose top cell type was a hepatocyte (80 observed vs 34.8 expected; empirical P = 1e−4), enterocyte (50 vs 24.7), Kupffer cell (27 vs 9.7), Hofbauer cell (32 vs 10.9) or fibroblast (15 vs 2.7) were over-represented after matching on expression level (18 of 27 cell types at q < 0.05), and hepatocyte enrichment replicated in Tabula Sapiens (39 vs 26.3; empirical P = 0.0074). By expression mass, however, pancreatic acinar (4.03%) and oesophageal apical cells (4.01%) ranked above hepatocytes (2.60%), and HPA cell-type specificity scores did not differ (P = 0.44); 27 of 127 hepatocyte-top genes were HPA liver protein-enriched (OR 27.6). Of 1,324 matched genes, 46.8% were annotated as secreted (vs 12.5% of all HPA genes, OR 7.81). The frailty proteome is therefore expression-consistent with several secreted-protein sources rather than with one dominant cell type.

## Introduction

Frailty is a state of diminished physiological reserve that exposes older adults to falls, disability, hospitalisation and death [1–4]. The deficit-accumulation frailty index (FI) treats frailty as the proportion of deficits present and predicts adverse outcomes across cohorts [4,59–61]. A genome-wide association study of the frailty index has implicated brain pathways [18]. Validated deficit indices have been used to estimate the prevalence of frailty in community samples [13], to track frailty trajectories [35], and to show that the rate of deficit accumulation is roughly constant across adult life [36]. Proposed biomarkers span inflammatory, metabolic and proteomic measures [5–7], and epidemiological risk factors include lifestyle and socioeconomic exposures [30]. Healthy lifestyle factors have been associated with lower mortality [62], and metabolomic ageing clocks have been proposed as ageing biomarkers [63]. A gerophysiological perspective emphasises the maintenance of healthy ageing [37]. The self-reinforcing nature of age-related damage has been framed as a vicious cycle [34]. With populations ageing, biomarkers that connect frailty to the biology of specific tissues are needed [1,2,38].

Plasma proteomics has provided such biomarkers at scale [8–12,14,16]. Plasma proteome profiles change non-linearly across the lifespan [39], and proteomic ageing clocks and integrative analyses of the plasma proteome have been described [67,68]. Biomarkers of ageing have been reviewed and their validation discussed [31,32]. Multi-omic profiling has also been used to define body-mass-index-associated health phenotypes [66]. Cell-type-resolved analyses of ageing proteins have so far been smaller in scale: 71 proteins identified by Mendelian randomisation across five ageing phenotypes were mapped to GTEx tissues and to human liver single-cell types [78], and organ- and cell-type-specific biological-age clocks have been built from plasma proteomics and wearables [79]. Several studies have reported circulating proteins associated with frailty or with frailty-related outcomes [8–12,29], including large UK Biobank analyses [12,14,33]. Jia et al. recently performed a proteome-wide association study of the frailty index in 50,506 UK Biobank participants and reported 1,339 frailty-associated plasma proteins, a proteomic frailty score, and tissue-level enrichment of the signature [77]. That study described organ-level enrichment (following an organ-specific plasma proteome dictionary) and examined single-cell expression for two Mendelian-randomisation hub proteins only. Building on that organ-level map, we ask a narrower question: which cell types express the genes encoding these 1,339 proteins most highly, and does the pattern exceed an expression-matched null? To our knowledge, no previous study has resolved the full 1,339-protein frailty signature across cell types against an expression-matched null.

Plasma proteins are secreted from tissues throughout the body, and the cellular source of a plasma protein can be approximated from the tissue- or cell-type-restricted expression of its gene [17,20,41,72]. Organ-specific proteomic ageing models and plasma proteomic ageing clocks have been built on this idea [17,19,20,64,69]. However, assigning large proteomic signatures to cell types requires an explicit null: highly expressed genes, or genes with very tissue-restricted expression, can be enriched for technical reasons, and atlas-level cell-type choices differ between tissues [74,75].

Large population resources including UK Biobank [40,42,56] and TwinGene [43], and Olink-based proteomic platforms [57,58], have enabled these studies. Mendelian randomisation [44,54], summary-data-based integration [70] and colocalisation [55] have been used to prioritise candidate causal proteins within the parent study [77]. Here we build a cell-type-resolved expression map of the frailty proteome. We integrate the 1,339-protein signature of Jia et al. [77] with GTEx v8 [73], an organ-system expression dictionary built from the same resource [20], the HPA single-cell-type data [72], and Tabula Sapiens [71]. We test organ-system and cell-type enrichment against expression-matched null distributions, examine the secreted-protein constraint, quantify continuous expression specificity with τ [74], and replicate the leading cell-type finding in an independent single-cell atlas and an independent tissue-level list.

## Results

### Results 1 — A cell-type-resolved framework for 1,339 frailty-associated plasma proteins

We started from the 1,339 proteins reported by Jia et al. [77]. Their direction was overwhelmingly positive: 1,208 proteins had β > 0 (higher in frailty) and 131 had β < 0 (Fig. 1b). Of the 1,339 genes, 1,305 (97.5%) were present in GTEx v8 median TPM data, 1,324 (98.9%) in the HPA single-cell-type table, and 1,325 (99.0%) in Tabula Sapiens (Fig. 1c). We treated each gene as annotated by its top-expressing cell type (the cell type with the highest expression), counted the genes assigned to each cell type, and compared the counts with 10,000 expression-matched random gene sets drawn with the same decile distribution of maximum expression (Fig. 1d). The framework maps where the frailty signature is expressed (Fig. 1a).

**Fig. 1:**
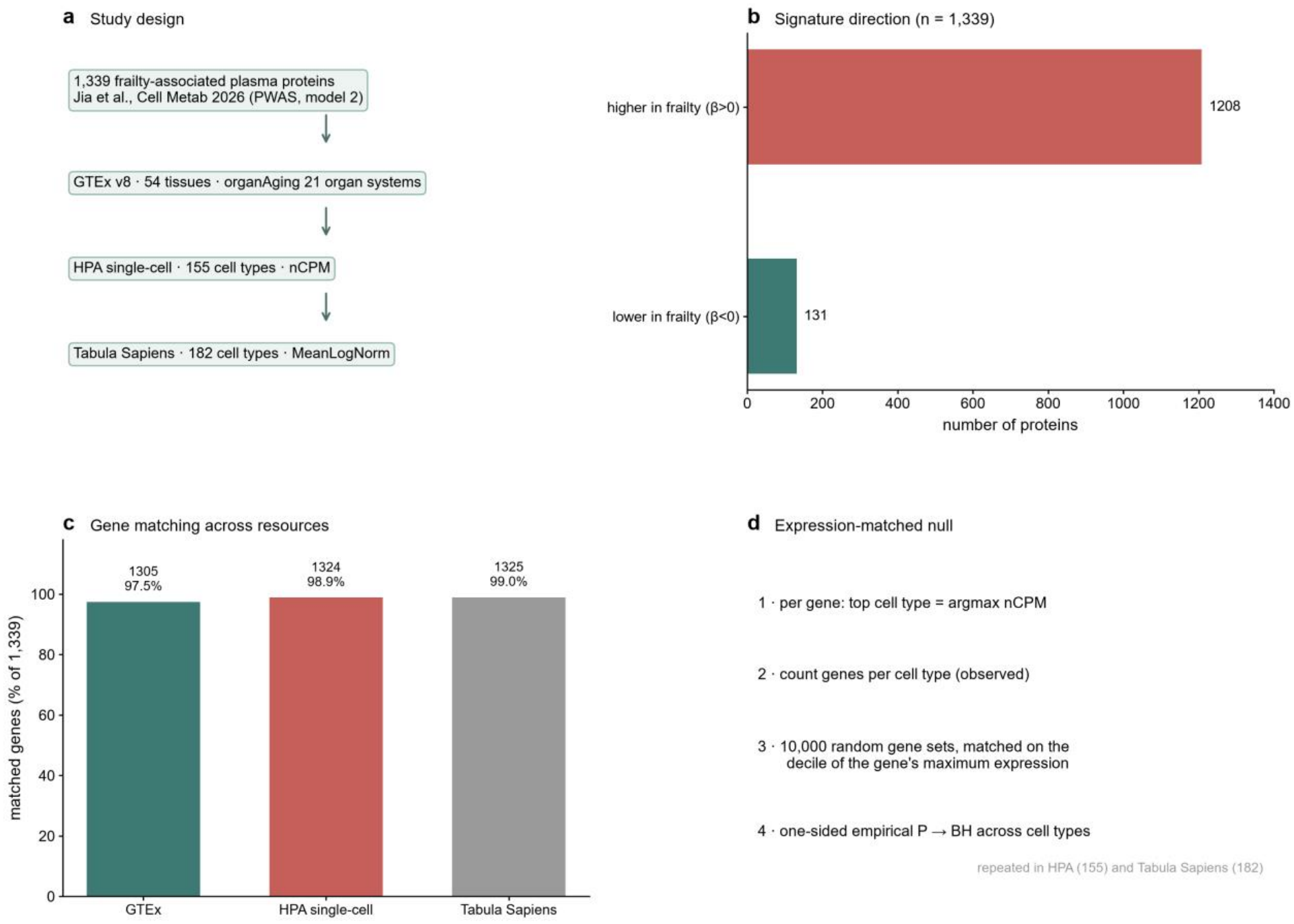
Study design and data resources. (a) Schematic: 1,339 frailty-associated plasma proteins (Jia et al., Cell Metab 2026) mapped through GTEx v8/organAging organ systems, HPA single-cell (155 cell types) and Tabula Sapiens (182 cell types). (b) Direction of the signature: 1,208 proteins β > 0 (higher in frailty) and 131 β < 0. (c) Gene matching across resources: GTEx 1,305, HPA single-cell 1,324, Tabula Sapiens 1,325 of 1,339. (d) Expression-matched null logic: top cell type per gene (argmax nCPM) → observed count → 10,000 decile-matched random gene sets → one-sided empirical P → BH.

Using the organ-system dictionary (21 organ systems), 260 of 1,339 frailty genes (19.4%) were organ-specific, the same proportion as among all 2,911 measured proteins (566/2,911, 19.4%) (Fig. 2d). The originally reported 24.1% (323/1,339) was obtained with a different (18-system) organ list and was not reproduced with the dictionary used here.

**Fig. 2:**
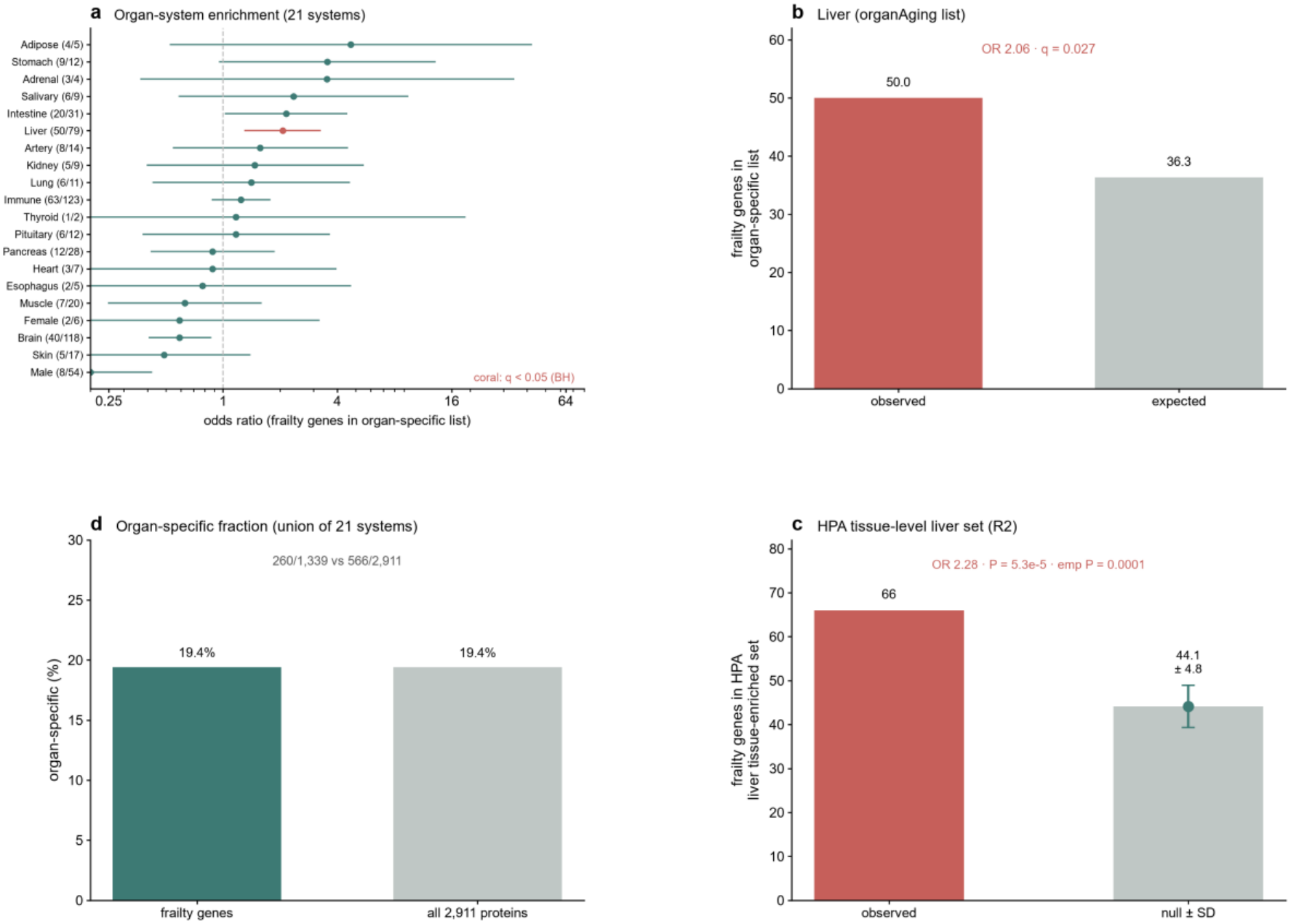
Organ-level enrichment. (a) Odds ratios (95% CI) for the 21 organAging organ systems; only liver survives BH (q = 0.027). (b) Liver: 50 observed vs 36.3 expected frailty genes. (c) Independent HPA tissue-level liver list: 66 of 101 observed vs 44.1 ± 4.8 expected (empirical P = 0.0001). (d) Organ-specific fraction among frailty genes and all 2,911 proteins (19.4% both).

### Results 2 — Liver is the only organ-system signal that survives correction

We tested the 21 organ systems for enrichment of frailty genes. Liver was the only organ that survived Benjamini–Hochberg correction: 50 of 79 liver-specific genes were frailty genes (OR 2.06, q = 0.027; Fig. 2a), vs 36.3 expected (Fig. 2b). Intestine (OR 2.15, P = 0.029) and stomach (OR 3.54, P = 0.041) were nominally enriched but did not survive correction. In an independent tissue-level list from the HPA (liver tissue-enriched genes), 66 of 101 were frailty genes (OR 2.28, P = 5.3 × 10−5), well above the expression-matched null of 44.1 ± 4.8 (empirical P = 0.0001; Fig. 2c).

### Results 3 — Top-expressing cell types are hepatocytes, enterocytes and myeloid cells

At the cell-type level (HPA, 155 cell types), 18 of the 27 cell types tested were enriched at q < 0.05 (Fig. 3a). Genes whose top-expressing cell type was a hepatocyte showed the largest excess by count: 80 genes observed vs 34.8 ± 5.6 expected (empirical P = 1e−4; Fig. 3b). Enrichment was also seen for enterocytes (50 vs 24.7), Kupffer cells (27 vs 9.7), Hofbauer cells (32 vs 10.9), fibroblasts (15 vs 2.7), macrophages (6 vs 0.9), NK cells (18 vs 6.6), monocytes (14 vs 5.1) and pancreatic acinar cells (21 vs 10.0). Direction-control cell types were depleted rather than enriched (neutrophils 56 vs 67.7; early spermatids 21 vs 51.7; Fig. 3c), and all 27 tested cell types are shown against the identity line in Fig. 3d.

**Fig. 3:**
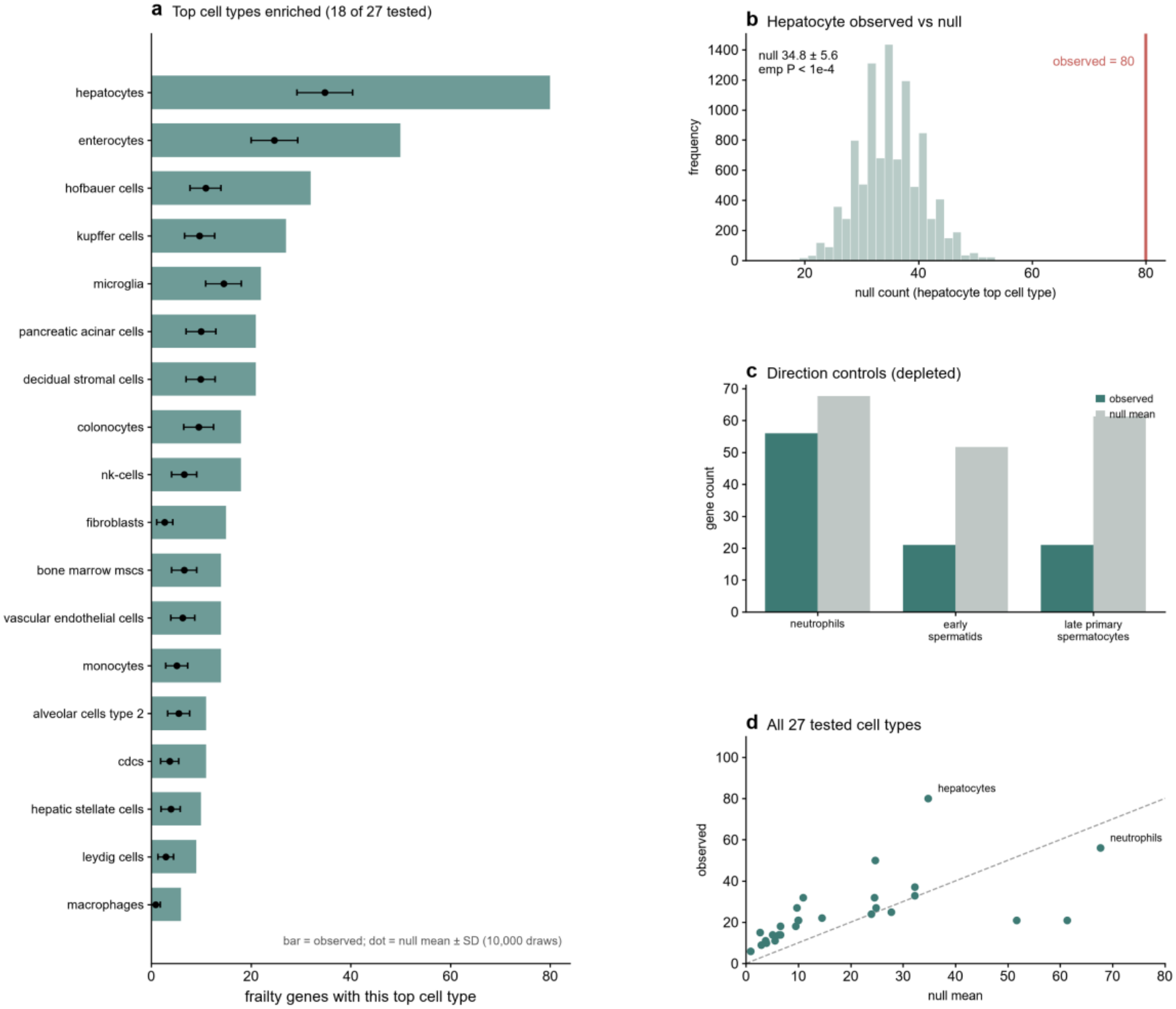
HPA single-cell top-cell-type enrichment. (a) Observed (bar) vs expression-matched null mean ± SD (dot) for the 18 significant cell types. (b) Hepatocyte null distribution with observed 80. (c) Direction controls: neutrophils, early spermatids and late primary spermatocytes are depleted. (d) All 27 tested cell types, observed vs null mean.

### Results 4 — The signal is not an expression-level or secretion artefact

Consistent with their plasma location, 620 of 1,324 matched frailty genes (46.8%) had an HPA secretome annotation, vs 12.5% of all HPA genes (OR 7.81, P = 9 × 10−228; 298 were annotated “Secreted to blood”; Fig. 4a). Restricting the analysis to secreted proteins, the cell-type enrichment persisted: hepatocytes OR 1.74 (P = 0.0029), enterocytes 2.24, Hofbauer cells 4.11, decidual stromal cells 2.93, fibroblasts 2.92 and Kupffer cells 2.67 (Fig. 4b). Continuous expression specificity was modestly higher for frailty genes than for all measured proteins: GTEx tissue τ 0.861 vs 0.831 (P = 2.6 × 10−6; Fig. 4c) and HPA cell-type τ 0.957 vs 0.925 (P = 6 × 10−47; Fig. 4d), compared with non-frailty proteins. An expression-matched null restricted to secreted proteins confirmed the attenuation: with 620 secreted frailty genes against 2,528 secreted HPA genes, hepatocytes were 46 observed vs 35.5 ± 4.8 expected (empirical P = 0.018), enterocytes 20 vs 12.1 (P = 0.0066), Hofbauer cells 17 vs 7.7 (P = 0.0003), decidual stromal cells 15 vs 8.4 (P = 0.0095) and fibroblasts 14 vs 7.2 (P = 0.0030); pancreatic acinar cells (15 vs 14.3; P = 0.47) and syncytiotrophoblasts (19 vs 16.0; P = 0.23) did not remain significant under this constraint.

**Fig. 4:**
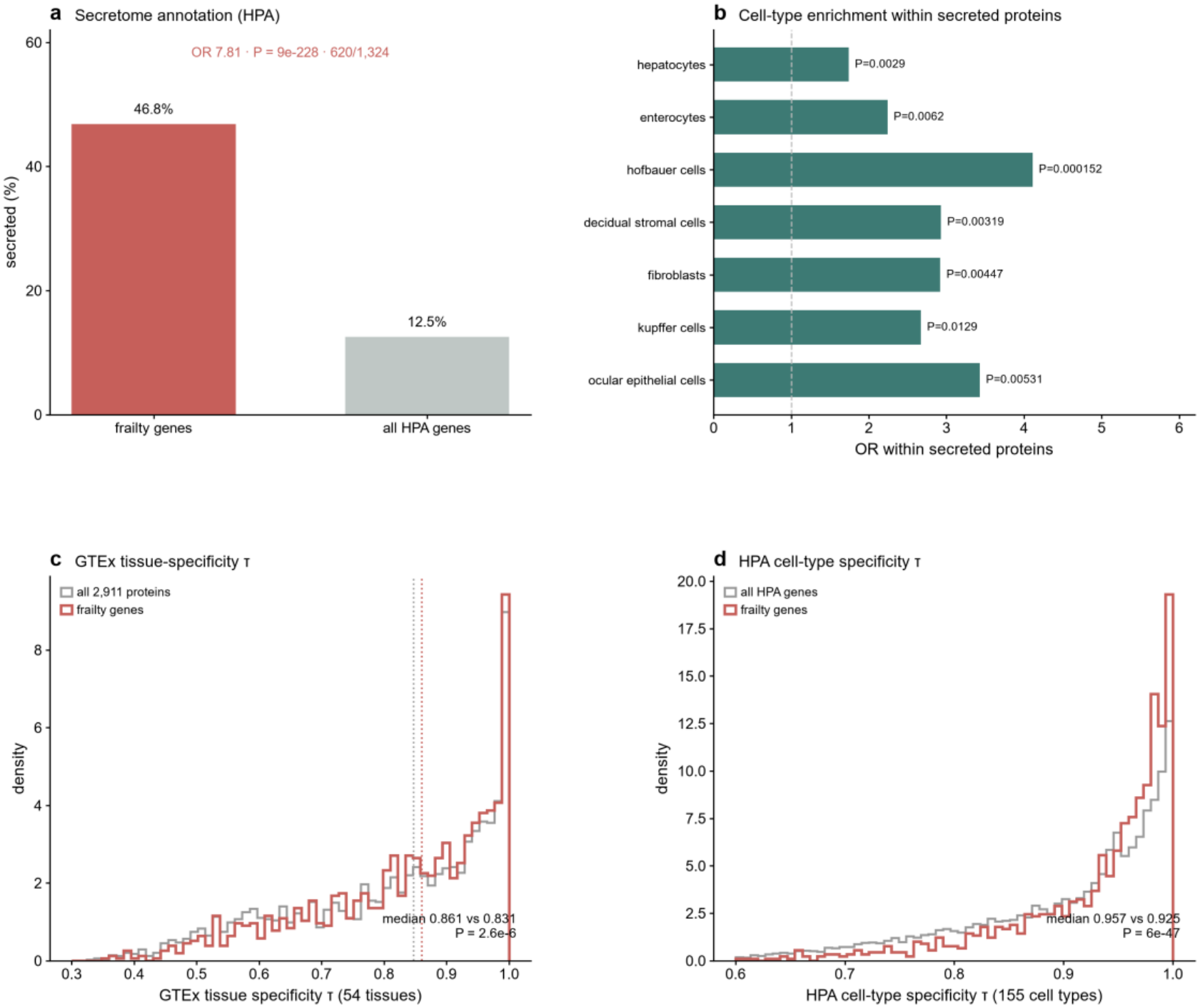
Secretome constraint and expression specificity. (a) Secreted fraction: 46.8% of frailty genes vs 12.5% of all HPA genes. (b) Cell-type enrichment restricted to secreted proteins (OR; P values). (c) GTEx tissue-specificity τ, frailty genes vs all 2,911 proteins (histogram); medians 0.861 (frailty) and 0.831 (non-frailty). (d) HPA cell-type τ (histogram: all HPA genes); medians 0.957 (frailty) and 0.925 (non-frailty).

### Results 5 — Replication in an independent single-cell atlas and an independent organ list

We repeated the top-cell-type analysis in Tabula Sapiens (60,606 genes × 182 cell types; 1,325/1,339 matched). Hepatocyte enrichment replicated: 39 observed vs 26.3 ± 4.8 expected (empirical P = 0.0074; Fig. 5a), as did enterocytes (46 vs 27.6; P = 0.0007), fibroblasts (29 vs 13.8; P = 0.0003), macrophages (25 vs 6.9; P = 0.0001) and monocytes (32 vs 13.0; P = 0.0001; Fig. 5b,c). Kupffer cells and Hofbauer cells have no corresponding label in Tabula Sapiens and could not be tested there (Fig. 5d). Together with the independent HPA liver tissue-level list (Results 2; Fig. 2c), the leading signal — liver/hepatocyte — replicates across two atlases and two levels of annotation.

**Fig. 5:**
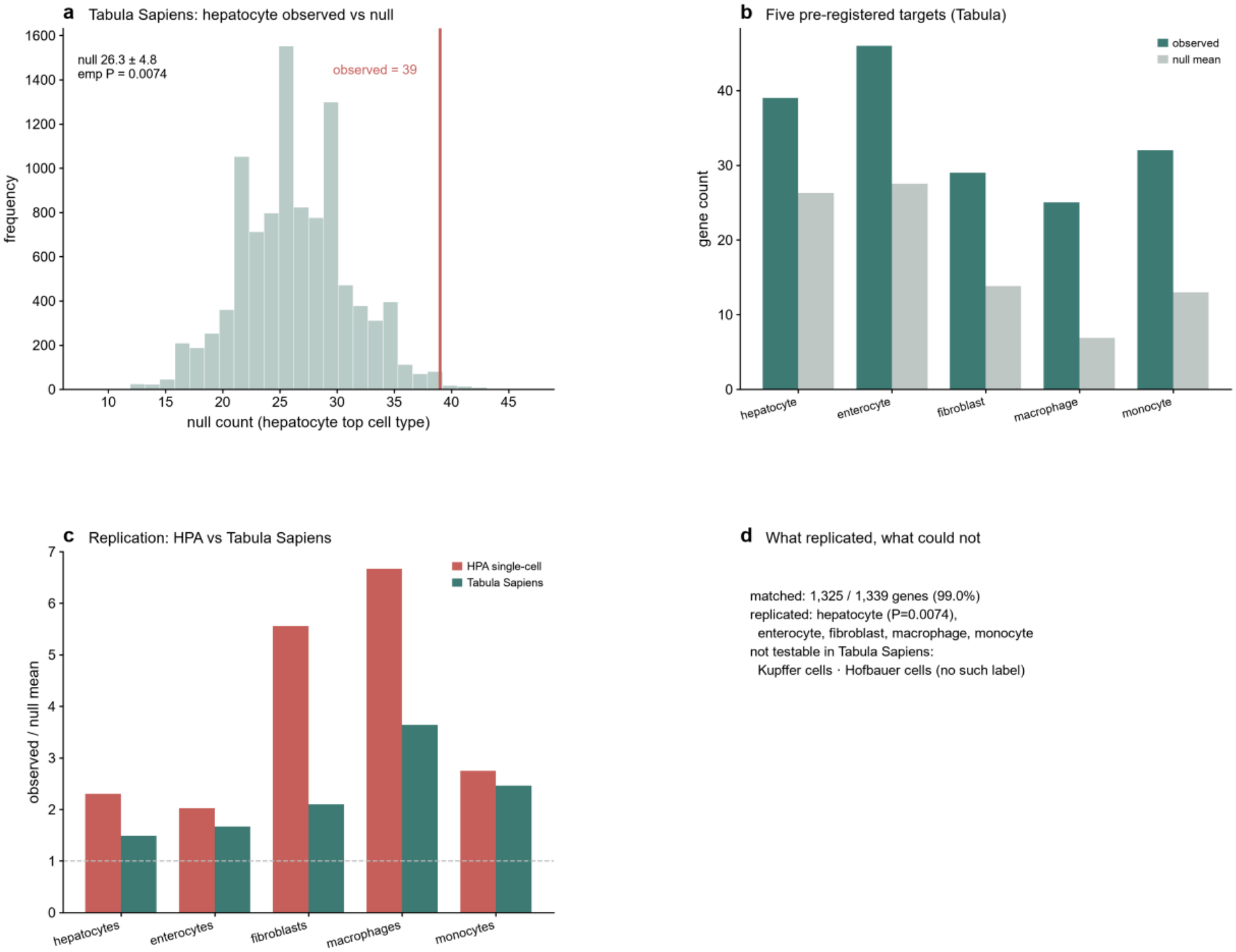
Replication in Tabula Sapiens. (a) Hepatocyte null distribution with observed 39 (empirical P = 0.0074). (b) Five pre-registered targets: observed vs null mean. (c) Observed/null mean for HPA and Tabula Sapiens. (d) Replicated and non-testable cell types.

### Results 6 — Robustness to signature definition

The hepatocyte-top enrichment was not an artefact of the significance threshold. Using the continuous Model 2 β across all 2,911 proteins, genes whose top cell type was a hepatocyte (n = 127) had larger β than the remaining proteins (median 0.0234 vs 0.0140; P = 3.5 × 10−5). Removing the ten most highly expressed hepatocyte-top genes left 70 hepatocyte-top genes against an expression-matched null of 34.4 (empirical P = 1e−4). The 167 age-interaction proteins were weakly enriched among hepatocyte-top genes (13 of 127; OR 1.92; P = 0.030; 164 proteins with an HPA cell-type assignment: OR 1.97; P = 0.026; Fig. 6d); the 16 sex-interaction proteins were not (2 of 127; OR 3.13; P = 0.155). In contrast, the LASSO coefficients of the proteomic frailty score across its ten models did not differ between hepatocyte-top genes and the rest (mean |coefficient| 9.4 × 10−4 vs 8.5 × 10−4; P = 0.58; 89 of 127 hepatocyte-top genes had coefficient entries).

**Fig. 6:**
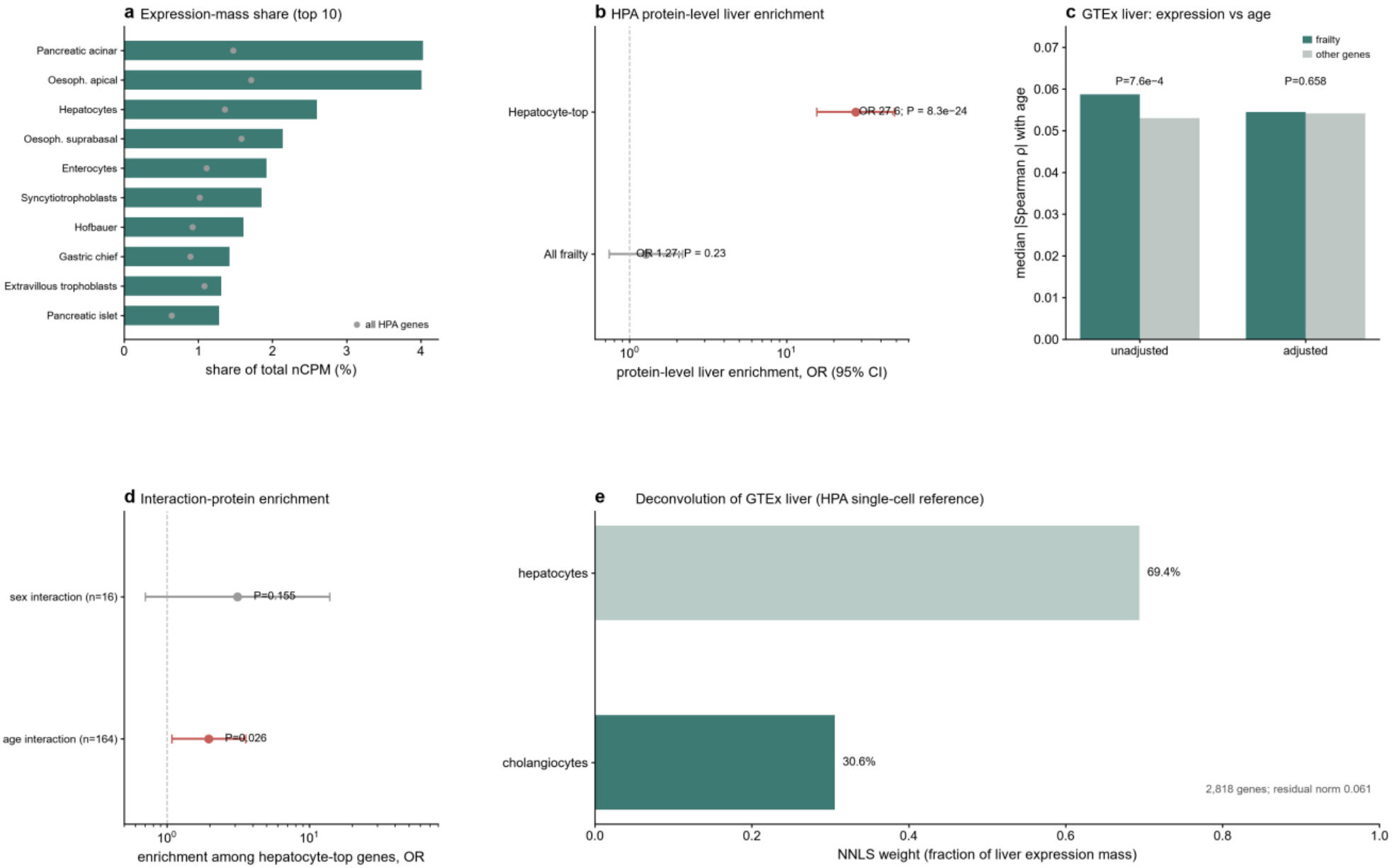
Quantitative attribution, protein-level concordance and liver age. (a) Share of total nCPM across the 1,324 mapped frailty genes for the ten cell types with the largest shares; dots show the share for all HPA genes. (b) Odds ratios (log scale, 95% CI) for HPA protein-level liver enrichment, all frailty genes and hepatocyte-top genes. (c) Median |Spearman ρ| between liver expression and age for frailty genes and other expressed genes, before and after adjustment for sex, SMRIN and SMTSISCH. (d) Odds ratios for enrichment of age- and sex-interaction proteins among hepatocyte-top genes. (e) Non-negative least-squares deconvolution of GTEx liver median TPM against the HPA single-cell reference (nine liver-relevant cell types; 2,818 shared genes).

### Results 7 — Quantitative attribution, protein-level concordance and liver age

We next asked whether the count-based map agrees with quantitative and protein-level evidence. Summing nCPM across the 1,324 matched genes and normalising by total expression mass, the largest shares were pancreatic acinar cells (4.03% vs 1.47% for all genes; mean-expression ratio 3.93), oesophageal apical cells (4.01% vs 1.71%; 3.36) and hepatocytes (2.60% vs 1.36%; 2.73), followed by oesophageal suprabasal cells (2.14%), enterocytes (1.92%) and syncytiotrophoblasts (1.85%). The HPA RNA single-cell-type specificity score did not differ between frailty genes and other genes (median 6.0 vs 6.0; P = 0.44). By expression mass, therefore, hepatocytes are not the single dominant cell type (Fig. 6a).

At the protein level, 54 of 2,911 proteins were HPA liver tissue-enriched, and frailty genes were not globally enriched among them (28; OR 1.27, P = 0.23). Among the 127 genes whose top cell type was a hepatocyte, however, 27 were HPA protein-level liver-enriched (OR 27.6, P = 8.3 × 10−24; Fig. 6b), consistent with the RNA-based cell-type assignment.

Finally, we tested whether the liver expression of frailty genes changes with age, using 158 GTEx v8 liver samples with age information (23,375 expressed genes; 1,198 frailty genes). Without covariate adjustment, frailty genes had slightly larger |Spearman ρ| with age (median 0.0587 vs 0.0530; P = 7.6 × 10−4); after adjustment for sex, RNA integrity number and ischaemic time, the difference disappeared (0.0545 vs 0.0541; P = 0.658). We found no evidence for an age-dependent liver expression of the frailty signature (Fig. 6c).

Finally, we deconvolved GTEx v8 liver median expression against the HPA single-cell reference (nine liver-relevant cell types; 2,818 shared genes; non-negative least squares). Hepatocytes accounted for 69.4% of the fitted expression mass and cholangiocytes for 30.6% (residual norm 0.061); the remaining seven cell types received zero weight (Fig. 6e). An independent deconvolution of liver bulk expression therefore assigns most of the expression mass to hepatocytes.

## Discussion

We asked where the 1,339 plasma proteins that define the frailty proteome come from. After expression-matched testing, the answer is a narrow set of secreted-protein sources: hepatocytes, gut enterocytes, Kupffer cells, Hofbauer cells, fibroblasts and other myeloid cells, with liver as the only organ system surviving correction. The hepatocyte signal repeated in an independent single-cell atlas and with an independent liver tissue-enriched list. The result reframes the frailty proteome as a cell-type-addressable signal rather than an unstructured list of circulating proteins. The count-based ranking and a quantitative expression-mass attribution do not fully agree: summing nCPM across the 1,324 genes put pancreatic acinar (4.03%) and oesophageal apical cells (4.01%) slightly above hepatocytes (2.60%), and the HPA cell-type specificity score did not differ between frailty genes and other genes (P = 0.44).HPA protein-level evidence supported hepatocyte-top genes — 27 of 127 were protein-level liver-enriched (OR 27.6) — but frailty genes as a whole were not globally enriched among protein-level liver-enriched proteins (OR 1.27, P = 0.23). We also found no evidence that liver expression of these genes changes with age after adjustment for sex, RNA integrity number and ischaemic time (P = 0.658).

The liver is the principal source of most plasma proteins [41,72], and organ-specific ageing clocks have repeatedly highlighted liver proteins [17–20]. Our analysis adds that the hepatocyte signal is not simply a consequence of expression level, and that it survives restriction to secreted proteins. The immune components (Kupffer cells, macrophages, monocytes, NK cells) and the fibroblast component align with pathways reported in the original frailty proteome paper — collagen-containing extracellular matrix and vesicle lumen [77] — and with the inflammageing literature [15]. Individual proteins in the signature also connect to prior mechanistic work cited by the parent study, including peptide YY [21–24], collagens and the extracellular matrix [25,26], and macrophage- and extracellular-vesicle-related biology [27,28]. Whether these signals reflect production or clearance remains open. Cell-type-resolved analyses of smaller ageing-protein sets are consistent with a liver contribution: among 71 proteins identified by Mendelian randomisation across five ageing phenotypes, 66 genes showed liver cell-type-specific enrichment (for example, APOE in macrophages and LEPR in hepatocytes), and organ- and cell-type-specific biological-age clocks have been built from plasma proteomics and wearables [78,79].

Strengths include the use of two independent single-cell atlases and two organ-level lists, expression-matched null distributions, and a secretion constraint. Limitations are several. First, top-cell-type assignment is a hard assignment; it is not deconvolution and does not account for cell composition. Second, expression is not secretion: RNA-level attribution cannot establish that a protein in plasma is produced by the assigned cell type. Third, the 1,339-protein signature is a cross-sectional PWAS result [77]; direction (β) is an association with the frailty index. Fourth, the originally reported 24.1% organ-specific fraction was not reproduced with the 21-system dictionary used here (19.4%); this reflects a different organ list and must be flagged when comparing. Fifth, our null matches on the maximum expression decile only and further technical covariates (gene length, detection rate) were not modelled.

In summary, the frailty plasma proteome is expression-consistent with several secreted-protein sources — most frequently hepatocytes, enterocytes, Kupffer cells, Hofbauer cells and fibroblasts by top-cell-type count, although not with a single dominant source by expression mass. These results provide a testable, cell-type-resolved map for mechanistic work on frailty and for organ-level models of ageing.

## Methods

### Frailty signature

The 1,339 proteins and their Model 2 effect sizes (β) were obtained from the supplementary source data of Jia et al. [77] (Data S1, sheet Fig. 2A; Model 2 PBonferroni < 0.05). Protein names were used as HGNC gene symbols (uppercase). Of the 1,339, 1,208 had β > 0 and 131 had β < 0. All 2,911 proteins in the same table were used as the background gene set where indicated.

### GTEx v8 and τ

GTEx v8 median TPM per tissue (54 tissues) was used. For a gene with expression x_i in tissue i, τ was defined as τ = Σ_i (1 − x_i / x_max) / (N_tissues − 1) [74]. The comparator was the remaining non-frailty proteins (1,522 for the GTEx τ; 18,827 for the HPA cell-type τ). τ distributions were compared with a two-sided Mann–Whitney test.

### Organ-system dictionary and enrichment

The GTEx 4×-fold-change organ-system gene dictionary (21 organ systems; 570 genes in union) was obtained from the organAging repository [20] (GTEx_4x_FC_genes.json). For each organ system, a one-sided Fisher exact test compared frailty genes with all 2,911 proteins; P values were BH-corrected across the 21 systems [76]. Expected counts were computed as K × 1,339 / 2,911. As an independent list, HPA “Tissue enriched” genes whose tissue-specific nTPM string contained “liver” were used (101 genes among 2,911); the same Fisher test and an expression-matched null (GTEx mean log2 TPM deciles, 10,000 draws) were applied.

### HPA single-cell-type enrichment and expression-matched null

The HPA single-cell-type table (155 cell types, nCPM; downloaded 2026-12-17) was used [72]. For each gene the top cell type was the argmax nCPM. Observed counts per cell type were compared with 10,000 random gene sets drawn to match the observed (frailty-gene) distribution of maximum nCPM across expression deciles. One-sided empirical P = (1 + number of null counts ≥ observed)/10,001; BH was applied across the 27 cell types with an observable count. Cell-type names were taken from the HPA table. 1,324 of 1,339 genes were matched.

### Secretome and secretion-restricted analysis

HPA “Secretome location” annotations (proteinatlas.tsv) were used [72]. “Secreted” was defined as any non-missing secretome annotation; “Secreted to blood” was analysed separately. Enrichment was tested by Fisher’s exact test. For the secretion-restricted analysis, both the frailty genes and the background were restricted to secreted proteins, and top-cell-type enrichment was recomputed for the leading cell types. For the expression-matched secretion-restricted null, 10,000 random sets of 620 secreted frailty genes were drawn from the 2,528 HPA single-cell genes with a secretome annotation, matched on the decile of maximum nCPM; empirical P was computed as above.

### Signature-definition robustness

The continuous Model 2 β of all 2,911 proteins was used. The ten-model LASSO coefficients of the proteomic frailty score (Jia et al. source data, sheet Fig. 3B) were averaged in absolute value and the selection frequency computed; the comparison was limited to genes with a coefficient entry. Age-interaction proteins were the 167 proteins with age × protein PBonferroni < 0.05 (Table S2). In the leave-top-out analysis, the ten hepatocyte-top genes with the highest maximum nCPM were removed and the expression-matched null was redrawn (10,000 draws). Two-sided Mann–Whitney tests were used.

### Quantitative attribution, protein-level concordance and liver age

For expression-share attribution, nCPM values of the 1,324 matched genes were summed within each HPA cell type and divided by the total over all cell types (all-gene share: the same calculation over all 20,151 HPA genes); mean-expression ratios are frailty-gene mean nCPM divided by all-gene mean nCPM per cell type. HPA RNA single-cell-type specificity scores were compared with a two-sided Mann–Whitney test. For protein-level concordance, liver protein-enriched genes were HPA “Protein tissue specificity” = “Tissue enriched” with a liver entry in “Protein tissue specific Intensity” (54 of 2,911); Fisher exact tests were used, with the hepatocyte-top group defined among the 2,911 proteins (127 genes). For the liver age analysis, GTEx v8 SubjectPhenotypes and SampleAttributes (downloaded 2026-12-17) provided age band (midpoint used), sex, SMRIN and SMTSISCH. After expression filtering (mean TPM > 0.1), 158 liver samples with age and TPM data and 23,375 genes were retained (1,198 frailty genes). Spearman correlations of expression with age were computed per gene and |ρ| compared between frailty and other genes (two-sided Mann–Whitney); partial correlations were computed after rank-residualising expression and age on sex, SMRIN and SMTSISCH.

### Deconvolution and interaction tests

For the deconvolution check, nine liver-relevant HPA single-cell-type profiles (hepatocytes, cholangiocytes, Kupffer cells, hepatic stellate cells, fibroblasts, vascular endothelial cells, lymphatic endothelial cells, macrophages and monocytes) were used as the reference matrix (nCPM; 2,818 genes shared with the GTEx v8 liver median TPM). Both matrix columns and the liver vector were scaled to sum to one; non-negative least squares (scipy.optimize.nnls) gave cell-type weights, normalised to sum to one. The residual norm is reported for the unit-sum liver vector.

Age- and sex-interaction proteins were taken from Table S2 of Jia et al. (PBonferroni < 0.05; 167 age-interaction and 16 sex-interaction proteins). Enrichment among hepatocyte-top genes was tested by one-sided Fisher exact tests within the 2,880 proteins with an HPA cell-type assignment (164 age-interaction and 16 sex-interaction proteins mapped).

### Tabula Sapiens replication

Tabula Sapiens v2.0 per-organ summaries (xEnrich reference data, Zenodo record 19106109; 28 organs, 43.3 million rows) were aggregated across organs within cell ontology classes to mean log-normalised expression (MeanLogNorm) for 60,606 genes and 182 cell types [71]. The top cell type per gene was determined by the maximum MeanLogNorm; enrichment was tested against 10,000 decile-matched random gene sets. Enterocyte, fibroblast, macrophage and monocyte labels were defined by substring match to the respective stem. Kupffer and Hofbauer cells are not present in the Tabula Sapiens cell-type vocabulary and were not tested.

### Relation to the source study

The parent study [77] used imputation [45], pathway over-representation [46,65], simplifyEnrichment [47], network analysis [48], predictive modelling [49–51], correlated C-index comparison [52], mixed models [53], Mendelian randomisation [44,54], colocalisation [55], and Olink/mass-spectrometry proteomics [57,58] in UK Biobank [42,56] and TwinGene [43]. We did not re-run these analyses; our work uses the published summary-level source data only.

### Software and reproducibility

Analyses were performed in Python 3.12 (numpy, pandas, scipy, statsmodels) and R 4.6.2 (data.table) on a local workstation CPU (no GPU). Figures were produced with matplotlib. All source data and scripts are listed at the project path; no participant-level data were accessed.

## Supporting information

Reproducibility package: code, derived tables and figures

## Data availability

Jia et al. supplementary tables (DOI 10.1016/j.cmet.2026.02.013); GTEx v8 (gtexportal.org), including SubjectPhenotypes and SampleAttributes; HPA (proteinatlas.org, v25 files); Tabula Sapiens xEnrich reference data (Zenodo 19106109); organAging organ dictionary (github.com/ludgergoeminne/organAging).

## Code availability

All analysis and figure scripts, derived tables and the reproducibility package (44 files, SHA-256 manifest) are provided as Supplementary Data with this preprint and are archived at Zenodo, doi:10.5281/zenodo.25364302.

## Declarations

## Author contributions

Yaoyao Dong: Conceptualization, Methodology, Software, Formal analysis, Visualization, Writing – original draft. Mingzheng Li: Software, Formal analysis. Qianyu Wang: Data curation, Validation. Mengyao Yin: Data curation, Validation. Congying Xie: Funding acquisition, Supervision. Linxi Li: Conceptualization, Methodology, Software, Formal analysis, Investigation, Supervision, Project administration, Funding acquisition, Writing – original draft, Writing – review & editing. All authors read and approved the final manuscript.

## Acknowledgements

We thank the GTEx Consortium, the Human Protein Atlas, the Tabula Sapiens Consortium and the organAging authors for making their data and resources openly available.

## Ethics statement

This study is a secondary analysis of publicly available, de-identified reference and summary-level data; no new ethical approval or informed consent was required.

## Use of generative artificial intelligence

DeepSeek Harness (DeepSeek; model ‘deepseek-flash’; accessed December 2026) was used to generate analysis and figure-rendering code, to assist in drafting and editing manuscript text, and to assist in writing data-management scripts. No generative tool was used to produce, alter or interpret the data; all numbers were computed by the deposited code from the deposited public data. All authors critically reviewed and, where necessary, revised the resulting content and take full responsibility for the final manuscript.

*(77 references, renumbered after removing 3 uncited entries.)*

