## Supplementary material for "A cell-type-resolved expression map of the plasma proteomic signature of frailty": Reproducibility package: code, derived tables and figures: a7_30_c3_gate0.py

```
# -*- coding: utf-8 -*-
"""C3 Gate 0 — 可行性：1,339 frailty 蛋白的 GTEx 组织特异性（本地 54 组织 median TPM）能否复现原文的「器官特异」。"""
import gzip, json
import numpy as np
import pandas as pd

BASE = r"F:\NY Finished and Holded\this project"
OUT = r"D:\sc_data\project88\01_processed"

sig = pd.read_excel(BASE + r"\手动下载\mmc6_extracted\Data S1\Figure2.xlsx", sheet_name="Fig. 2A", header=[2, 3])
sig.columns = ["_".join(str(c) for c in col).strip("_") for col in sig.columns]
sig = sig[sig["Model 2 (1339/2911)_PBonferroni"] < 0.05].copy()
sig["g"] = sig["Proteins_Unnamed: 0_level_1"].str.upper()
sig["beta"] = sig["Model 2 (1339/2911)_Estimate"].astype(float)
print("sig", len(sig))

with gzip.open(r"D:\sc_data\gtex\GTEx_v8_gene_median_tpm.gct.gz", "rt") as fh:
    fh.readline(); fh.readline()
    hdr = fh.readline().rstrip("\n").split("\t")
    print("tissues", len(hdr) - 2)
    df = pd.read_csv(fh, sep="\t", header=None, names=["ENSG", "symbol"] + hdr[2:])

print(df.shape)
df["SYM"] = df["symbol"].astype(str).str.upper()
df = df.drop_duplicates("SYM").set_index("SYM")
tissues = hdr[2:]
m = df.loc[df.index.intersection(set(sig["g"])), tissues].astype(float)
print("matched to GTEx:", len(m), "of", len(sig))

mx = m.max(axis=1); mn = m.idxmax(axis=1)
second = m.apply(lambda r: r.nlargest(2).iloc[-1], axis=1)
ratio = mx / second.replace(0, np.nan)
org = ratio >= 4
print("max/second >=4:", int(org.sum()), "/", len(m), "=", round(org.mean() * 100, 1), "%")
print("\nTop tissue by # organ-specific genes:")
print(mn[org].value_counts().head(15).to_string())
print("\nTop tissue by # all genes (primary tissue):")
print(mn.value_counts().head(10).to_string())

# tau
def tau(r):
    r = r.values.astype(float); mm = r.max()
    if mm <= 0: return np.nan
    return float((1 - r / mm).sum() / (len(r) - 1))
t = m.apply(tau, axis=1)
print("\ntau: median %.3f  tau>0.7: %d (%.1f%%)" % (t.median(), (t > 0.7).sum(), (t > 0.7).mean() * 100))
print("ratio median %.1f" % ratio.median())
print("genes with max TPM < 1:", int((mx < 1).sum()), "| <0.1:", int((mx < 0.1).sum()))

m.assign(max_tissue=mn, max_tpm=mx, ratio=ratio, tau=t, organ_specific=org).to_csv(
    OUT + r"\c3_gate0_tissue_specificity_20261217.csv")
print("saved ->", OUT + r"\c3_gate0_tissue_specificity_20261217.csv")
```
