## Supplementary material for "A cell-type-resolved expression map of the plasma proteomic signature of frailty": Reproducibility package: code, derived tables and figures: a7_31_c3_gate0b_oh_hpa.py

```
# -*- coding: utf-8 -*-
"""C3 Gate 0b — 用 organAging (Oh/Goeminne) 的 GTEx 4x-FC 字典 + HPA single-cell 表。"""
import json
import numpy as np
import pandas as pd
from scipy.stats import fisher_exact
from statsmodels.stats.multitest import multipletests

SIG = r"F:\NY Finished and Holded\this project\手动下载\mmc6_extracted\Data S1\Figure2.xlsx"
ORG = r"D:\sc_data\project88\03_ref\organAging_GTEx_4x_FC_genes.json"
HPA = r"D:\sc_data\project88\02_public\HPA_20261217\rna_single_cell_type.tsv"

s = pd.read_excel(SIG, sheet_name="Fig. 2A", header=[2, 3])
s.columns = ["_".join(str(c) for c in col).strip("_") for col in s.columns]
fr = set(s.loc[s["Model 2 (1339/2911)_PBonferroni"] < 0.05, "Proteins_Unnamed: 0_level_1"].str.upper())
allp = set(s["Proteins_Unnamed: 0_level_1"].str.upper())

d = json.load(open(ORG))
organs = [k for k in d if k not in ("Organismal", "Multi-organ", "Conventional")]
union = set().union(*[set(d[k]) for k in organs])
print("organ systems", len(organs), "union", len(union), "frail∩union", len(fr & union), round(len(fr & union) / len(fr) * 100, 1), "%")
print("all∩union", len(allp & union), round(len(allp & union) / len(allp) * 100, 1), "%")

ps = []
for k in organs:
    ss = set(d[k]) & allp; kk = len(ss & fr); K = len(ss); n = len(fr); N = len(allp)
    orr, pv = fisher_exact([[kk, n - kk], [K - kk, N - K - n + kk]], alternative="greater")
    ps.append((k, kk, K, round(orr, 2), pv))
q = multipletests([x[4] for x in ps], method="fdr_bh")[1]
for x, qq in zip(ps, q):
    if qq < 0.1: print("organ", x[0], x[1], "/", x[2], "OR", x[3], "q=%.4f" % qq)

h = pd.read_csv(HPA, sep="\t")
h["sym"] = h["Gene name"].str.upper()
piv = h.pivot_table(index="sym", columns="Cell type", values="nCPM", aggfunc="max")
print("HPA", piv.shape, "frail in HPA", len(fr & set(piv.index)))
top = piv.idxmax(axis=1)
fr2 = fr & set(piv.index)
tf = top.loc[list(fr2)].value_counts(); tb = top.value_counts()
rows = []
for ct in tb.index:
    a = int(tf.get(ct, 0)); b = len(fr2) - a; c = int(tb[ct]) - a; dd = len(piv) - len(fr2) - c
    orr, pv = fisher_exact([[a, b], [c, dd]], alternative="greater")
    rows.append((ct, a, round(a / len(fr2) * 100, 1), round(tb[ct] / len(piv) * 100, 1), round(orr, 2), pv))
res = pd.DataFrame(rows, columns=["celltype", "n_frail", "pct_frail", "pct_bg", "OR", "P"]).sort_values("P")
print(res.head(20).to_string(index=False))
res.to_csv(r"D:\sc_data\project88\01_processed\c3_gate0b_hpa_celltype_20261217.csv", index=False)
```
