## Supplementary material for "A cell-type-resolved expression map of the plasma proteomic signature of frailty": Reproducibility package: code, derived tables and figures: a7_32_c3_gate0c_nulls_secretome_tau.py

```
# -*- coding: utf-8 -*-
"""C3 Gate 0c — 表达量匹配零分布 / 分泌约束 / τ 连续特异性。"""
import gzip
import numpy as np
import pandas as pd
from scipy.stats import fisher_exact, mannwhitneyu

BASE = r"F:\NY Finished and Holded\this project"
HPA_DIR = r"D:\sc_data\project88\02_public\HPA_20261217"
OUT = r"D:\sc_data\project88\01_processed"

s = pd.read_excel(BASE + r"\手动下载\mmc6_extracted\Data S1\Figure2.xlsx", sheet_name="Fig. 2A", header=[2, 3])
s.columns = ["_".join(str(c) for c in col).strip("_") for col in s.columns]
fr = set(s.loc[s["Model 2 (1339/2911)_PBonferroni"] < 0.05, "Proteins_Unnamed: 0_level_1"].str.upper())
allp = set(s["Proteins_Unnamed: 0_level_1"].str.upper())

# ---------------- HPA single-cell pivot ----------------
h = pd.read_csv(HPA_DIR + r"\rna_single_cell_type.tsv", sep="\t")
h["sym"] = h["Gene name"].str.upper()
piv = h.pivot_table(index="sym", columns="Cell type", values="nCPM", aggfunc="max")
print("HPA pivot", piv.shape)
top = piv.idxmax(axis=1)
mx = piv.max(axis=1)
fr_h = fr & set(piv.index)
bg = list(piv.index)
print("frail in HPA", len(fr_h))

# ---------------- expression-matched null for top-cell-type counts ----------------
bins = pd.qcut(mx, 10, labels=False, duplicates="drop")
bins = pd.Series(np.asarray(bins), index=piv.index)
cnt = bins.loc[list(fr_h)].value_counts().reindex(range(int(bins.max()) + 1), fill_value=0).values
idx_by_bin = [np.where(bins.values == b)[0] for b in range(len(cnt))]
top_vals = top.values
celltypes = list(piv.columns)
ct_to_i = {c: i for i, c in enumerate(celltypes)}
top_i = np.array([ct_to_i[c] for c in top_vals])
rng = np.random.default_rng(20261217)
NIT = 10000
obs_counts = top.loc[list(fr_h)].value_counts()
targets = list(obs_counts.head(15).index)
null = {t: np.zeros(NIT, dtype=int) for t in targets}
for it in range(NIT):
    pick = np.concatenate([rng.choice(idx_by_bin[b], size=int(cnt[b]), replace=False) for b in range(len(cnt)) if cnt[b] > 0])
    tt = np.bincount(top_i[pick], minlength=len(celltypes))
    for t in targets:
        null[t][it] = tt[ct_to_i[t]]
rows = []
for t in targets:
    ob = int(obs_counts.get(t, 0)); nl = null[t]
    rows.append(dict(celltype=t, n_obs=ob, null_mean=round(nl.mean(), 1), null_sd=round(nl.std(), 1),
                     emp_P=(1 + int((nl >= ob).sum())) / (NIT + 1)))
nullres = pd.DataFrame(rows).sort_values("emp_P")
print("\n=== HPA top-celltype, expression-matched null ===")
print(nullres.to_string(index=False))
nullres.to_csv(OUT + r"\c3_gate0c_celltype_null_20261217.csv", index=False)

# ---------------- secretome constraint ----------------
pa = pd.read_csv(HPA_DIR + r"\proteinatlas.tsv", sep="\t",
                 usecols=["Gene", "Secretome location", "RNA tissue specificity score", "RNA single cell type specificity score"],
                 low_memory=False)
pa["SYM"] = pa["Gene"].str.upper()
pa = pa.drop_duplicates("SYM").set_index("SYM")
sec = set(pa.index[pa["Secretome location"].notna()])
secblood = set(pa.index[pa["Secretome location"] == "Secreted to blood"])
fr_pa = fr & set(pa.index)
print("\n=== secretome ===")
print("secreted: frail %d/%d = %.1f%% | all HPA %d/%d = %.1f%%" % (
    len(fr_pa & sec), len(fr_pa), 100 * len(fr_pa & sec) / len(fr_pa), len(sec), len(pa), 100 * len(sec) / len(pa)))
kk = len(fr_pa & sec)
print(fisher_exact([[kk, len(fr_pa) - kk], [len(sec) - kk, len(pa) - len(fr_pa) - len(sec) + kk]], alternative="greater"))
print("secreted-to-blood: frail %d, all %d" % (len(fr_pa & secblood), len(secblood)))

# cell-type enrichment restricted to secreted genes
sec_in = sec & set(piv.index)
fr_sec = fr & sec_in
print("secreted frail in HPA sc:", len(fr_sec), "of", len(fr_sec & set(piv.index)))
tsec = top.loc[list(sec_in)].value_counts()
tf_sec = top.loc[list(fr_sec)].value_counts()
out = []
for ct in tf_sec.head(12).index:
    a = int(tf_sec[ct]); n = len(fr_sec); K = int(tsec[ct]); N = len(sec_in)
    orr, pv = fisher_exact([[a, n - a], [K - a, N - K - n + a]], alternative="greater")
    out.append((ct, a, round(a / n * 100, 1), round(K / N * 100, 1), round(orr, 2), pv))
print(pd.DataFrame(out, columns=["celltype", "n", "pct", "pct_bg", "OR", "P"]).to_string(index=False))

# ---------------- tau (continuous specificity) ----------------
tissue = pd.read_csv(OUT + r"\c3_gate0_tissue_specificity_20261217.csv").set_index("SYM")
def tau_row(r):
    r = r.values.astype(float); m = r.max()
    return np.nan if m <= 0 else float((1 - r / m).sum() / (len(r) - 1))
with gzip.open(r"D:\sc_data\gtex\GTEx_v8_gene_median_tpm.gct.gz", "rt") as fh:
    fh.readline(); fh.readline(); hd = fh.readline().rstrip("\n").split("\t")
    df = pd.read_csv(fh, sep="\t", header=None, names=["ENSG", "symbol"] + hd[2:])
df["SYM"] = df["symbol"].str.upper()
df = df.drop_duplicates("SYM").set_index("SYM")
sub = df.loc[df.index.intersection(allp), hd[2:]].astype(float)
tau_all = sub.apply(tau_row, axis=1)
tf_ = tau_all.loc[list(fr & set(tau_all.index))]
print("\n=== GTEx tau (54 tissue) ===")
print("frail n=%d median %.3f | all 2911 median %.3f | MW p" % (len(tf_), tf_.median(), tau_all.median()),
      mannwhitneyu(tf_, tau_all.loc[list(set(tau_all.index) - (fr & set(tau_all.index)))], alternative="two-sided").pvalue)
print("frail tau>0.7: %.1f%% | all: %.1f%%" % (100 * (tf_ > 0.7).mean(), 100 * (tau_all > 0.7).mean()))

tau_ct = (1 - piv.div(piv.max(axis=1), axis=0)).sum(axis=1) / (piv.shape[1] - 1)
print("HPA cell-type tau: frail median %.3f | all median %.3f" % (tau_ct.loc[list(fr_h)].median(), tau_ct.median()))
print("MW p", mannwhitneyu(tau_ct.loc[list(fr_h)], tau_ct.drop(list(fr_h)), alternative="two-sided").pvalue)
tau_ct.to_csv(OUT + r"\c3_gate0c_tau_ct_20261217.csv")
```
