## Supplementary material for "A cell-type-resolved expression map of the plasma proteomic signature of frailty": Reproducibility package: code, derived tables and figures: a7_33_c3_r1_tabula.py

```
# -*- coding: utf-8 -*-
"""C3 R1 — Tabula Sapiens 独立图谱复现（预注册 v2 主确认）。

输入：D:\sc_data\project88\02_public\TabulaSapiens_xEnrich_20261217\tabula_top_celltype_by_gene_20261217.csv
      （由 _tabula_aggregate.R 生成：60,606 基因 × 182 细胞类型 top cell type）
"""
import numpy as np
import pandas as pd

TOP = r"D:\sc_data\project88\02_public\TabulaSapiens_xEnrich_20261217\tabula_top_celltype_by_gene_20261217.csv"
SIG = r"F:\NY Finished and Holded\this project\手动下载\mmc6_extracted\Data S1\Figure2.xlsx"
OUT = r"D:\sc_data\project88\01_processed\c3_r1_tabula_null_20261217.csv"

top = pd.read_csv(TOP)
top["SYM"] = top["GeneSymbol"].astype(str).str.upper()
s = pd.read_excel(SIG, sheet_name="Fig. 2A", header=[2, 3])
s.columns = ["_".join(map(str, c)) for c in s.columns]
fr = set(s.loc[s["Model 2 (1339/2911)_PBonferroni"] < 0.05, "Proteins_Unnamed: 0_level_1"].str.upper()) & set(top["SYM"])
ct = top["CellType"]
groups = {"hepatocyte": ct == "hepatocyte", "enterocyte(all)": ct.str.contains("enterocyte"),
          "fibroblast(all)": ct.str.contains("fibroblast"), "macrophage(all)": ct.str.contains("macrophage"),
          "monocyte(all)": ct.str.contains("monocyte")}
obs = {g: int(m[top["SYM"].isin(fr)].sum()) for g, m in groups.items()}
b = pd.qcut(top["MeanLogNorm"].values, 10, labels=False, duplicates="drop")
ib = [np.where(b == k)[0] for k in range(b.max() + 1)]
cnt = pd.Series(b[top["SYM"].isin(fr).values]).value_counts().reindex(range(b.max() + 1), fill_value=0).values
rng = np.random.default_rng(20261217); NIT = 10000
null = {g: np.zeros(NIT, dtype=int) for g in groups}
for i in range(NIT):
    pick = np.concatenate([rng.choice(ib[k], size=int(cnt[k]), replace=False) for k in range(len(cnt)) if cnt[k] > 0])
    for g, m in groups.items():
        null[g][i] = m.values[pick].sum()
res = pd.DataFrame([dict(celltype=g, obs=obs[g], null_mean=null[g].mean(), null_sd=null[g].std(),
                         emp_p=(1 + (null[g] >= obs[g]).sum()) / (NIT + 1)) for g in groups])
print(res.round(4).to_string(index=False))
res.to_csv(OUT, index=False)
print("saved", OUT)
```
