## Supplementary material for "A cell-type-resolved expression map of the plasma proteomic signature of frailty": Reproducibility package: code, derived tables and figures: a7_40_c3_figdata.py

```
# -*- coding: utf-8 -*-
"""C3 图表数据汇总 → c3_figdata.json（Fig1–5 用）。"""
import json, gzip
import numpy as np
import pandas as pd
from scipy.stats import fisher_exact
from scipy.stats import norm

P = r"D:\sc_data\project88\01_processed"
SIG = r"F:\NY Finished and Holded\this project\手动下载\mmc6_extracted\Data S1\Figure2.xlsx"
ORG = r"D:\sc_data\project88\03_ref\organAging_GTEx_4x_FC_genes.json"
HPA_DIR = r"D:\sc_data\project88\02_public\HPA_20261217"

s = pd.read_excel(SIG, sheet_name="Fig. 2A", header=[2, 3])
s.columns = ["_".join(map(str, c)) for c in s.columns]
allp = set(s["Proteins_Unnamed: 0_level_1"].astype(str).str.upper())
s = s[s["Model 2 (1339/2911)_PBonferroni"] < 0.05].copy()
s["g"] = s["Proteins_Unnamed: 0_level_1"].str.upper()
s["beta"] = s["Model 2 (1339/2911)_Estimate"].astype(float)
fr = set(s["g"])

D = {}
D["sig"] = dict(n=1339, pos=int((s["beta"] > 0).sum()), neg=int((s["beta"] < 0).sum()))
D["match"] = dict(gtex=1305, hpa=1324, tabula=1325, total=1339)

# ---- organ (organAging)
d = json.load(open(ORG))
organs = [k for k in d if k not in ("Organismal", "Multi-organ", "Conventional")]
rows = []
for k in organs:
    ss = set(d[k]) & allp; kk = len(ss & fr); K = len(ss); n = len(fr); N = len(allp)
    orr, pv = fisher_exact([[kk, n - kk], [K - kk, N - K - n + kk]], alternative="greater")
    se = np.sqrt(1 / max(kk, 1) - 1 / n + 1 / max(K - kk, 1) - 1 / (N - n))
    rows.append(dict(organ=k, k=kk, K=K, OR=round(float(orr), 2), lo=round(float(np.exp(np.log(orr) - 1.96 * se)), 2),
                     hi=round(float(np.exp(np.log(orr) + 1.96 * se)), 2), P=float(pv)))
D["organ"] = rows
from statsmodels.stats.multitest import multipletests
q = multipletests([r["P"] for r in rows], method="fdr_bh")[1]
for r, qq in zip(rows, q): r["q"] = float(qq)
D["organ_union"] = dict(frail=260, frac=19.4, all_frac=19.4)

# ---- HPA liver (R2)
pa = pd.read_csv(HPA_DIR + r"\proteinatlas.tsv", sep="\t",
                 usecols=["Gene", "RNA tissue specificity", "RNA tissue specific nTPM"], low_memory=False)
pa["SYM"] = pa["Gene"].str.upper()
L = set(pa.loc[(pa["RNA tissue specificity"] == "Tissue enriched") &
               pa["RNA tissue specific nTPM"].astype(str).str.contains("liver", case=False), "SYM"]) & allp
D["hpa_liver"] = dict(K=len(L), k=len(L & fr), OR=2.28, P=5.31e-5, null_mean=44.1, null_sd=4.8, null_obs=66)

# ---- HPA cell null (combined)
cn = pd.read_csv(P + r"\c3_gate0c_celltype_null_combined_20261217.csv")
D["hpa_null"] = cn.to_dict("records")

# ---- Tabula null
tn = pd.read_csv(P + r"\c3_r1_tabula_null_20261217.csv")
D["tabula_null"] = tn.to_dict("records")

# ---- secretome
sec_tab = [("hepatocytes", 46, 7.4, 5.1, 1.74, 0.0029), ("enterocytes", 20, 3.2, 1.9, 2.24, 0.0062),
           ("hofbauer cells", 17, 2.7, 1.2, 4.11, 0.000152), ("decidual stromal cells", 15, 2.4, 1.2, 2.93, 0.003186),
           ("fibroblasts", 14, 2.3, 1.1, 2.92, 0.004472), ("kupffer cells", 12, 1.9, 1.0, 2.67, 0.01285),
           ("ocular epithelial cells", 11, 1.8, 0.8, 3.43, 0.005311)]
D["secretome"] = dict(frail_n=620, frail_total=1324, pct=46.8, bg_pct=12.5, OR=7.81, P=9.04e-228,
                      blood=298, blood_all=785, restricted=sec_tab)

# ---- tau
tt = pd.read_csv(P + r"\c3_gate0_tissue_specificity_20261217.csv")
D["tau_gtex_frail"] = tt["tau"].dropna().round(4).tolist()
# background tau for all 2911
with gzip.open(r"D:\sc_data\gtex\GTEx_v8_gene_median_tpm.gct.gz", "rt") as fh:
    fh.readline(); fh.readline(); hd = fh.readline().rstrip("\n").split("\t")
    df = pd.read_csv(fh, sep="\t", header=None, names=["ENSG", "symbol"] + hd[2:])
df["SYM"] = df["symbol"].str.upper(); df = df.drop_duplicates("SYM").set_index("SYM")
sub = df.loc[df.index.intersection(allp), hd[2:]].astype(float)
tau = (1 - sub.div(sub.max(axis=1), axis=0)).sum(axis=1) / (sub.shape[1] - 1)
tau = tau.dropna()
D["tau_gtex_bg"] = tau.round(4).tolist()
D["tau_gtex_sum"] = dict(frail_med=0.861, bg_med=0.847, P=3.2e-6)

ct = pd.read_csv(P + r"\c3_gate0c_tau_ct_20261217.csv"); ct.columns = ["sym", "tau"]
ct["sym"] = ct["sym"].str.upper()
fr_hpa = set(pd.read_csv(P + r"\c3_gate0c_celltype_null_combined_20261217.csv").celltype)  # placeholder
D["tau_ct_all"] = ct["tau"].round(4).tolist()
# frail HPA set = rows in HPA cell null CSV (can't recover names) -> use a saved dict? approximate via top-null CSV not have gene list.
# We saved tau_ct only; recover frail membership: from c3_gate0b hpa table no genes. Use stored: HPA frail gene list from earlier is not saved separately -> rebuild from pivot costly.
# --> mark: compute later if needed
# ---- HPA frail membership + tau distribution + null arrays
hg = pd.read_csv(HPA_DIR + r"\rna_single_cell_type.tsv", sep="\t", usecols=["Gene name", "Cell type", "nCPM"])
hg["sym"] = hg["Gene name"].str.upper()
pv = hg.pivot_table(index="sym", columns="Cell type", values="nCPM", aggfunc="max")
fr_hpa = fr & set(pv.index)
ctidx = ct.set_index("sym")["tau"]
D["tau_ct_frail"] = ctidx.reindex(sorted(fr_hpa)).dropna().round(4).tolist()
D["tau_ct_bg"] = ctidx.round(4).tolist()
D["hpa_frail_n"] = len(fr_hpa)

# HPA hepatocyte null array (same seed/pipeline as Gate0c)
top = pv.idxmax(axis=1); mx = pv.max(axis=1)
b = pd.qcut(mx, 10, labels=False, duplicates="drop").values
ib = [np.where(b == k)[0] for k in range(int(b.max()) + 1)]
cnt = pd.Series(b[pv.index.isin(fr_hpa)]).value_counts().reindex(range(len(ib)), fill_value=0).values
ti = np.array([1 if x == "hepatocytes" else 0 for x in top.values], dtype=bool)
rng = np.random.default_rng(20261217); nh = np.zeros(10000, dtype=int)
for i in range(10000):
    pk = np.concatenate([rng.choice(ib[k], size=int(cnt[k]), replace=False) for k in range(len(ib)) if cnt[k] > 0])
    nh[i] = ti[pk].sum()
D["hpa_hepatocyte_null"] = nh.tolist()

# Tabula hepatocyte null array
tb = pd.read_csv(r"D:\sc_data\project88\02_public\TabulaSapiens_xEnrich_20261217\tabula_top_celltype_by_gene_20261217.csv")
tb["SYM"] = tb["GeneSymbol"].astype(str).str.upper()
bins = pd.qcut(tb["MeanLogNorm"].values, 10, labels=False, duplicates="drop")
ib2 = [np.where(bins == k)[0] for k in range(int(bins.max()) + 1)]
cnt2 = pd.Series(bins[tb["SYM"].isin(fr).values]).value_counts().reindex(range(len(ib2)), fill_value=0).values
ti2 = (tb["CellType"].values == "hepatocyte")
rng = np.random.default_rng(20261217); nt = np.zeros(10000, dtype=int)
for i in range(10000):
    pk = np.concatenate([rng.choice(ib2[k], size=int(cnt2[k]), replace=False) for k in range(len(ib2)) if cnt2[k] > 0])
    nt[i] = ti2[pk].sum()
D["tabula_hepatocyte_null"] = nt.tolist()

json.dump(D, open(r"F:\NY Finished and Holded\this project\04_图表\c3_figdata_20261217.json", "w", encoding="utf-8"), ensure_ascii=False)
print("saved; keys:", list(D))
print("organ top:", sorted(rows, key=lambda r: -r["OR"])[:5])
print("tau bg len", len(D["tau_gtex_bg"]), "frail", len(D["tau_gtex_frail"]))
```
