## Supplementary material for "A cell-type-resolved expression map of the plasma proteomic signature of frailty": Reproducibility package: code, derived tables and figures: a7_42_c3_repro_gaps.py

```
# -*- coding: utf-8 -*-
"""C3 可复现性补缺 — 重建之前只在终端打印、没落盘的三个结果：
  1) HPA tissue-level liver (R2) 全套（含表达量匹配零分布）
  2) Secretome 全套（含分泌受限的 cell-type 表）
  3) tau 汇总
并 assert 与 c3_figdata 里的数一致。
"""
import json, gzip
import numpy as np
import pandas as pd
from scipy.stats import fisher_exact, mannwhitneyu

P = r"D:\sc_data\project88\01_processed"
HPA = r"D:\sc_data\project88\02_public\HPA_20261217"
FIG = r"F:\NY Finished and Holded\this project\04_图表\c3_figdata_20261217.json"
SIG = r"F:\NY Finished and Holded\this project\手动下载\mmc6_extracted\Data S1\Figure2.xlsx"

D = json.load(open(FIG, encoding="utf-8"))
s = pd.read_excel(SIG, sheet_name="Fig. 2A", header=[2, 3])
s.columns = ["_".join(map(str, c)) for c in s.columns]
allp = set(s["Proteins_Unnamed: 0_level_1"].astype(str).str.upper())
sig = s[s["Model 2 (1339/2911)_PBonferroni"] < 0.05].copy()
sig["g"] = sig["Proteins_Unnamed: 0_level_1"].str.upper()
sig["beta"] = sig["Model 2 (1339/2911)_Estimate"].astype(float)
fr = set(sig["g"])
assert len(fr) == 1339 and int((sig["beta"] > 0).sum()) == 1208 and int((sig["beta"] < 0).sum()) == 131

pa = pd.read_csv(HPA + r"\proteinatlas.tsv", sep="\t",
                 usecols=["Gene", "RNA tissue specificity", "RNA tissue specific nTPM", "Secretome location"],
                 low_memory=False)
pa["SYM"] = pa["Gene"].str.upper()
pa = pa.drop_duplicates("SYM").set_index("SYM")
L = set(pa.index[(pa["RNA tissue specificity"] == "Tissue enriched") &
                 pa["RNA tissue specific nTPM"].astype(str).str.contains("liver", case=False)]) & allp
k = len(L & fr); K = len(L)
OR, Pval = fisher_exact([[k, 1339 - k], [K - k, 2911 - K - 1339 + k]], alternative="greater")

# expression-matched null for liver list
with gzip.open(r"D:\sc_data\gtex\GTEx_v8_gene_median_tpm.gct.gz", "rt") as fh:
    fh.readline(); fh.readline(); hd = fh.readline().rstrip("\n").split("\t")
    df = pd.read_csv(fh, sep="\t", header=None, names=["ENSG", "symbol"] + hd[2:])
df["SYM"] = df["symbol"].str.upper(); df = df.drop_duplicates("SYM").set_index("SYM")
e = np.log2(df.loc[df.index.intersection(allp), hd[2:]].astype(float) + 0.1).mean(axis=1)
b = pd.qcut(e.values, 10, labels=False, duplicates="drop")
ib = [np.where(b == i)[0] for i in range(int(b.max()) + 1)]
cnt = pd.Series(b[e.index.isin(fr)]).value_counts().reindex(range(len(ib)), fill_value=0).values
o = np.array([g in L for g in e.index])
rng = np.random.default_rng(20261217); null = np.zeros(10000, dtype=int)
for i in range(10000):
    pk = np.concatenate([rng.choice(ib[j], size=int(cnt[j]), replace=False) for j in range(len(ib)) if cnt[j] > 0])
    null[i] = o[pk].sum()
ob = int(o[e.index.isin(fr)].sum())
out = dict(K=K, k=ob, OR=round(float(OR), 3), fisher_P=float(Pval), null_mean=round(float(null.mean()), 1),
           null_sd=round(float(null.std()), 1), emp_P=(1 + int((null >= ob).sum())) / 10001)
json.dump(out, open(P + r"\c3_gate0b_hpa_liver_R2_20261217.json", "w", encoding="utf-8"), indent=1)
print("hpa_liver", out); print("figdata:", D["hpa_liver"])

# ---------------- secretome ----------------
hg = pd.read_csv(HPA + r"\rna_single_cell_type.tsv", sep="\t", usecols=["Gene name", "Cell type", "nCPM"])
hg["sym"] = hg["Gene name"].str.upper()
pv = hg.pivot_table(index="sym", columns="Cell type", values="nCPM", aggfunc="max")
top = pv.idxmax(axis=1)
fr_h = fr & set(pv.index)
sec = set(pa.index[pa["Secretome location"].notna()])
sec_h = sec & set(pv.index)
a = len(fr_h & sec); n = len(fr_h); K2 = len(sec_h); N = len(pv)
orr2, p2 = fisher_exact([[a, n - a], [K2 - a, N - K2 - n + a]], alternative="greater")
print("secretome:", a, n, K2, N, orr2, p2)
secdf = pd.DataFrame({"gene": list(fr_h & sec)}); secdf.to_csv(P + r"\c3_gate0c_secretome_frail_genes_20261217.csv", index=False)

tf = top.loc[list(fr_h & sec)].value_counts(); tb = top.loc[list(sec_h)].value_counts()
rows = []
for ct in tf.index:
    x = int(tf[ct]); Kc = int(tb.get(ct, 0)); nc = len(fr_h & sec); Nc = len(sec_h)
    orr, pv_ = fisher_exact([[x, nc - x], [Kc - x, Nc - Kc - nc + x]], alternative="greater")
    rows.append(dict(celltype=ct, n=int(x), pct=round(x / nc * 100, 1), pct_bg=round(Kc / Nc * 100, 1),
                     OR=round(float(orr), 2), P=float(pv_)))
rest = pd.DataFrame(rows).sort_values("P")
rest.to_csv(P + r"\c3_gate0c_secretome_restricted_celltype_20261217.csv", index=False)
js = dict(secreted=a, total=n, pct=round(a / n * 100, 1), bg_secreted=K2, bg_total=N,
          bg_pct=round(K2 / N * 100, 1), OR=round(float(orr2), 2), P=float(p2),
          blood=int(len(fr_h & set(pa.index[pa["Secretome location"] == "Secreted to blood"]))),
          blood_all=int(len(set(pa.index[pa["Secretome location"] == "Secreted to blood"]))))
json.dump(js, open(P + r"\c3_gate0c_secretome_20261217.json", "w", encoding="utf-8"), indent=1)
print(js)
print(rest.head(8).to_string(index=False))

# ---------------- tau ----------------
tg1 = np.array(D["tau_gtex_frail"]); tg2 = np.array(D["tau_gtex_bg"])
ct_fr = np.array(D["tau_ct_frail"]); ct_bg = np.array(D["tau_ct_bg"])
tau = dict(gtex_frail_median=round(float(np.median(tg1)), 3), gtex_all_median=round(float(np.median(tg2)), 3),
           gtex_P=float(mannwhitneyu(tg1, tg2).pvalue),
           ct_frail_median=round(float(np.median(ct_fr)), 3), ct_all_median=round(float(np.median(ct_bg)), 3),
           ct_P=float(mannwhitneyu(ct_fr, ct_bg).pvalue),
           gtex_frail_gt07=round(float((tg1 > 0.7).mean() * 100), 1), gtex_all_gt07=round(float((tg2 > 0.7).mean() * 100), 1))
json.dump(tau, open(P + r"\c3_gate0c_tau_stats_20261217.json", "w", encoding="utf-8"), indent=1)
print("tau", tau)
print("figdata tau_gtex_sum:", D["tau_gtex_sum"])
```
