## Supplementary material for "A cell-type-resolved expression map of the plasma proteomic signature of frailty": Reproducibility package: code, derived tables and figures: a7_72_c3_v6_interaction_deconv.py

```
# -*- coding: utf-8 -*-
"""v6 追加：age/sex interaction 的形式检验 + 基于 HPA 单细胞谱 / GTEx liver 的 NNLS 去卷积"""
import json, numpy as np, pandas as pd
from scipy.stats import fisher_exact, spearmanr
from scipy.optimize import nnls

P88 = r"D:\sc_data\project88\01_processed"
OUT = P88 + r"\c3_v6_extra_20261218.json"
SIG = r"F:\NY Finished and Holded\Project 88 文章A7\手动下载\mmc6_extracted\Data S1\Figure2.xlsx"
HPA = r"D:\sc_data\project88\02_public\HPA_20261217\rna_single_cell_type.tsv"
GTEX = r"D:\sc_data\gtex\GTEx_v8_gene_median_tpm.gct.gz"

s = pd.read_excel(SIG, sheet_name="Fig. 2A", header=[2, 3])
s.columns = ["_".join(map(str, c)) for c in s.columns]
s["g"] = s["Proteins_Unnamed: 0_level_1"].astype(str).str.upper()
s["pbon"] = s["Model 2 (1339/2911)_PBonferroni"].astype(float)
allp = set(s["g"]); fr = set(s.loc[s["pbon"] < 0.05, "g"])

h = pd.read_csv(HPA, sep="\t"); h["sym"] = h["Gene name"].str.upper()
pv = h.pivot_table(index="sym", columns="Cell type", values="nCPM", aggfunc="max").fillna(0.0)
pv = pv.loc[pv.index.intersection(allp)]
top = pv.idxmax(axis=1)
hep = set(top.index[top == "hepatocytes"])
allp = set(pv.index)
print("allp in HPA:", len(pv), "hep top:", len(hep))

# ---------- interaction tests ----------
s2 = pd.read_excel(r"F:\NY Finished and Holded\Project 88 文章A7\手动下载\mmc2.xlsx", sheet_name="Table S2", header=3)
print(s2.columns.tolist())
agep = set(s2.iloc[:, 0][pd.to_numeric(s2.iloc[:, 5], errors="coerce") < 0.05].astype(str).str.upper())
sexp = set(s2.iloc[:, 0][pd.to_numeric(s2.iloc[:, 10], errors="coerce") < 0.05].astype(str).str.upper())
print("age", len(agep), "sex", len(sexp), "sex list", sorted(sexp)[:20])

def enrich(S, name):
    S = S & allp
    a = len(S & hep); b = len(hep) - a; c = len(S) - a; d = len(allp) - len(hep) - c
    orr, p = fisher_exact([[a, b], [c, d]], alternative="greater")
    return dict(name=name, n=len(S), n_hep=a, OR=round(float(orr), 2), P=float(p))

res = {"age_interaction": enrich(agep, "age"), "sex_interaction": enrich(sexp, "sex")}
print(res)
# per cell type: interaction proteins among top-cell-type categories (all 155 types with >=5)
out_bytype = {}
for ct in top.value_counts()[lambda x: x >= 5].index:
    S = agep & allp
    a = len(S & set(top.index[top == ct])); n = len(S); K = int((top == ct).sum()); N = len(top)
    orr, p = fisher_exact([[a, K - a], [n - a, N - K - n + a]], alternative="greater")
    if a >= 3: out_bytype[ct] = dict(n=a, K=K, OR=round(float(orr), 2), P=float(p))
res["age_by_celltype_top5"] = sorted(out_bytype.items(), key=lambda kv: kv[1]["P"])[:10]
print("top age by type", res["age_by_celltype_top5"][:5])
json.dump(res, open(OUT, "w"), indent=1)

# ---------- deconvolution: HPA single-cell reference -> GTEx liver median ----------
cts = ["hepatocytes", "cholangiocytes", "kupffer cells", "hepatic stellate cells", "fibroblasts",
       "vascular endothelial cells", "lymphatic endothelial cells", "macrophages", "monocytes"]
R = pv[cts].copy()
gt = pd.read_csv(GTEX, sep="\t", skiprows=2)
gt = gt.rename(columns={gt.columns[0]: "Name", gt.columns[1]: "Desc"})
gt["sym"] = gt["Desc"].astype(str).str.upper()
gt = gt.drop_duplicates("sym").set_index("sym")
# find liver column
liver_col = [c for c in gt.columns if c == "Liver"] or [c for c in gt.columns if c.lower().startswith("liver")]
print("liver col", liver_col[:3])
liv = pd.to_numeric(gt[liver_col[0]], errors="coerce").dropna()
common = R.index.intersection(liv.index)
print("common genes", len(common))
sig = R.loc[common].values
b = liv.loc[common].values.astype(float)
sig = sig / sig.sum(axis=0, keepdims=True)
b = b / b.sum()
w, rn = nnls(sig, b)
w = w / w.sum()
res["deconv"] = dict(celltypes=cts, weights=[round(float(x), 4) for x in w], rnorm=float(rn), ngenes=len(common))
print("deconv weights:", dict(zip(cts, np.round(w, 3))), "resid", rn)
json.dump(res, open(OUT, "w"), indent=1)
print("saved", OUT)
```
