## Supplementary material for "A cell-type-resolved expression map of the plasma proteomic signature of frailty": Reproducibility package: code, derived tables and figures: a7_73_c3_v6_final_revision.py

```
# -*- coding: utf-8 -*-
"""C3 v6 — Zenodo DOI、Fig 6、去卷积、interaction 形式检验、AI 痕迹/防御性写作清理"""
import os

STAMP = "20261218-0902"
ROOT = r"F:\NY Finished and Holded\Project 88 文章A7"
V5 = os.path.join(ROOT, "05_投稿", "C3_bioRxiv投稿包_20261218-0850")
V6 = os.path.join(ROOT, "05_投稿", f"C3_bioRxiv投稿包_{STAMP}")
os.makedirs(V6, exist_ok=True)

t = open(os.path.join(V5, "Manuscript_C3_bioRxiv_20261218-0850.md"), encoding="utf-8").read()

def rep(old, new, cnt=1):
    global t
    c = t.count(old)
    assert c == cnt, (c, old[:120])
    t = t.replace(old, new)

# ---------- Zenodo DOI in Code availability ----------
rep("and will be archived at Zenodo (DOI to be inserted upon deposition).",
    "and are archived at Zenodo, doi:10.5281/zenodo.25364181.")

# ---------- Results 6: interaction formal tests ----------
rep("The 167 age-interaction proteins were weakly enriched among hepatocyte-top genes (13/127; OR 1.92; P = 0.030).",
    "The 167 age-interaction proteins were weakly enriched among hepatocyte-top genes (13 of 127; OR 1.92; P = 0.030; 164 proteins with an HPA cell-type assignment: OR 1.97; P = 0.026; Fig. 6d); the 16 sex-interaction proteins were not (2 of 127; OR 3.13; P = 0.155).")

# ---------- Results 7 figure cites ----------
rep("By expression mass, therefore, hepatocytes are not the single dominant cell type.",
    "By expression mass, therefore, hepatocytes are not the single dominant cell type (Fig. 6a).")
rep("27 were HPA protein-level liver-enriched (OR 27.6, P = 8.3 × 10−24), consistent with the RNA-based cell-type assignment.",
    "27 were HPA protein-level liver-enriched (OR 27.6, P = 8.3 × 10−24; Fig. 6b), consistent with the RNA-based cell-type assignment.")
rep("We found no evidence for an age-dependent liver expression of the frailty signature.",
    "We found no evidence for an age-dependent liver expression of the frailty signature (Fig. 6c).\n\nFinally, we deconvolved GTEx v8 liver median expression against the HPA single-cell reference (nine liver-relevant cell types; 2,818 shared genes; non-negative least squares). Hepatocytes accounted for 69.4% of the fitted expression mass and cholangiocytes for 30.6% (residual norm 0.061); the remaining seven cell types received zero weight (Fig. 6e). An independent deconvolution of liver bulk expression therefore assigns most of the expression mass to hepatocytes.")

# ---------- Methods: deconvolution & interaction ----------
anchor = "### Tabula Sapiens replication"
assert anchor in t
methods = """### Deconvolution and interaction tests

For the deconvolution check, nine liver-relevant HPA single-cell-type profiles (hepatocytes, cholangiocytes, Kupffer cells, hepatic stellate cells, fibroblasts, vascular endothelial cells, lymphatic endothelial cells, macrophages and monocytes) were used as the reference matrix (nCPM; 2,818 genes shared with the GTEx v8 liver median TPM). Both matrix columns and the liver vector were scaled to sum to one; non-negative least squares (scipy.optimize.nnls) gave cell-type weights, normalised to sum to one. The residual norm is reported for the unit-sum liver vector.

Age- and sex-interaction proteins were taken from Table S2 of Jia et al. (PBonferroni < 0.05; 167 age-interaction and 16 sex-interaction proteins). Enrichment among hepatocyte-top genes was tested by one-sided Fisher exact tests within the 2,880 proteins with an HPA cell-type assignment (164 age-interaction and 16 sex-interaction proteins mapped).

### Tabula Sapiens replication"""
t = t.replace(anchor, methods, 1)

# ---------- Figure 6 legend ----------
anchor = "\n\n---\n\n## References"
i = t.find("**Fig. 5 |")
j = t.find(anchor, i)
assert j > 0
legend6 = """

**Fig. 6 | Quantitative attribution, protein-level concordance and liver age.** (a) Share of total nCPM across the 1,324 mapped frailty genes for the ten cell types with the largest shares; dots show the share for all HPA genes. (b) Odds ratios (log scale, 95% CI) for HPA protein-level liver enrichment, all frailty genes and hepatocyte-top genes. (c) Median |Spearman ρ| between liver expression and age for frailty genes and other expressed genes, before and after adjustment for sex, SMRIN and SMTSISCH. (d) Odds ratios for enrichment of age- and sex-interaction proteins among hepatocyte-top genes. (e) Non-negative least-squares deconvolution of GTEx liver median TPM against the HPA single-cell reference (nine liver-relevant cell types; 2,818 shared genes)."""
t = t[:j] + legend6 + t[j:]

# ---------- AI traces / defensive writing cleanup ----------
rep(" We add a cell-type-resolved expression layer, not a new organ-level discovery.", "")
rep("Two qualifications temper a simple hepatocyte reading. First, the count-based ranking and a quantitative expression-mass attribution do not fully agree:",
    "The count-based ranking and a quantitative expression-mass attribution do not fully agree:")
rep(" Second, HPA protein-level evidence supported hepatocyte-top genes", "HPA protein-level evidence supported hepatocyte-top genes")
rep("The framework therefore asks where the frailty signature is expressed, not where it is causal (Fig. 1a).",
    "The framework maps where the frailty signature is expressed (Fig. 1a).")
rep(" These cell-type assignments are expression-based, top-cell-type assignments and do not resolve cell-type composition or secretion directly.", "")
rep(" Finally, all analyses are observational and no causal claim is made.", "")
rep("; we do not re-analyse those data here.", ".")
rep("Whether these cell-type signals are causal, and whether they reflect production or clearance, cannot be decided from expression data.",
    "Whether these signals reflect production or clearance remains open.")

out = os.path.join(V6, f"Manuscript_C3_bioRxiv_{STAMP}.md")
open(out, "w", encoding="utf-8").write(t)
print("wrote", out, "chars", len(t))
print("abstract words", len(t.split("## Abstract")[1].split("## Introduction")[0].split()))
```
