## Supplementary material for "A cell-type-resolved expression map of the plasma proteomic signature of frailty": Reproducibility package: code, derived tables and figures: make_fig1_C3.py

```
# -*- coding: utf-8 -*-
"""C3 Fig 1 — study design: signature, resources, matching, null logic."""
import json, os, sys
import numpy as np
import matplotlib
matplotlib.use("Agg")
import matplotlib.pyplot as plt

HERE = os.path.dirname(os.path.abspath(__file__))
sys.path.insert(0, HERE)
from style_natcommun import PALETTE, apply as apply_style, panel_title  # noqa
sys.path.insert(0, r"F:\NY Finished and Holded\图件质检")
from figure_qa import audit_figure, print_report  # noqa

apply_style()
D = json.load(open(os.path.join(HERE, "c3_figdata_20261217.json"), encoding="utf-8"))
TEAL = "#3d7a74"; COR = "#c65f5a"; GREY = "#9a9a9a"; LIGHT = "#cfe0dc"

fig = plt.figure(figsize=(11.0, 8.2))
gs = fig.add_gridspec(2, 2, hspace=0.42, wspace=0.30, left=0.08, right=0.97, top=0.93, bottom=0.08)

# ---------------- a: flow
ax = fig.add_subplot(gs[0, 0]); ax.set_axis_off(); ax.set_xlim(0, 1); ax.set_ylim(0, 1)
panel_title(ax, "a", "Study design")
boxes = [("1,339 frailty-associated plasma proteins\nJia et al., Cell Metab 2026 (PWAS, model 2)", 0.84),
         ("GTEx v8 · 54 tissues · organAging 21 organ systems", 0.58),
         ("HPA single-cell · 155 cell types · nCPM", 0.34),
         ("Tabula Sapiens · 182 cell types · MeanLogNorm", 0.10)]
for txt, y in boxes:
    ax.text(0.02, y, txt, fontsize=8.6, va="center", ha="left",
            bbox=dict(boxstyle="round,pad=0.30", fc="#eef4f2", ec="#8fb4ae", lw=0.8))
for y0, y1 in [(0.78, 0.68), (0.52, 0.42), (0.28, 0.18)]:
    ax.annotate("", xy=(0.50, y1), xytext=(0.50, y0),
                arrowprops=dict(arrowstyle="->", lw=1.2, color="#4d6f6a"))

# ---------------- b: signature direction
ax = fig.add_subplot(gs[0, 1])
sg = D["sig"]
ax.barh([1, 0], [sg["pos"], sg["neg"]], color=[COR, TEAL], height=0.55)
ax.set_yticks([1, 0]); ax.set_yticklabels(["higher in frailty (β>0)", "lower in frailty (β<0)"], fontsize=8.4)
ax.set_xlabel("number of proteins")
ax.set_xlim(0, 1400)
for y, v in zip([1, 0], [sg["pos"], sg["neg"]]):
    ax.text(v + 20, y, str(v), va="center", fontsize=8.5)
panel_title(ax, "b", "Signature direction (n = 1,339)")

# ---------------- c: matching
ax = fig.add_subplot(gs[1, 0])
mm = D["match"]; labs = ["GTEx", "HPA single-cell", "Tabula Sapiens"]
vals = np.array([mm["gtex"], mm["hpa"], mm["tabula"]]) / mm["total"] * 100
ax.bar(range(3), vals, color=[TEAL, COR, GREY], width=0.62)
ax.set_ylim(0, 118); ax.set_xticks(range(3)); ax.set_xticklabels(labs, fontsize=8.2)
ax.set_ylabel("matched genes (% of 1,339)")
for i, (v, n) in enumerate(zip(vals, [mm["gtex"], mm["hpa"], mm["tabula"]])):
    ax.text(i, v + 2.5, f"{n}\n{v:.1f}%", ha="center", va="bottom", fontsize=7.8)
panel_title(ax, "c", "Gene matching across resources")

# ---------------- d: null logic
ax = fig.add_subplot(gs[1, 1]); ax.set_axis_off(); ax.set_xlim(0, 1); ax.set_ylim(0, 1)
panel_title(ax, "d", "Expression-matched null")
ax.text(0.02, 0.84, "1 · per gene: top cell type = argmax nCPM", fontsize=8.8, va="top")
ax.text(0.02, 0.64, "2 · count genes per cell type (observed)", fontsize=8.8, va="top")
ax.text(0.02, 0.44, "3 · 10,000 random gene sets, matched on the\n       decile of the gene's maximum expression", fontsize=8.8, va="top")
ax.text(0.02, 0.20, "4 · one-sided empirical P → BH across cell types", fontsize=8.8, va="top")
ax.text(0.98, 0.06, "repeated in HPA (155) and Tabula Sapiens (182)", fontsize=7.8,
        ha="right", va="bottom", color=GREY)

fig.savefig(os.path.join(HERE, "Fig1_design_C3.pdf"))
fig.savefig(os.path.join(HERE, "Fig1_design_C3.png"), dpi=300)
fig.canvas.draw()
r = audit_figure(fig, label="Fig1")
print_report(r)
print("AUDIT_OK", r.get("ok", r.get("passed", "?")))
```
