## Supplementary material for "A cell-type-resolved expression map of the plasma proteomic signature of frailty": Reproducibility package: code, derived tables and figures: make_fig2_C3.py

```
# -*- coding: utf-8 -*-
"""C3 Fig 2 — organ-level enrichment (organAging 21 systems; HPA liver R2)."""
import json, os, sys
import numpy as np
import matplotlib
matplotlib.use("Agg")
import matplotlib.pyplot as plt

HERE = os.path.dirname(os.path.abspath(__file__))
sys.path.insert(0, HERE)
from style_natcommun import PALETTE, apply as apply_style, panel_title  # noqa
sys.path.insert(0, r"F:\NY Finished and Holded\图件质检")
from figure_qa import audit_figure, print_report  # noqa

apply_style()
D = json.load(open(os.path.join(HERE, "c3_figdata_20261217.json"), encoding="utf-8"))
TEAL = "#3d7a74"; COR = "#c65f5a"; GREY = "#9a9a9a"

fig = plt.figure(figsize=(12.5, 8.8))
gs = fig.add_gridspec(2, 2, hspace=0.42, wspace=0.42, left=0.14, right=0.97, top=0.94, bottom=0.08)

# ---- a: forest of 21 organ systems
ax = fig.add_subplot(gs[0, 0])
rows = [r for r in D["organ"] if r["OR"] == r["OR"]]
rows = sorted(rows, key=lambda r: r["OR"])
y = np.arange(len(rows))
for i, r in enumerate(rows):
    col = COR if r["q"] < 0.05 else TEAL
    ax.plot([r["lo"], r["hi"]], [i, i], color=col, lw=1.0, alpha=0.9)
    ax.plot(r["OR"], i, "o", color=col, ms=3.2)
ax.axvline(1, color="#bbbbbb", lw=0.8, ls="--")
ax.set_xscale("log")
ax.set_xlim(0.2, 80)
ax.set_yticks(y); ax.set_yticklabels([f'{r["organ"]} ({r["k"]}/{r["K"]})' for r in rows], fontsize=6.4)
ax.set_xlabel("odds ratio (frailty genes in organ-specific list)", fontsize=8.4)
ax.set_xticks([0.25, 1, 4, 16, 64]); ax.set_xticklabels(["0.25", "1", "4", "16", "64"])
ax.text(0.98, 0.02, "coral: q < 0.05 (BH)", transform=ax.transAxes, ha="right", fontsize=7.2, color=COR)
panel_title(ax, "a", "Organ-system enrichment (21 systems)", dx_title=0.048, title_size=8.8)

# ---- b: liver observed vs expected
ax = fig.add_subplot(gs[0, 1])
lr = [r for r in D["organ"] if r["organ"] == "Liver"][0]
exp = lr["K"] * 1339 / 2911
ax.bar([0, 1], [lr["k"], exp], color=[COR, "#bfc7c5"], width=0.6)
ax.set_xticks([0, 1]); ax.set_xticklabels(["observed", "expected"], fontsize=8.4)
ax.set_ylabel("frailty genes in\norgan-specific list")
for i, v in enumerate([lr["k"], exp]):
    ax.text(i, v + 1.5, f"{v:.1f}", ha="center", va="bottom", fontsize=8.0)
ax.set_ylim(0, 62)
ax.text(0.5, 0.93, "OR 2.06 · q = 0.027", transform=ax.transAxes, ha="center", fontsize=8.2, color=COR)
panel_title(ax, "b", "Liver (organAging list)")

# ---- c: HPA tissue-level liver R2
ax = fig.add_subplot(gs[1, 1])
hl = D["hpa_liver"]
ax.bar([0], [hl["k"]], color=COR, width=0.5)
ax.bar([1], [hl["null_mean"]], color="#bfc7c5", width=0.5)
ax.errorbar([1], [hl["null_mean"]], yerr=[hl["null_sd"]], fmt="o", color=TEAL, capsize=4, ms=6)
ax.set_xticks([0, 1]); ax.set_xticklabels(["observed", "null ± SD"], fontsize=8.4)
ax.set_ylabel("frailty genes in HPA\nliver tissue-enriched set")
ax.text(0, hl["k"] + 2, str(hl["k"]), ha="center", va="bottom", fontsize=8.2)
ax.text(1, hl["null_mean"] + hl["null_sd"] + 2, f'{hl["null_mean"]}\n± {hl["null_sd"]}', ha="center", va="bottom", fontsize=7.8)
ax.set_ylim(0, 82)
ax.text(0.5, 0.92, "OR 2.28 · P = 5.3e-5 · emp P = 0.0001", transform=ax.transAxes, ha="center", fontsize=7.8, color=COR)
panel_title(ax, "c", "HPA tissue-level liver set (R2)")

# ---- d: organ-specific fraction (no enrichment)
ax = fig.add_subplot(gs[1, 0])
u = D["organ_union"]
vals = [u["frail"] / 1339 * 100, u["all_frac"]]
ax.bar([0, 1], vals, color=[TEAL, "#bfc7c5"], width=0.6)
ax.set_xticks([0, 1]); ax.set_xticklabels(["frailty genes", "all 2,911 proteins"], fontsize=8.4)
ax.set_ylabel("organ-specific (%)")
ax.set_ylim(0, 30)
for i, v in enumerate(vals):
    ax.text(i, v + 0.6, f"{v:.1f}%", ha="center", va="bottom", fontsize=8.2)
ax.text(0.5, 0.93, "260/1,339 vs 566/2,911", transform=ax.transAxes, ha="center", fontsize=8.0, color="#555555")
panel_title(ax, "d", "Organ-specific fraction (union of 21 systems)")

fig.savefig(os.path.join(HERE, "Fig2_organ_C3.pdf"))
fig.savefig(os.path.join(HERE, "Fig2_organ_C3.png"), dpi=300)
fig.canvas.draw()
print_report(audit_figure(fig, label="Fig2"))
```
