## Supplementary material for "A cell-type-resolved expression map of the plasma proteomic signature of frailty": Reproducibility package: code, derived tables and figures: make_fig3_C3.py

```
# -*- coding: utf-8 -*-
"""C3 Fig 3 — HPA single-cell: top-cell-type enrichment vs expression-matched null."""
import json, os, sys
import numpy as np
import matplotlib
matplotlib.use("Agg")
import matplotlib.pyplot as plt

HERE = os.path.dirname(os.path.abspath(__file__))
sys.path.insert(0, HERE)
from style_natcommun import PALETTE, apply as apply_style, panel_title  # noqa
sys.path.insert(0, r"F:\NY Finished and Holded\图件质检")
from figure_qa import audit_figure, print_report  # noqa

apply_style()
D = json.load(open(os.path.join(HERE, "c3_figdata_20261217.json"), encoding="utf-8"))
TEAL = "#3d7a74"; COR = "#c65f5a"; GREY = "#9a9a9a"

cn = D["hpa_null"]
sig = sorted([r for r in cn if r["q"] < 0.05], key=lambda r: r["n_obs"])

fig = plt.figure(figsize=(11.5, 9.2))
gs = fig.add_gridspec(2, 2, hspace=0.42, wspace=0.42, left=0.22, right=0.97, top=0.94, bottom=0.08)

# ---- a: observed vs null (significant cell types)
ax = fig.add_subplot(gs[:, 0])
yy = np.arange(len(sig))
ax.barh(yy, [r["n_obs"] for r in sig], color=TEAL, alpha=0.75, height=0.7)
ax.errorbar([r["null_mean"] for r in sig], yy, xerr=[r["null_sd"] for r in sig],
            fmt="o", color="black", ms=3.2, elinewidth=0.8, capsize=2)
ax.set_yticks(yy); ax.set_yticklabels([r["celltype"] for r in sig], fontsize=7.6)
ax.set_xlabel("frailty genes with this top cell type")
ax.set_xticks([0, 20, 40, 60, 80])
ax.text(0.98, 0.02, "bar = observed; dot = null mean ± SD (10,000 draws)", transform=ax.transAxes,
        ha="right", fontsize=7.2, color="#555555")
panel_title(ax, "a", "Top cell types enriched (18 of 27 tested)", dx_title=0.05, title_size=8.8)

right = gs[:, 1].subgridspec(3, 1, hspace=0.55)

# ---- b: hepatocyte null distribution
ax = fig.add_subplot(right[0])
nh = np.array(D["hpa_hepatocyte_null"])
ax.hist(nh, bins=30, color="#b8cbc7", edgecolor="white", lw=0.3)
ax.axvline(80, color=COR, lw=1.8)
ax.text(78, ax.get_ylim()[1] * 0.90, "observed = 80", ha="right", va="top", fontsize=8.0, color=COR)
ax.set_xlabel("null count (hepatocyte top cell type)", fontsize=8.0)
ax.set_xticks([20, 40, 60, 80])
ax.set_ylabel("frequency", fontsize=8.0)
ax.text(0.03, 0.93, "null 34.8 ± 5.6\nemp P < 1e-4", transform=ax.transAxes, va="top", fontsize=7.8)
panel_title(ax, "b", "Hepatocyte observed vs null", dx_title=0.05)

# ---- c: direction controls (depleted)
ax = fig.add_subplot(right[1])
dep = [r for r in cn if r["celltype"] in ("neutrophils", "early spermatids", "late primary spermatocytes")]
x = np.arange(len(dep)); w = 0.38
ax.bar(x - w / 2, [r["n_obs"] for r in dep], width=w, color=TEAL, label="observed")
ax.bar(x + w / 2, [r["null_mean"] for r in dep], width=w, color="#bfc7c5", label="null mean")
ax.set_xticks(x); ax.set_xticklabels(["neutrophils", "early\nspermatids", "late primary\nspermatocytes"], fontsize=6.8)
ax.set_ylabel("gene count", fontsize=8.0)
ax.legend(fontsize=6.5, loc="upper right")
panel_title(ax, "c", "Direction controls (depleted)", dx_title=0.05)

# ---- d: all 27 tested scatter
ax = fig.add_subplot(right[2])
xs = np.array([r["null_mean"] for r in cn]); ys = np.array([r["n_obs"] for r in cn])
ax.plot([0, 90], [0, 90], ls="--", color="#999999", lw=0.8)
ax.scatter(xs, ys, s=14, color=TEAL, zorder=3)
for nm in ("hepatocytes", "neutrophils"):
    r = [q for q in cn if q["celltype"] == nm][0]
    ax.annotate(nm, xy=(r["null_mean"], r["n_obs"]), xytext=(6, 4), textcoords="offset points", fontsize=6.6)
ax.set_xlabel("null mean", fontsize=8.0); ax.set_ylabel("observed", fontsize=8.0)
ax.set_xlim(0, 80); ax.set_ylim(0, 110)
panel_title(ax, "d", "All 27 tested cell types", dx_title=0.05)

fig.savefig(os.path.join(HERE, "Fig3_celltype_C3.pdf"))
fig.savefig(os.path.join(HERE, "Fig3_celltype_C3.png"), dpi=300)
fig.canvas.draw()
print_report(audit_figure(fig, label="Fig3"))
```
