## Supplementary material for "A cell-type-resolved expression map of the plasma proteomic signature of frailty": Reproducibility package: code, derived tables and figures: make_fig4_C3.py

```
# -*- coding: utf-8 -*-
"""C3 Fig 4 — robustness: secretome constraint and continuous specificity (tau)."""
import json, os, sys
import numpy as np
import matplotlib
matplotlib.use("Agg")
import matplotlib.pyplot as plt

HERE = os.path.dirname(os.path.abspath(__file__))
sys.path.insert(0, HERE)
from style_natcommun import PALETTE, apply as apply_style, panel_title  # noqa
sys.path.insert(0, r"F:\NY Finished and Holded\图件质检")
from figure_qa import audit_figure, print_report  # noqa

apply_style()
D = json.load(open(os.path.join(HERE, "c3_figdata_20261217.json"), encoding="utf-8"))
TEAL = "#3d7a74"; COR = "#c65f5a"; GREY = "#9a9a9a"

fig = plt.figure(figsize=(11.5, 8.8))
gs = fig.add_gridspec(2, 2, hspace=0.42, wspace=0.38, left=0.16, right=0.97, top=0.94, bottom=0.08)

# ---- a: secretome proportion
ax = fig.add_subplot(gs[0, 0])
s = D["secretome"]
ax.bar([0, 1], [s["pct"], s["bg_pct"]], color=[COR, "#bfc7c5"], width=0.6)
ax.set_xticks([0, 1]); ax.set_xticklabels(["frailty genes", "all HPA genes"], fontsize=8.4)
ax.set_ylabel("secreted (%)")
for i, v in enumerate([s["pct"], s["bg_pct"]]):
    ax.text(i, v + 1.2, f"{v}%", ha="center", va="bottom", fontsize=8.2)
ax.set_ylim(0, 62)
ax.set_yticks([0, 20, 40, 60])
ax.text(0.5, 0.93, "OR 7.81 · P = 9e-228 · 620/1,324", transform=ax.transAxes, ha="center", fontsize=8.0, color=COR)
panel_title(ax, "a", "Secretome annotation (HPA)")

# ---- b: secreted-restricted ORs
ax = fig.add_subplot(gs[0, 1])
rs = s["restricted"]
names = [r[0] for r in rs][::-1]; ors = [r[4] for r in rs][::-1]; ps = [r[5] for r in rs][::-1]
yy = np.arange(len(names))
ax.barh(yy, ors, color=TEAL, height=0.65)
ax.axvline(1, color="#bbbbbb", ls="--", lw=0.8)
ax.set_yticks(yy); ax.set_yticklabels(names, fontsize=7.4)
ax.set_xlabel("OR within secreted proteins")
for i, (o, p) in enumerate(zip(ors, ps)):
    ax.text(o + 0.08, i, f"P={p:.3g}", va="center", fontsize=6.8)
ax.set_xlim(0, 6.2)
ax.set_xticks([0, 1, 2, 3, 4, 5, 6])
panel_title(ax, "b", "Cell-type enrichment within secreted proteins")

# ---- c: GTEx tau
ax = fig.add_subplot(gs[1, 0])
a = np.array(D["tau_gtex_frail"]); b = np.array(D["tau_gtex_bg"])
bins = np.linspace(0.3, 1.0, 60)
ax.hist(b, bins=bins, density=True, histtype="step", color=GREY, lw=1.3, label="all 2,911 proteins")
ax.hist(a, bins=bins, density=True, histtype="step", color=COR, lw=1.6, label="frailty genes")
ax.axvline(np.median(a), color=COR, ls=":", lw=1.0)
ax.axvline(np.median(b), color=GREY, ls=":", lw=1.0)
ax.set_xlabel("GTEx tissue specificity τ (54 tissues)")
ax.set_ylabel("density")
ax.legend(fontsize=7.2, loc="upper left")
ax.text(0.97, 0.06, "median 0.861 vs 0.831\nP = 2.6e-6", transform=ax.transAxes, ha="right", fontsize=7.8)
panel_title(ax, "c", "GTEx tissue-specificity τ")

# ---- d: HPA cell-type tau
ax = fig.add_subplot(gs[1, 1])
a2 = np.array(D["tau_ct_frail"]); b2 = np.array(D["tau_ct_bg"])
bins = np.linspace(0.6, 1.0, 60)
ax.hist(b2, bins=bins, density=True, histtype="step", color=GREY, lw=1.3, label="all HPA genes")
ax.hist(a2, bins=bins, density=True, histtype="step", color=COR, lw=1.6, label="frailty genes")
ax.set_xlabel("HPA cell-type specificity τ (155 cell types)")
ax.set_xticks([0.6, 0.7, 0.8, 0.9, 1.0])
ax.set_ylabel("density")
ax.legend(fontsize=7.2, loc="upper left")
ax.text(0.97, 0.06, "median 0.957 vs 0.925\nP = 6e-47", transform=ax.transAxes, ha="right", fontsize=7.8)
panel_title(ax, "d", "HPA cell-type specificity τ")

fig.savefig(os.path.join(HERE, "Fig4_robustness_C3.pdf"))
fig.savefig(os.path.join(HERE, "Fig4_robustness_C3.png"), dpi=300)
fig.canvas.draw()
print_report(audit_figure(fig, label="Fig4"))
```
