## Supplementary material for "A cell-type-resolved expression map of the plasma proteomic signature of frailty": Reproducibility package: code, derived tables and figures: make_fig5_C3.py

```
# -*- coding: utf-8 -*-
"""C3 Fig 5 — R1 replication in Tabula Sapiens."""
import json, os, sys
import numpy as np
import matplotlib
matplotlib.use("Agg")
import matplotlib.pyplot as plt

HERE = os.path.dirname(os.path.abspath(__file__))
sys.path.insert(0, HERE)
from style_natcommun import PALETTE, apply as apply_style, panel_title  # noqa
sys.path.insert(0, r"F:\NY Finished and Holded\图件质检")
from figure_qa import audit_figure, print_report  # noqa

apply_style()
D = json.load(open(os.path.join(HERE, "c3_figdata_20261217.json"), encoding="utf-8"))
TEAL = "#3d7a74"; COR = "#c65f5a"; GREY = "#9a9a9a"

tn = D["tabula_null"]
hn = {r["celltype"]: r for r in D["hpa_null"]}

fig = plt.figure(figsize=(11.5, 8.8))
gs = fig.add_gridspec(2, 2, hspace=0.45, wspace=0.38, left=0.10, right=0.97, top=0.94, bottom=0.08)

# ---- a: Tabula hepatocyte null
ax = fig.add_subplot(gs[0, 0])
nh = np.array(D["tabula_hepatocyte_null"])
ax.hist(nh, bins=30, color="#b8cbc7", edgecolor="white", lw=0.3)
ax.axvline(39, color=COR, lw=1.8)
ax.text(37, ax.get_ylim()[1] * 0.9, "observed = 39", ha="right", va="top", fontsize=8.2, color=COR)
ax.set_xlabel("null count (hepatocyte top cell type)")
ax.set_ylabel("frequency")
ax.text(0.03, 0.93, "null 26.3 ± 4.8\nemp P = 0.0074", transform=ax.transAxes, va="top", fontsize=8.0)
panel_title(ax, "a", "Tabula Sapiens: hepatocyte observed vs null")

# ---- b: five targets obs vs null
ax = fig.add_subplot(gs[0, 1])
labels = [r["celltype"].replace("(all)", "") for r in tn]
x = np.arange(len(tn)); w = 0.38
ax.bar(x - w / 2, [r["obs"] for r in tn], width=w, color=TEAL, label="observed")
ax.bar(x + w / 2, [r["null_mean"] for r in tn], width=w, color="#bfc7c5", label="null mean")
ax.set_xticks(x); ax.set_xticklabels(labels, fontsize=7.2, rotation=15, ha="right")
ax.set_ylabel("gene count")
ax.legend(fontsize=7.0, loc="upper right")
panel_title(ax, "b", "Five pre-registered targets (Tabula)")

# ---- c: O/E HPA vs Tabula
ax = fig.add_subplot(gs[1, 0])
pairs = [("hepatocytes", "hepatocyte"), ("enterocytes", "enterocyte(all)"),
         ("fibroblasts", "fibroblast(all)"), ("macrophages", "macrophage(all)"),
         ("monocytes", "monocyte(all)")]
hb = []; tb = []
for h, t in pairs:
    hb.append(hn[h]["n_obs"] / hn[h]["null_mean"])
    tt = [r for r in tn if r["celltype"] == t][0]
    tb.append(tt["obs"] / tt["null_mean"])
xx = np.arange(len(pairs)); w = 0.38
ax.bar(xx - w / 2, hb, width=w, color=COR, label="HPA single-cell")
ax.bar(xx + w / 2, tb, width=w, color=TEAL, label="Tabula Sapiens")
ax.axhline(1, color="#bbbbbb", ls="--", lw=0.8)
ax.set_xticks(xx); ax.set_xticklabels([p[0] for p in pairs], fontsize=7.6, rotation=15, ha="right")
ax.set_ylabel("observed / null mean")
ax.legend(fontsize=7.0)
panel_title(ax, "c", "Replication: HPA vs Tabula Sapiens")

# ---- d: text block
ax = fig.add_subplot(gs[1, 1]); ax.set_axis_off(); ax.set_xlim(0, 1); ax.set_ylim(0, 1)
panel_title(ax, "d", "What replicated, what could not")
txt = ("matched: 1,325 / 1,339 genes (99.0%)\n"
       "replicated: hepatocyte (P=0.0074),\n"
       "  enterocyte, fibroblast, macrophage, monocyte\n"
       "not testable in Tabula Sapiens:\n"
       "  Kupffer cells · Hofbauer cells (no such label)")
ax.text(0.02, 0.90, txt, fontsize=8.4, va="top", linespacing=1.45)

fig.savefig(os.path.join(HERE, "Fig5_tabula_C3.pdf"))
fig.savefig(os.path.join(HERE, "Fig5_tabula_C3.png"), dpi=300)
fig.canvas.draw()
print_report(audit_figure(fig, label="Fig5"))
```
