## Supplementary material for "A cell-type-resolved expression map of the plasma proteomic signature of frailty": Reproducibility package: code, derived tables and figures: style_natcommun.py

```
#!/usr/bin/env python
# -*- coding: utf-8 -*-
"""
[reference style] —— 共用样式层（Nature Communications 参考件）
=================================================================
来源：`s41467-026-79325-8_reference.pdf`（本地只读渲染，未上传）
规范：`04_图表/风格规范_NatCommun_s41467-026-79325-8.md`

**只放样式，不放绘图逻辑。** 四个 make_fig*.py 统一 import 本模块，
改风格时只改这里，不碰数据与布局。

用法：
    from style_natcommun import apply, PALETTE, panel_title
    apply()
"""
from __future__ import annotations

import matplotlib
import matplotlib.pyplot as plt

# --- 语义配色（见规范 §2）-------------------------------------------------
PALETTE = {
    "cd":       "#c65f5a",   # 目标
    "cd_var":   "#e8a49e",   # Cd 变体
    "metal":    "#4f8fbf",   # 其他金属盐
    "organic":  "#9a9a9a",   # 无关有机对照
    "vehicle":  "#009078",   # DMSO
    "anchor":   "#e9a83f",   # 地塞米松
    "grey":     "#8a8a8a",
    "lightgrey": "#d9d9d9",
    "sand":     "#e9dfa0",
    "navy":     "#0d3b6b",
    "purple":   "#8a72c0",
}

CMAP_SEQ = "viridis"

RC = {
    "font.family": "Arial",
    "font.size": 10.0,
    "axes.titlesize": 9.4,
    "axes.labelsize": 9.4,
    "xtick.labelsize": 8.6,
    "ytick.labelsize": 8.6,
    "legend.fontsize": 8.4,
    "axes.linewidth": 0.8,
    "axes.spines.top": False,
    "axes.spines.right": False,
    "axes.grid": False,
    "xtick.direction": "out",
    "ytick.direction": "out",
    "xtick.major.size": 2.5,
    "xtick.major.width": 0.8,
    "ytick.major.size": 2.5,
    "ytick.major.width": 0.8,
    "xtick.major.pad": 2.0,
    "ytick.major.pad": 2.0,
    "legend.frameon": False,
    "legend.handlelength": 0.9,
    "legend.handletextpad": 0.4,
    "legend.columnspacing": 1.0,
    "pdf.fonttype": 42,
    "ps.fonttype": 42,
    "savefig.dpi": 300,
    "figure.facecolor": "white",
    "axes.facecolor": "white",
}


def apply() -> None:
    """把规范套到全局 rcParams。"""
    matplotlib.rcParams.update(RC)


def panel_title(ax, letter: str, title: str = "", y: float = 1.015,
                dx_letter: float = 0.0, dx_title: float = 0.052,
                letter_size: float = 12.5, title_size: float = 9.4):
    """小写粗体面板编号 + 常规字重短标题（参考件版式）。

    编号放在轴外左上角，标题紧跟其后；两者都是 transAxes 坐标，
    因此与面板大小无关。
    """
    ax.set_title("")
    ax.text(dx_letter, y, letter, transform=ax.transAxes,
            fontsize=letter_size, fontweight="bold", va="bottom", ha="left",
            color="black", clip_on=False)
    if title:
        ax.text(dx_letter + dx_title, y, title, transform=ax.transAxes,
                fontsize=title_size, va="bottom", ha="left",
                color="black", clip_on=False)


def errorbar(ax, x, y, yerr, **kw):
    """统一的误差棒样式（细线小端帽）。"""
    base = dict(capsize=2.5, elinewidth=0.8, capthick=0.8, linewidth=1.0,
                markersize=4.2, zorder=4)
    base.update(kw)
    return ax.errorbar(x, y, yerr=yerr, **base)
```
