## Supplementary material for "A cell-type-resolved expression map of the plasma proteomic signature of frailty": Reproducibility package: code, derived tables and figures: tabula_aggregate.R

```
suppressMessages(library(data.table))
dir <- "D:/sc_data/project88/02_public/TabulaSapiens_xEnrich_20261217"
files <- list.files(dir, pattern="^Tabula_.*_long\\.rds$", full.names=TRUE)
cat(length(files), "rds files\n")
lst <- lapply(files, function(f){ x <- readRDS(f); x$organ <- sub("^Tabula_(.*)_long\\.rds$","\\1",basename(f)); x })
DT <- rbindlist(lst); rm(lst); gc()
cat("total rows", nrow(DT), "\n")
DT <- DT[!is.na(GeneSymbol) & GeneSymbol != ""]
agg <- DT[, .(MeanLogNorm=mean(MeanLogNorm), PctExpr=mean(PctExpr), n_org=.N), by=.(GeneSymbol, CellType)]
cat("agg rows", nrow(agg), " celltypes", uniqueN(agg$CellType), " genes", uniqueN(agg$GeneSymbol), "\n")
setorder(agg, GeneSymbol, -MeanLogNorm)
top <- agg[, .SD[1], by=GeneSymbol]
fwrite(top, file.path(dir, "tabula_top_celltype_by_gene_20261217.csv"))
fwrite(agg, file.path(dir, "tabula_agg_gene_celltype_20261217.csv"))
cat("wrote top rows", nrow(top), "\n")
print(head(sort(table(top$CellType), decreasing=TRUE), 25))
```
