## Supplementary material for "A cell-type-resolved expression map of the plasma proteomic signature of frailty": Reproducibility package: code, derived tables and figures: Fig5_tabula_C3.pdf

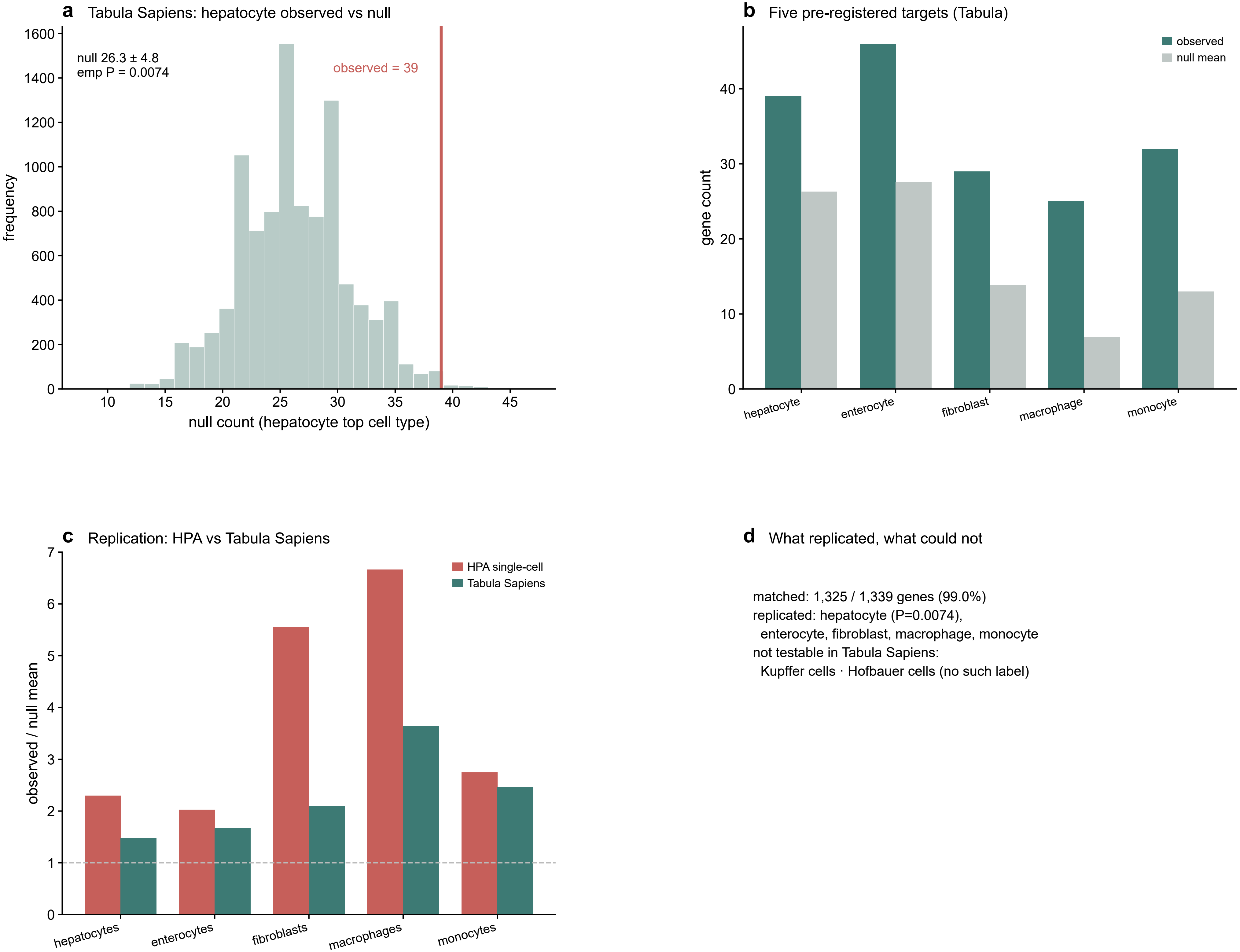


**d** What replicated, what could not

matched: 1,325 / 1,339 genes (99.0%)
replicated: hepatocyte (P=0.0074),
enterocyte, fibroblast, macrophage, monocyte
not testable in Tabula Sapiens:
Kupffer cells · Hofbauer cells (no such label)
