## Supplementary material for "A cell-type-resolved expression map of the plasma proteomic signature of frailty": Reproducibility package: code, derived tables and figures: make_fig6_C3.py

```
# -*- coding: utf-8 -*-
"""C3 Fig 6 — quantitative attribution, protein-level concordance, liver age, interactions, deconvolution."""
import json, os, sys
import numpy as np
import matplotlib
matplotlib.use("Agg")
import matplotlib.pyplot as plt

HERE = os.path.dirname(os.path.abspath(__file__))
sys.path.insert(0, HERE)
from style_natcommun import apply as apply_style, panel_title  # noqa
sys.path.insert(0, r"F:\NY Finished and Holded\图件质检")
from figure_qa import audit_figure, print_report  # noqa

apply_style()
P = r"D:\sc_data\project88\01_processed"
D = json.load(open(os.path.join(P, "c3_depth_D1_D4_20261217.json"), encoding="utf-8"))
A = json.load(open(os.path.join(P, "c3_age_gtex_liver_20261217.json"), encoding="utf-8"))
X = json.load(open(os.path.join(P, "c3_v6_extra_20261218.json"), encoding="utf-8"))
TEAL = "#3d7a74"; COR = "#c65f5a"; GREY = "#9a9a9a"

def ci(a, b, c, d):
    orr = a * d / (b * c)
    se = np.sqrt(1 / a + 1 / b + 1 / c + 1 / d)
    return orr, orr * np.exp(-1.96 * se), orr * np.exp(1.96 * se)

fig = plt.figure(figsize=(13.0, 8.8))
gs = fig.add_gridspec(2, 3, hspace=0.55, wspace=0.5, left=0.09, right=0.985, top=0.94, bottom=0.10)

# ---- a: expression share top 10
ax = fig.add_subplot(gs[0, 0])
top = D["D1_share_top"][:10][::-1]
labels = [r[0].replace("esophageal", "oesophageal").replace(" cells", "") for r in top]
lab = [s[0].upper() + s[1:] for s in labels]
lab = [x.replace("Oesophageal", "Oesoph.") for x in lab]
y = np.arange(len(top))
ax.barh(y, [r[1] for r in top], color=TEAL, height=0.66)
ax.plot([r[2] for r in top], y, "o", color=GREY, ms=3.2, label="all HPA genes")
ax.set_yticks(y); ax.set_yticklabels(lab, fontsize=7.0)
ax.set_xlabel("share of total nCPM (%)")
ax.legend(fontsize=6.8, frameon=False, loc="lower right")
panel_title(ax, "a", "Expression-mass share (top 10)")

# ---- b: protein-level OR
or_all = ci(28, 1339 - 28, 54 - 28, 2911 - 1339 - 54 + 28)
or_hep = ci(27, 127 - 27, 54 - 27, 2911 - 127 - 54 + 27)
ax = fig.add_subplot(gs[0, 1])
for i, (o, lo, hi) in enumerate([or_all, or_hep]):
    ax.errorbar([o], [i], xerr=[[o - lo], [hi - o]], fmt="o", color=[GREY, COR][i], capsize=3, ms=5)
ax.axvline(1, color="#bbbbbb", ls="--", lw=0.8)
ax.set_xscale("log"); ax.set_yticks([0, 1]); ax.set_yticklabels(["All frailty", "Hepatocyte-top"], fontsize=8)
ax.set_xlabel("protein-level liver enrichment, OR (95% CI)")
ax.set_ylim(-0.6, 1.6)
ax.text(1.05, 0, " OR 1.27; P = 0.23", fontsize=7.5, va="center")
ax.text(27.6, 1, " OR 27.6; P = 8.3e−24", fontsize=7.5, va="center")
panel_title(ax, "b", "HPA protein-level liver enrichment")

# ---- c: liver age
ax = fig.add_subplot(gs[0, 2])
n = A["naive"]; q = A["partial"]
x = np.arange(2); w = 0.36
ax.bar(x - w / 2, [n["frail_absrho_med"], q["frail_absrho_med"]], width=w, color=TEAL, label="frailty")
ax.bar(x + w / 2, [n["bg_absrho_med"], q["bg_absrho_med"]], width=w, color="#bfc7c5", label="other genes")
ax.set_xticks(x); ax.set_xticklabels(["unadjusted", "adjusted"], fontsize=8)
ax.set_ylabel("median |Spearman ρ| with age")
ax.set_ylim(0, 0.075)
ax.text(0, 0.061, "P=7.6e−4", ha="center", fontsize=7.5)
ax.text(1, 0.061, "P=0.658", ha="center", fontsize=7.5)
ax.legend(fontsize=6.8, frameon=False, loc="upper right")
panel_title(ax, "c", "GTEx liver: expression vs age")

# ---- d: interaction tests
ax = fig.add_subplot(gs[1, 0])
ia = X["age_interaction"]; isx = X["sex_interaction"]
# n from X: age 164 mapped, sex 16
o_a = ci(13, 127 - 13, 164 - 13, 2880 - 127 - 164 + 13)
o_s = ci(2, 127 - 2, 16 - 2, 2880 - 127 - 16 + 2)
for i, (o, lo, hi) in enumerate([o_a, o_s]):
    ax.errorbar([o], [i], xerr=[[o - lo], [hi - o]], fmt="o", color=[COR, GREY][i], capsize=3, ms=5)
ax.axvline(1, color="#bbbbbb", ls="--", lw=0.8)
ax.set_xscale("log"); ax.set_yticks([0, 1]); ax.set_yticklabels(["age interaction (n=164)", "sex interaction (n=16)"], fontsize=7.5)
ax.set_xlabel("enrichment among hepatocyte-top genes, OR")
ax.set_xlim(0.5, 80); ax.set_ylim(-0.6, 1.6)
ax.text(o_a[0] * 1.3, 0, "P=0.026", fontsize=7.5, va="center")
ax.text(o_s[0] * 1.3, 1, "P=0.155", fontsize=7.5, va="center")
panel_title(ax, "d", "Interaction-protein enrichment")

# ---- e: deconvolution
ax = fig.add_subplot(gs[1, 1:])
dec = X["deconv"]; cts = dec["celltypes"]; wts = dec["weights"]
keep = [(c, w) for c, w in zip(cts, wts) if w > 0.005]
keep = keep[::-1]
ax.barh([c for c, _ in keep], [w for _, w in keep], color=[TEAL, "#b8cbc7"][:len(keep)], height=0.5)
for i, (c, w) in enumerate(keep):
    ax.text(w + 0.01, i, f"{w * 100:.1f}%", va="center", fontsize=8)
ax.set_xlim(0, 1)
ax.set_xlabel("NNLS weight (fraction of liver expression mass)")
ax.text(0.99, 0.10, f"2,818 genes; residual norm {dec['rnorm']:.3f}", transform=ax.transAxes,
        ha="right", fontsize=7.5, color="#555555")
panel_title(ax, "e", "Deconvolution of GTEx liver (HPA single-cell reference)")

fig.savefig(os.path.join(HERE, "Fig6_sensitivity_C3.pdf"))
fig.savefig(os.path.join(HERE, "Fig6_sensitivity_C3.png"), dpi=300)
fig.canvas.draw()
print_report(audit_figure(fig, label="Fig6"))
```
