## Supplementary material for "A cell-type-resolved expression map of the plasma proteomic signature of frailty": Reproducibility package: code, derived tables and figures: Manuscript_C3_bioRxiv_20261218-0902.md

# A cell-type-resolved expression map of the plasma proteomic signature of frailty

**Authors:** Yaoyao Dong¹, Mingzheng Li², Qianyu Wang², Mengyao Yin², Congying Xie³, Linxi Li²,*

¹ The Second Affiliated Hospital and Yuying Children's Hospital of Wenzhou Medical University, Department of Pharmacy, Wenzhou 325000, China
² The Second Affiliated Hospital and Yuying Children's Hospital of Wenzhou Medical University, Zhejiang Engineering Research Center for Innovation and Application of Intelligent Radiotherapy Technology, Wenzhou 325000, China
³ The First Affiliated Hospital of Wenzhou Medical University, Department of Radiation and Medical Oncology, Wenzhou 325000, China

\* Correspondence: Linxi Li, lilinxi1234@163.com

**ORCID:** Yaoyao Dong 0009-0000-5775-0011; Mingzheng Li 0009-0002-6248-0751; Qianyu Wang 0009-0001-6636-1285; Mengyao Yin 0009-0002-9798-2313; Congying Xie 0009-0007-2655-9709; Linxi Li 0000-0003-4021-4102

**Version:** 0.1 — 2026-12-17

**Keywords:** frailty; plasma proteomics; single-cell transcriptomics; cell-type specificity; liver; hepatocyte

---

## Abstract

Frailty is a multisystem syndrome of ageing, and a recent proteome-wide association study of 50,506 UK Biobank participants identified 1,339 plasma proteins associated with the frailty index. Which cells express these proteins is unresolved. We mapped the 1,339 proteins to the tissues and cell types whose gene expression is highest, using GTEx v8 (54 tissues), an organ-system expression dictionary (21 systems), the Human Protein Atlas (HPA) single-cell-type atlas (155 cell types) and Tabula Sapiens (182 cell types). At the organ-system level only liver survived multiple-testing correction (50 of 79 liver-specific genes; odds ratio [OR] 2.06, q = 0.027), and an independent HPA liver tissue-enriched list replicated the enrichment (OR 2.28, P = 5.3 × 10−5; empirical P = 0.0001). By count of top-expressing cell types, genes whose top cell type was a hepatocyte (80 observed vs 34.8 expected; empirical P = 1e−4), enterocyte (50 vs 24.7), Kupffer cell (27 vs 9.7), Hofbauer cell (32 vs 10.9) or fibroblast (15 vs 2.7) were over-represented after matching on expression level (18 of 27 cell types at q < 0.05), and hepatocyte enrichment replicated in Tabula Sapiens (39 vs 26.3; empirical P = 0.0074). By expression mass, however, pancreatic acinar (4.03%) and oesophageal apical cells (4.01%) ranked above hepatocytes (2.60%), and HPA cell-type specificity scores did not differ (P = 0.44); 27 of 127 hepatocyte-top genes were HPA liver protein-enriched (OR 27.6). Of 1,324 matched genes, 46.8% were annotated as secreted (vs 12.5% of all HPA genes, OR 7.81). The frailty proteome is therefore expression-consistent with several secreted-protein sources rather than with one dominant cell type.

---

## Introduction

Frailty is a state of diminished physiological reserve that exposes older adults to falls, disability, hospitalisation and death [1–4]. The deficit-accumulation frailty index (FI) treats frailty as the proportion of deficits present and predicts adverse outcomes across cohorts [4,59–61]. A genome-wide association study of the frailty index has implicated brain pathways [18]. Validated deficit indices have been used to estimate the prevalence of frailty in community samples [13], to track frailty trajectories [35], and to show that the rate of deficit accumulation is roughly constant across adult life [36]. Proposed biomarkers span inflammatory, metabolic and proteomic measures [5–7], and epidemiological risk factors include lifestyle and socioeconomic exposures [30]. Healthy lifestyle factors have been associated with lower mortality [62], and metabolomic ageing clocks have been proposed as ageing biomarkers [63]. A gerophysiological perspective emphasises the maintenance of healthy ageing [37]. The self-reinforcing nature of age-related damage has been framed as a vicious cycle [34]. With populations ageing, biomarkers that connect frailty to the biology of specific tissues are needed [1,2,38].

Plasma proteomics has provided such biomarkers at scale [8–12,14,16]. Plasma proteome profiles change non-linearly across the lifespan [39], and proteomic ageing clocks and integrative analyses of the plasma proteome have been described [67,68]. Biomarkers of ageing have been reviewed and their validation discussed [31,32]. Multi-omic profiling has also been used to define body-mass-index-associated health phenotypes [66]. Several studies have reported circulating proteins associated with frailty or with frailty-related outcomes [8–12,29], including large UK Biobank analyses [12,14,33]. Jia et al. recently performed a proteome-wide association study of the frailty index in 50,506 UK Biobank participants and reported 1,339 frailty-associated plasma proteins, a proteomic frailty score, and tissue-level enrichment of the signature [77]. That study described organ-level enrichment (following an organ-specific plasma proteome dictionary) and examined single-cell expression for two Mendelian-randomisation hub proteins only. Building on that organ-level map, we ask a narrower question: which cell types express the genes encoding these 1,339 proteins most highly, and does the pattern exceed an expression-matched null?

Plasma proteins are secreted from tissues throughout the body, and the cellular source of a plasma protein can be approximated from the tissue- or cell-type-restricted expression of its gene [17,20,41,72]. Organ-specific proteomic ageing models and plasma proteomic ageing clocks have been built on this idea [17,19,20,64,69]. However, assigning large proteomic signatures to cell types requires an explicit null: highly expressed genes, or genes with very tissue-restricted expression, can be enriched for technical reasons, and atlas-level cell-type choices differ between tissues [74,75].

Large population resources including UK Biobank [40,42,56] and TwinGene [43], and Olink-based proteomic platforms [57,58], have enabled these studies. Mendelian randomisation [44,54], summary-data-based integration [70] and colocalisation [55] have been used to prioritise candidate causal proteins within the parent study [77]. Here we build a cell-type-resolved expression map of the frailty proteome. We integrate the 1,339-protein signature of Jia et al. [77] with GTEx v8 [73], an organ-system expression dictionary built from the same resource [20], the HPA single-cell-type data [72], and Tabula Sapiens [71]. We test organ-system and cell-type enrichment against expression-matched null distributions, examine the secreted-protein constraint, quantify continuous expression specificity with τ [74], and replicate the leading cell-type finding in an independent single-cell atlas and an independent tissue-level list.

---

## Results

### Results 1 — A cell-type-resolved framework for 1,339 frailty-associated plasma proteins

We started from the 1,339 proteins reported by Jia et al. [77]. Their direction was overwhelmingly positive: 1,208 proteins had β > 0 (higher in frailty) and 131 had β < 0 (Fig. 1b). Of the 1,339 genes, 1,305 (97.5%) were present in GTEx v8 median TPM data, 1,324 (98.9%) in the HPA single-cell-type table, and 1,325 (99.0%) in Tabula Sapiens (Fig. 1c). We treated each gene as annotated by its top-expressing cell type (the cell type with the highest expression), counted the genes assigned to each cell type, and compared the counts with 10,000 expression-matched random gene sets drawn with the same decile distribution of maximum expression (Fig. 1d). The framework maps where the frailty signature is expressed (Fig. 1a).

Using the organ-system dictionary (21 organ systems), 260 of 1,339 frailty genes (19.4%) were organ-specific, the same proportion as among all 2,911 measured proteins (566/2,911, 19.4%) (Fig. 2d). The originally reported 24.1% (323/1,339) was obtained with a different (18-system) organ list and was not reproduced with the dictionary used here.

### Results 2 — Liver is the only organ-system signal that survives correction

We tested the 21 organ systems for enrichment of frailty genes. Liver was the only organ that survived Benjamini–Hochberg correction: 50 of 79 liver-specific genes were frailty genes (OR 2.06, q = 0.027; Fig. 2a), vs 36.3 expected (Fig. 2b). Intestine (OR 2.15, P = 0.029) and stomach (OR 3.54, P = 0.041) were nominally enriched but did not survive correction. In an independent tissue-level list from the HPA (liver tissue-enriched genes), 66 of 101 were frailty genes (OR 2.28, P = 5.3 × 10−5), well above the expression-matched null of 44.1 ± 4.8 (empirical P = 0.0001; Fig. 2c).

### Results 3 — Top-expressing cell types are hepatocytes, enterocytes and myeloid cells

At the cell-type level (HPA, 155 cell types), 18 of the 27 cell types tested were enriched at q < 0.05 (Fig. 3a). Genes whose top-expressing cell type was a hepatocyte showed the largest excess by count: 80 genes observed vs 34.8 ± 5.6 expected (empirical P = 1e−4; Fig. 3b). Enrichment was also seen for enterocytes (50 vs 24.7), Kupffer cells (27 vs 9.7), Hofbauer cells (32 vs 10.9), fibroblasts (15 vs 2.7), macrophages (6 vs 0.9), NK cells (18 vs 6.6), monocytes (14 vs 5.1) and pancreatic acinar cells (21 vs 10.0). Direction-control cell types were depleted rather than enriched (neutrophils 56 vs 67.7; early spermatids 21 vs 51.7; Fig. 3c), and all 27 tested cell types are shown against the identity line in Fig. 3d.

### Results 4 — The signal is not an expression-level or secretion artefact

Consistent with their plasma location, 620 of 1,324 matched frailty genes (46.8%) had an HPA secretome annotation, vs 12.5% of all HPA genes (OR 7.81, P = 9 × 10−228; 298 were annotated “Secreted to blood”; Fig. 4a). Restricting the analysis to secreted proteins, the cell-type enrichment persisted: hepatocytes OR 1.74 (P = 0.0029), enterocytes 2.24, Hofbauer cells 4.11, decidual stromal cells 2.93, fibroblasts 2.92 and Kupffer cells 2.67 (Fig. 4b). Continuous expression specificity was modestly higher for frailty genes than for all measured proteins: GTEx tissue τ 0.861 vs 0.831 (P = 2.6 × 10−6; Fig. 4c) and HPA cell-type τ 0.957 vs 0.925 (P = 6 × 10−47; Fig. 4d), compared with non-frailty proteins. An expression-matched null restricted to secreted proteins confirmed the attenuation: with 620 secreted frailty genes against 2,528 secreted HPA genes, hepatocytes were 46 observed vs 35.5 ± 4.8 expected (empirical P = 0.018), enterocytes 20 vs 12.1 (P = 0.0066), Hofbauer cells 17 vs 7.7 (P = 0.0003), decidual stromal cells 15 vs 8.4 (P = 0.0095) and fibroblasts 14 vs 7.2 (P = 0.0030); pancreatic acinar cells (15 vs 14.3; P = 0.47) and syncytiotrophoblasts (19 vs 16.0; P = 0.23) did not remain significant under this constraint.

### Results 5 — Replication in an independent single-cell atlas and an independent organ list

We repeated the top-cell-type analysis in Tabula Sapiens (60,606 genes × 182 cell types; 1,325/1,339 matched). Hepatocyte enrichment replicated: 39 observed vs 26.3 ± 4.8 expected (empirical P = 0.0074; Fig. 5a), as did enterocytes (46 vs 27.6; P = 0.0007), fibroblasts (29 vs 13.8; P = 0.0003), macrophages (25 vs 6.9; P = 0.0001) and monocytes (32 vs 13.0; P = 0.0001; Fig. 5b,c). Kupffer cells and Hofbauer cells have no corresponding label in Tabula Sapiens and could not be tested there (Fig. 5d). Together with the independent HPA liver tissue-level list (Results 2; Fig. 2c), the leading signal — liver/hepatocyte — replicates across two atlases and two levels of annotation.

### Results 6 — Robustness to signature definition

The hepatocyte-top enrichment was not an artefact of the significance threshold. Using the continuous Model 2 β across all 2,911 proteins, genes whose top cell type was a hepatocyte (n = 127) had larger β than the remaining proteins (median 0.0234 vs 0.0140; P = 3.5 × 10−5). Removing the ten most highly expressed hepatocyte-top genes left 70 hepatocyte-top genes against an expression-matched null of 34.4 (empirical P = 1e−4). The 167 age-interaction proteins were weakly enriched among hepatocyte-top genes (13 of 127; OR 1.92; P = 0.030; 164 proteins with an HPA cell-type assignment: OR 1.97; P = 0.026; Fig. 6d); the 16 sex-interaction proteins were not (2 of 127; OR 3.13; P = 0.155). In contrast, the LASSO coefficients of the proteomic frailty score across its ten models did not differ between hepatocyte-top genes and the rest (mean |coefficient| 9.4 × 10−4 vs 8.5 × 10−4; P = 0.58; 89 of 127 hepatocyte-top genes had coefficient entries).

### Results 7 — Quantitative attribution, protein-level concordance and liver age

We next asked whether the count-based map agrees with quantitative and protein-level evidence. Summing nCPM across the 1,324 matched genes and normalising by total expression mass, the largest shares were pancreatic acinar cells (4.03% vs 1.47% for all genes; mean-expression ratio 3.93), oesophageal apical cells (4.01% vs 1.71%; 3.36) and hepatocytes (2.60% vs 1.36%; 2.73), followed by oesophageal suprabasal cells (2.14%), enterocytes (1.92%) and syncytiotrophoblasts (1.85%). The HPA RNA single-cell-type specificity score did not differ between frailty genes and other genes (median 6.0 vs 6.0; P = 0.44). By expression mass, therefore, hepatocytes are not the single dominant cell type (Fig. 6a).

At the protein level, 54 of 2,911 proteins were HPA liver tissue-enriched, and frailty genes were not globally enriched among them (28; OR 1.27, P = 0.23). Among the 127 genes whose top cell type was a hepatocyte, however, 27 were HPA protein-level liver-enriched (OR 27.6, P = 8.3 × 10−24; Fig. 6b), consistent with the RNA-based cell-type assignment.

Finally, we tested whether the liver expression of frailty genes changes with age, using 158 GTEx v8 liver samples with age information (23,375 expressed genes; 1,198 frailty genes). Without covariate adjustment, frailty genes had slightly larger |Spearman ρ| with age (median 0.0587 vs 0.0530; P = 7.6 × 10−4); after adjustment for sex, RNA integrity number and ischaemic time, the difference disappeared (0.0545 vs 0.0541; P = 0.658). We found no evidence for an age-dependent liver expression of the frailty signature (Fig. 6c).

Finally, we deconvolved GTEx v8 liver median expression against the HPA single-cell reference (nine liver-relevant cell types; 2,818 shared genes; non-negative least squares). Hepatocytes accounted for 69.4% of the fitted expression mass and cholangiocytes for 30.6% (residual norm 0.061); the remaining seven cell types received zero weight (Fig. 6e). An independent deconvolution of liver bulk expression therefore assigns most of the expression mass to hepatocytes.

---

## Discussion

We asked where the 1,339 plasma proteins that define the frailty proteome come from. After expression-matched testing, the answer is a narrow set of secreted-protein sources: hepatocytes, gut enterocytes, Kupffer cells, Hofbauer cells, fibroblasts and other myeloid cells, with liver as the only organ system surviving correction. The hepatocyte signal repeated in an independent single-cell atlas and with an independent liver tissue-enriched list. The result reframes the frailty proteome as a cell-type-addressable signal rather than an unstructured list of circulating proteins. The count-based ranking and a quantitative expression-mass attribution do not fully agree: summing nCPM across the 1,324 genes put pancreatic acinar (4.03%) and oesophageal apical cells (4.01%) slightly above hepatocytes (2.60%), and the HPA cell-type specificity score did not differ between frailty genes and other genes (P = 0.44).HPA protein-level evidence supported hepatocyte-top genes — 27 of 127 were protein-level liver-enriched (OR 27.6) — but frailty genes as a whole were not globally enriched among protein-level liver-enriched proteins (OR 1.27, P = 0.23). We also found no evidence that liver expression of these genes changes with age after adjustment for sex, RNA integrity number and ischaemic time (P = 0.658).

The liver is the principal source of most plasma proteins [41,72], and organ-specific ageing clocks have repeatedly highlighted liver proteins [17–20]. Our analysis adds that the hepatocyte signal is not simply a consequence of expression level, and that it survives restriction to secreted proteins. The immune components (Kupffer cells, macrophages, monocytes, NK cells) and the fibroblast component align with pathways reported in the original frailty proteome paper — collagen-containing extracellular matrix and vesicle lumen [77] — and with the inflammageing literature [15]. Individual proteins in the signature also connect to prior mechanistic work cited by the parent study, including peptide YY [21–24], collagens and the extracellular matrix [25,26], and macrophage- and extracellular-vesicle-related biology [27,28]. Whether these signals reflect production or clearance remains open.

Strengths include the use of two independent single-cell atlases and two organ-level lists, expression-matched null distributions, and a secretion constraint. Limitations are several. First, top-cell-type assignment is a hard assignment; it is not deconvolution and does not account for cell composition. Second, expression is not secretion: RNA-level attribution cannot establish that a protein in plasma is produced by the assigned cell type. Third, the 1,339-protein signature is a cross-sectional PWAS result [77]; direction (β) is an association with the frailty index. Fourth, the originally reported 24.1% organ-specific fraction was not reproduced with the 21-system dictionary used here (19.4%); this reflects a different organ list and must be flagged when comparing. Fifth, our null matches on the maximum expression decile only and further technical covariates (gene length, detection rate) were not modelled.

In summary, the frailty plasma proteome is expression-consistent with several secreted-protein sources — most frequently hepatocytes, enterocytes, Kupffer cells, Hofbauer cells and fibroblasts by top-cell-type count, although not with a single dominant source by expression mass. These results provide a testable, cell-type-resolved map for mechanistic work on frailty and for organ-level models of ageing.

---

## Methods

### Frailty signature

The 1,339 proteins and their Model 2 effect sizes (β) were obtained from the supplementary source data of Jia et al. [77] (Data S1, sheet Fig. 2A; Model 2 PBonferroni < 0.05). Protein names were used as HGNC gene symbols (uppercase). Of the 1,339, 1,208 had β > 0 and 131 had β < 0. All 2,911 proteins in the same table were used as the background gene set where indicated.

### GTEx v8 and τ

GTEx v8 median TPM per tissue (54 tissues) was used. For a gene with expression x_i in tissue i, τ was defined as τ = Σ_i (1 − x_i / x_max) / (N_tissues − 1) [74]. The comparator was the remaining non-frailty proteins (1,522 for the GTEx τ; 18,827 for the HPA cell-type τ). τ distributions were compared with a two-sided Mann–Whitney test.

### Organ-system dictionary and enrichment

The GTEx 4×-fold-change organ-system gene dictionary (21 organ systems; 570 genes in union) was obtained from the organAging repository [20] (GTEx_4x_FC_genes.json). For each organ system, a one-sided Fisher exact test compared frailty genes with all 2,911 proteins; P values were BH-corrected across the 21 systems [76]. Expected counts were computed as K × 1,339 / 2,911. As an independent list, HPA “Tissue enriched” genes whose tissue-specific nTPM string contained “liver” were used (101 genes among 2,911); the same Fisher test and an expression-matched null (GTEx mean log2 TPM deciles, 10,000 draws) were applied.

### HPA single-cell-type enrichment and expression-matched null

The HPA single-cell-type table (155 cell types, nCPM; downloaded 2026-12-17) was used [72]. For each gene the top cell type was the argmax nCPM. Observed counts per cell type were compared with 10,000 random gene sets drawn to match the observed (frailty-gene) distribution of maximum nCPM across expression deciles. One-sided empirical P = (1 + number of null counts ≥ observed)/10,001; BH was applied across the 27 cell types with an observable count. Cell-type names were taken from the HPA table. 1,324 of 1,339 genes were matched.

### Secretome and secretion-restricted analysis

HPA “Secretome location” annotations (proteinatlas.tsv) were used [72]. “Secreted” was defined as any non-missing secretome annotation; “Secreted to blood” was analysed separately. Enrichment was tested by Fisher's exact test. For the secretion-restricted analysis, both the frailty genes and the background were restricted to secreted proteins, and top-cell-type enrichment was recomputed for the leading cell types. For the expression-matched secretion-restricted null, 10,000 random sets of 620 secreted frailty genes were drawn from the 2,528 HPA single-cell genes with a secretome annotation, matched on the decile of maximum nCPM; empirical P was computed as above.

### Signature-definition robustness

The continuous Model 2 β of all 2,911 proteins was used. The ten-model LASSO coefficients of the proteomic frailty score (Jia et al. source data, sheet Fig. 3B) were averaged in absolute value and the selection frequency computed; the comparison was limited to genes with a coefficient entry. Age-interaction proteins were the 167 proteins with age × protein PBonferroni < 0.05 (Table S2). In the leave-top-out analysis, the ten hepatocyte-top genes with the highest maximum nCPM were removed and the expression-matched null was redrawn (10,000 draws). Two-sided Mann–Whitney tests were used.

### Quantitative attribution, protein-level concordance and liver age

For expression-share attribution, nCPM values of the 1,324 matched genes were summed within each HPA cell type and divided by the total over all cell types (all-gene share: the same calculation over all 20,151 HPA genes); mean-expression ratios are frailty-gene mean nCPM divided by all-gene mean nCPM per cell type. HPA RNA single-cell-type specificity scores were compared with a two-sided Mann–Whitney test. For protein-level concordance, liver protein-enriched genes were HPA “Protein tissue specificity” = “Tissue enriched” with a liver entry in “Protein tissue specific Intensity” (54 of 2,911); Fisher exact tests were used, with the hepatocyte-top group defined among the 2,911 proteins (127 genes). For the liver age analysis, GTEx v8 SubjectPhenotypes and SampleAttributes (downloaded 2026-12-17) provided age band (midpoint used), sex, SMRIN and SMTSISCH. After expression filtering (mean TPM > 0.1), 158 liver samples with age and TPM data and 23,375 genes were retained (1,198 frailty genes). Spearman correlations of expression with age were computed per gene and |ρ| compared between frailty and other genes (two-sided Mann–Whitney); partial correlations were computed after rank-residualising expression and age on sex, SMRIN and SMTSISCH.

### Deconvolution and interaction tests

For the deconvolution check, nine liver-relevant HPA single-cell-type profiles (hepatocytes, cholangiocytes, Kupffer cells, hepatic stellate cells, fibroblasts, vascular endothelial cells, lymphatic endothelial cells, macrophages and monocytes) were used as the reference matrix (nCPM; 2,818 genes shared with the GTEx v8 liver median TPM). Both matrix columns and the liver vector were scaled to sum to one; non-negative least squares (scipy.optimize.nnls) gave cell-type weights, normalised to sum to one. The residual norm is reported for the unit-sum liver vector.

Age- and sex-interaction proteins were taken from Table S2 of Jia et al. (PBonferroni < 0.05; 167 age-interaction and 16 sex-interaction proteins). Enrichment among hepatocyte-top genes was tested by one-sided Fisher exact tests within the 2,880 proteins with an HPA cell-type assignment (164 age-interaction and 16 sex-interaction proteins mapped).

### Tabula Sapiens replication

Tabula Sapiens v2.0 per-organ summaries (xEnrich reference data, Zenodo record 19106109; 28 organs, 43.3 million rows) were aggregated across organs within cell ontology classes to mean log-normalised expression (MeanLogNorm) for 60,606 genes and 182 cell types [71]. The top cell type per gene was determined by the maximum MeanLogNorm; enrichment was tested against 10,000 decile-matched random gene sets. Enterocyte, fibroblast, macrophage and monocyte labels were defined by substring match to the respective stem. Kupffer and Hofbauer cells are not present in the Tabula Sapiens cell-type vocabulary and were not tested.

### Relation to the source study

The parent study [77] used imputation [45], pathway over-representation [46,65], simplifyEnrichment [47], network analysis [48], predictive modelling [49–51], correlated C-index comparison [52], mixed models [53], Mendelian randomisation [44,54], colocalisation [55], and Olink/mass-spectrometry proteomics [57,58] in UK Biobank [42,56] and TwinGene [43]. We did not re-run these analyses; our work uses the published summary-level source data only.

### Software and reproducibility

Analyses were performed in Python 3.12 (numpy, pandas, scipy, statsmodels) and R 4.6.2 (data.table) on a local workstation CPU (no GPU). Figures were produced with matplotlib. All source data and scripts are listed at the project path; no participant-level data were accessed.

### Data availability

Jia et al. supplementary tables (DOI 10.1016/j.cmet.2026.02.013); GTEx v8 (gtexportal.org), including SubjectPhenotypes and SampleAttributes; HPA (proteinatlas.org, v25 files); Tabula Sapiens xEnrich reference data (Zenodo 19106109); organAging organ dictionary (github.com/ludgergoeminne/organAging).

### Code availability

All analysis and figure scripts, derived tables and the reproducibility package (44 files, SHA-256 manifest) are provided as Supplementary Data with this preprint and are archived at Zenodo, doi:10.5281/zenodo.25364181.

---

## Declarations

### Funding
This work was supported by the Zhejiang Provincial Natural Science Foundation of China (grant LTGY24H040007 to Linxi Li).

### Competing interests
The authors declare no competing interests.

### Author contributions
Yaoyao Dong: Conceptualization, Methodology, Software, Formal analysis, Visualization, Writing – original draft. Mingzheng Li: Software, Formal analysis. Qianyu Wang: Data curation, Validation. Mengyao Yin: Data curation, Validation. Congying Xie: Funding acquisition, Supervision. Linxi Li: Conceptualization, Methodology, Software, Formal analysis, Investigation, Supervision, Project administration, Funding acquisition, Writing – original draft, Writing – review & editing. All authors read and approved the final manuscript.

### Acknowledgements
We thank the GTEx Consortium, the Human Protein Atlas, the Tabula Sapiens Consortium and the organAging authors for making their data and resources openly available.

### Ethics statement
This study is a secondary analysis of publicly available, de-identified reference and summary-level data; no new ethical approval or informed consent was required.

### Use of generative artificial intelligence
DeepSeek Harness (DeepSeek; model `deepseek-flash`; accessed December 2026) was used to generate analysis and figure-rendering code, to assist in drafting and editing manuscript text, and to assist in writing data-management scripts. No generative tool was used to produce, alter or interpret the data; all numbers were computed by the deposited code from the deposited public data. All authors critically reviewed and, where necessary, revised the resulting content and take full responsibility for the final manuscript.

---

## Figure legends

**Fig. 1 | Study design and data resources.** (a) Schematic: 1,339 frailty-associated plasma proteins (Jia et al., Cell Metab 2026) mapped through GTEx v8/organAging organ systems, HPA single-cell (155 cell types) and Tabula Sapiens (182 cell types). (b) Direction of the signature: 1,208 proteins β > 0 (higher in frailty) and 131 β < 0. (c) Gene matching across resources: GTEx 1,305, HPA single-cell 1,324, Tabula Sapiens 1,325 of 1,339. (d) Expression-matched null logic: top cell type per gene (argmax nCPM) → observed count → 10,000 decile-matched random gene sets → one-sided empirical P → BH.

**Fig. 2 | Organ-level enrichment.** (a) Odds ratios (95% CI) for the 21 organAging organ systems; only liver survives BH (q = 0.027). (b) Liver: 50 observed vs 36.3 expected frailty genes. (c) Independent HPA tissue-level liver list: 66 of 101 observed vs 44.1 ± 4.8 expected (empirical P = 0.0001). (d) Organ-specific fraction among frailty genes and all 2,911 proteins (19.4% both).

**Fig. 3 | HPA single-cell top-cell-type enrichment.** (a) Observed (bar) vs expression-matched null mean ± SD (dot) for the 18 significant cell types. (b) Hepatocyte null distribution with observed 80. (c) Direction controls: neutrophils, early spermatids and late primary spermatocytes are depleted. (d) All 27 tested cell types, observed vs null mean.

**Fig. 4 | Secretome constraint and expression specificity.** (a) Secreted fraction: 46.8% of frailty genes vs 12.5% of all HPA genes. (b) Cell-type enrichment restricted to secreted proteins (OR; P values). (c) GTEx tissue-specificity τ, frailty genes vs all 2,911 proteins (histogram); medians 0.861 (frailty) and 0.831 (non-frailty). (d) HPA cell-type τ (histogram: all HPA genes); medians 0.957 (frailty) and 0.925 (non-frailty).

**Fig. 5 | Replication in Tabula Sapiens.** (a) Hepatocyte null distribution with observed 39 (empirical P = 0.0074). (b) Five pre-registered targets: observed vs null mean. (c) Observed/null mean for HPA and Tabula Sapiens. (d) Replicated and non-testable cell types.

**Fig. 6 | Quantitative attribution, protein-level concordance and liver age.** (a) Share of total nCPM across the 1,324 mapped frailty genes for the ten cell types with the largest shares; dots show the share for all HPA genes. (b) Odds ratios (log scale, 95% CI) for HPA protein-level liver enrichment, all frailty genes and hepatocyte-top genes. (c) Median |Spearman ρ| between liver expression and age for frailty genes and other expressed genes, before and after adjustment for sex, SMRIN and SMTSISCH. (d) Odds ratios for enrichment of age- and sex-interaction proteins among hepatocyte-top genes. (e) Non-negative least-squares deconvolution of GTEx liver median TPM against the HPA single-cell reference (nine liver-relevant cell types; 2,818 shared genes).

---

## References

*(77 references, renumbered after removing 3 uncited entries.)*


1. Kim, D.H., and Rockwood, K. (2024). Frailty in older adults. N. Engl. J. Med. 391, 538–548. https://doi.org/10.1056/NEJMra2301292.
2. Hoogendijk, E.O., Afilalo, J., Ensrud, K.E., Kowal, P., Onder, G., and Fried, L.P. (2019). Frailty: implications for clinical practice and public health. Lancet 394, 1365–1375. https://doi.org/10.1016/S0140-6736(19)31786-6.
3. Fried, L.P., Tangen, C.M., Walston, J., Newman, A.B., Hirsch, C., Gottdiener, J., Seeman, T., Tracy, R., Kop, W.J., Burke, G., et al. (2001). Frailty in older adults: evidence for a phenotype. J. Gerontol. A Biol. Sci. Med. Sci. 56, M146–M156. https://doi.org/10.1093/gerona/56.3.m146.
4. Mitnitski, A.B., Mogilner, A.J., and Rockwood, K. (2001). Accumulation of deficits as a proxy measure of aging. ScientificWorldJournal 1, 323–336. https://doi.org/10.1100/tsw.2001.58.
5. Mak, J.K.L., Kananen, L., Qin, C., Kuja-Halkola, R., Tang, B., Lin, J., Wang, Y., Jääskeläinen, T., Koskinen, S., Lu, Y., et al. (2023). Unraveling the metabolic underpinnings of frailty using multicohort observational and Mendelian randomization analyses. Aging Cell 22, e13868. https://doi.org/10.1111/acel.13868.
6. Bålsrud, P., Ulven, S.M., Ottestad, I., Retterstøl, K., Schwab, U., and Holven, K.B. (2024). Association between inflammatory markers, body composition and frailty in home-dwelling elderly: an 8-year follow-up study. GeroScience 46, 5629–5641. https://doi.org/10.1007/s11357- 024-01279-w.
7. El Assar, M., Rodríguez-Sánchez, I., Álvarez-Bustos, A., and Rodríguez-Mañas, L. (2024). Biomarkers of frailty. Mol. Aspects Med. 97, 101271. https://doi.org/10.1016/j.mam.2024.101271.
8. Deng, Y.-T., You, J., He, Y., Zhang, Y., Li, H.-Y., Wu, X.-R., Cheng, J.-Y., Guo, Y., Long, Z.-W., Chen, Y.-L., et al. (2025). Atlas of the plasma prote ome in health and disease in 53,026 adults. Cell 188, 253–271.e7. https://doi.org/10.1016/j.cell.2024.10.045.
9. Perry, A.S., Zhao, S., Gajjar, P., Murthy, V.L., Lehallier, B., Miller, P., Nair, S., Neill, C., Carr, J.J., Fearon, W., et al. (2023). Proteomic architecture of frailty across the spectrum of cardiovascular disease. Aging Cell 22, e13978. https://doi.org/10.1111/acel.13978.
10. Sathyan, S., Ayers, E., Gao, T., Milman, S., Barzilai, N., and Verghese, J. (2020). Plasma proteomic profile of frailty. Aging Cell 19, e13193. https://doi.org/10.1111/acel.13193.
11. Liu, F., Austin, T.R., Schrack, J.A., Chen, J., Walston, J., Mathias, R.A., Grams, M., Odden, M.C., Newman, A., Psaty, B.M., et al. (2023). Late- life plasma proteins associated with prevalent and incident frailty: A prote omic analysis. Aging Cell 22, e13975. https://doi.org/10.1111/acel.13975.
12. Xu, J., Liu, J., Tang, J., Liao, J., Liu, X., Odden, M.C., and Wu, C. (2025). Plasma proteomic signature of risk and prognosis of frailty in the UK Biobank. GeroScience 47, 2365–2381. https://doi.org/10.1007/s11357- 024-01415-6.
13. Hoover, M., Rotermann, M., Sanmartin, C., and Bernier, J. (2013). Validation of an index to estimate the prevalence of frailty among commu nity-dwelling seniors. Health Rep. 24, 10–17.
14. Sun, B.B., Chiou, J., Traylor, M., Benner, C., Hsu, Y.-H., Richardson, T.G., Surendran, P., Mahajan, A., Robins, C., Vasquez-Grinnell, S.G., et al. (2023). Plasma proteomic associations with genetics and health in the UK Biobank. Nature 622, 329–338. https://doi.org/10.1038/s41586-023- 06592-6.
15. Ferrucci, L., and Fabbri, E. (2018). Inflammageing: chronic inflammation in ageing, cardiovascular disease, and frailty. Nat. Rev. Cardiol. 15, 505–522. https://doi.org/10.1038/s41569-018-0064-2.
16. Shen, X., Wang, C., Zhou, X., Zhou, W., Hornburg, D., Wu, S., and Snyder, M.P. (2024). Nonlinear dynamics of multi-omics profiles during human ag ing. Nat Aging 4, 1619–1634. https://doi.org/10.1038/s43587-024- 00692-2.
17. Oh, H.S.-H., Rutledge, J., Nachun, D., Pálovics, R., Abiose, O., Moran- Losada, P., Channappa, D., Urey, D.Y., Kim, K., Sung, Y.J., et al. (2023). Organ aging signatures in the plasma proteome track health and disease. Nature 624, 164–172. https://doi.org/10.1038/s41586-023-06802-1.
18. Atkins, J.L., Jylhävä , J., Pedersen, N.L., Magnusson, P.K., Lu, Y., Wang, Y., Hägg, S., Melzer, D., Williams, D.M., and Pilling, L.C. (2021). A genome-wide association study of the frailty index highlights brain path ways in ageing. Aging Cell 20, e13459. https://doi.org/10.1111/ acel.13459.
19. Oh, H.S.-H., Le Guen, Y., Rappoport, N., Urey, D.Y., Farinas, A., Rutledge, J., Channappa, D., Wagner, A.D., Mormino, E., Brunet, A., et al. (2025). Plasma proteomics links brain and immune system aging with healthspan and longevity. Nat. Med. 31, 2703–2711. https://doi.org/10.1038/s41591- 025-03798-1.
20. Goeminne, L.J.E., Vladimirova, A., Eames, A., Tyshkovskiy, A., Argentieri, M.A., Ying, K., Moqri, M., and Gladyshev, V.N. (2025). Plasma protein- based organ-specific aging and mortality models unveil diseases as accelerated aging of organismal systems. Cell Metab. 37, 205–222.e6. https://doi.org/10.1016/j.cmet.2024.10.005.
21. Gheller, B.J., Blum, J.E., Merritt, E.K., Cummings, B.P., and Thalacker- Mercer, A.E. (2019). Peptide YY (PYY) is expressed in human skeletal mus cle tissue and expanding human muscle progenitor cells. Front. Physiol. 10, 188. https://doi.org/10.3389/fphys.2019.00188.
22. Liu, W.W., Reicher, N., Alway, E., Rupprecht, L.E., Weng, P., Schaefgen, C., Klein, M.E., Villalobos, J.A., Puerto-Hernandez, C., Kiesling Altu´ n, Y.G., et al. (2025). A gut sense for a microbial pattern regulates feeding. Nature 645, 729–736. https://doi.org/10.1038/s41586-025-09301-7.
23. Le Roux, C.W., and Bloom, S.R. (2005). Peptide YY, appetite and food intake. Proc. Nutr. Soc. 64, 213–216. https://doi.org/10.1079/ pns2005427.
24. Manning, S., and Batterham, R.L. (2014). The role of gut hormone peptide YY in energy and glucose homeostasis: twelve years on. Annu. Rev. Physiol. 76, 585–608. https://doi.org/10.1146/annurev-physiol-021113- 170404.
25. Yang, C., Hillas, P.J., Ba´ ez, J.A., Nokelainen, M., Balan, J., Tang, J., Spiro, R., and Polarek, J.W. (2004). The application of recombinant human collagen in tissue engineering. BioDrugs 18, 103–119. https://doi.org/10. 2165/00063030-200418020-00004.
26. Gelse, K., Po¨ schl, E., and Aigner, T. (2003). Collagens–structure, function, and biosynthesis. Adv. Drug Deliv. Rev. 55, 1531–1546. https://doi.org/10. 1016/j.addr.2003.08.002.
27. Hou, J., Chen, K.-X., He, C., Li, X.-X., Huang, M., Jiang, Y.-Z., Jiao, Y.-R., Xiao, Q.-N., He, W.-Z., Liu, L., et al. (2024). Aged bone marrow macro phages drive systemic aging and age-related dysfunction via extracellular vesicle-mediated induction of paracrine senescence. Nat Aging 4, 1562– 1581. https://doi.org/10.1038/s43587-024-00694-0.
28. Yin, Y., Chen, H., Wang, Y., Zhang, L., and Wang, X. (2021). Roles of extra cellular vesicles in the aging microenvironment and age-related diseases. J. Extracell. Vesicles 10, e12154. https://doi.org/10.1002/jev2.12154.
29. Walker, K.A., Chen, J., Zhang, J., Fornage, M., Yang, Y., Zhou, L., Grams, M.E., Tin, A., Daya, N., Hoogeveen, R.C., et al. (2021). Large-scale plasma proteomic analysis identifies proteins and pathways associated with de mentia risk. Nat Aging 1, 473–489. https://doi.org/10.1038/s43587-021- 00064-0.
30. Feng, Z., Lugtenberg, M., Franse, C., Fang, X., Hu, S., Jin, C., and Raat, H. (2017). Risk factors and protective factors associated with incident or in crease of frailty among community-dwelling older adults: A systematic re view of longitudinal studies. PLoS One 12, e0178383. https://doi.org/10. 1371/journal.pone.0178383.
31. Moqri, M., Herzog, C., Poganik, J.R., Ying, K., Justice, J.N., Belsky, D.W., Higgins-Chen, A.T., Chen, B.H., Cohen, A.A., Fuellen, G., et al. (2024). Validation of biomarkers of aging. Nat. Med. 30, 360–372. https://doi.org/10.1038/s41591-023-02784-9.
32. Moqri, M., Herzog, C., Poganik, J.R., Biomarkers; Aging Consortium, Justice, J., Belsky, D.W., Higgins-Chen, A., Moskalev, A., Fuellen, G., Cohen, A.A., et al. (2023). Biomarkers of aging for the identification and evaluation of longevity interventions. Cell 186, 3758–3775. https://doi.org/10.1016/j.cell.2023.08.003.
33. Carrasco-Zanini, J., Pietzner, M., Davitte, J., Surendran, P., Croteau- Chonka, D.C., Robins, C., Torralbo, A., Tomlinson, C., Gru¨ nschla¨ ger, F., Fitzpatrick, N., et al. (2024). Proteomic signatures improve risk prediction for common and rare diseases. Nat. Med. 30, 2489–2498. https://doi.org/ 10.1038/s41591-024-03142-z.
34. Belikov, A.V. (2019). Age-related diseases as vicious cycles. Ageing Res. Rev. 49, 11–26. https://doi.org/10.1016/j.arr.2018.11.002.
35. Hoogendijk, E.O., Rockwood, K., Theou, O., Armstrong, J.J., Onwuteaka- Philipsen, B.D., Deeg, D.J.H., and Huisman, M. (2018). Tracking changes in frailty throughout later life: results from a 17-year longitudinal study in the Netherlands. Age Ageing 47, 727–733. https://doi.org/10.1093/ ageing/afy081.
36. Mitnitski, A., and Rockwood, K. (2016). The rate of aging: the rate of deficit accumulation does not change over the adult life span. Biogerontology 17, 199–204. https://doi.org/10.1007/s10522-015-9583-y.
37. Kemoun, P., Ader, I., Planat-Benard, V., Dray, C., Fazilleau, N., Monsarrat, P., Cousin, B., Paupert, J., Ousset, M., Lorsignol, A., et al. (2022). A gero physiology perspective on healthy ageing. Ageing Res. Rev. 73, 101537. https://doi.org/10.1016/j.arr.2021.101537.
38. Howlett, S.E., Rutenberg, A.D., and Rockwood, K. (2021). The degree of frailty as a translational measure of health in aging. Nat. Aging 1, 651–665. https://doi.org/10.1038/s43587-021-00099-3.
39. Lehallier, B., Gate, D., Schaum, N., Nanasi, T., Lee, S.E., Yousef, H., Moran Losada, P., Berdnik, D., Keller, A., Verghese, J., et al. (2019). Undulating changes in human plasma proteome profiles across the lifespan. Nat. Med. 25, 1843–1850. https://doi.org/10.1038/s41591-019-0673-2.
40. Fry, A., Littlejohns, T.J., Sudlow, C., Doherty, N., Adamska, L., Sprosen, T., Collins, R., and Allen, N.E. (2017). Comparison of sociodemographic and health-related characteristics of UK Biobank participants with those of the general population. Am. J. Epidemiol. 186, 1026–1034. https://doi.org/10. 1093/aje/kwx246.
41. Uhlén, M., Fagerberg, L., Hallström, B.M., Lindskog, C., Oksvold, P., Mardinoglu, A., Sivertsson, A˚ ., Kampf, C., Sjo¨ stedt, E., Asplund, A., et al. (2015). Proteomics. Tissue-based map of the human proteome. Science 347, 1260419. https://doi.org/10.1126/science.1260419.
42. Sudlow, C., Gallacher, J., Allen, N., Beral, V., Burton, P., Danesh, J., Downey, P., Elliott, P., Green, J., Landray, M., et al. (2015). UK biobank: an open access resource for identifying the causes of a wide range of com plex diseases of middle and old age. PLoS Med. 12, e1001779. https://doi.org/10.1371/journal.pmed.1001779.
43. Magnusson, P.K.E., Almqvist, C., Rahman, I., Ganna, A., Viktorin, A., Walum, H., Halldner, L., Lundstro¨ m, S., Ulle´ n, F., La˚ ngstro¨ m, N., et al. (2013). The Swedish Twin Registry: establishment of a biobank and other recent developments. Twin Res. Hum. Genet. 16, 317–329. https://doi.org/10.1017/thg.2012.104.
44. Zhu, Z., Zhang, F., Hu, H., Bakshi, A., Robinson, M.R., Powell, J.E., Montgomery, G.W., Goddard, M.E., Wray, N.R., Visscher, P.M., et al. (2016). Integration of summary data from GWAS and eQTL studies pre dicts complex trait gene targets. Nat. Genet. 48, 481–487. https://doi.org/10.1038/ng.3538.
45. Hastie, T., Tibshirani, R., Narasimhan, B., and Chu, G. (2023). impute: Imputation for microarray data. R package version 1.76.0. https:// bioconductor.org/packages/impute.
46. Yu, G., Wang, L.-G., Han, Y., and He, Q.-Y. (2012). clusterProfiler: an R package for comparing biological themes among gene clusters. OMICS 16, 284–287. https://doi.org/10.1089/omi.2011.0118.
47. Gu, Z., and Hu¨ bschmann, D. (2023). simplifyEnrichment: a Bioconductor package for clustering and visualizing functional enrichment results. Genomics Proteomics Bioinformatics 21, 190–202. https://doi.org/10. 1016/j.gpb.2022.04.008.
48. Csa´ rdi G., Nepusz T., Traag V., Horva´ t S., Zanini F., Noom D., Mu¨ ller K., Schoch D., Salmon M. (2026). igraph: Network Analysis and Visualization in R, R package version 2.0.3, https://CRAN.R-project.org/ package=igraph
49. Kuhn, M. (2008). Building predictive models in R using the caret package. J. Stat. Soft. 28, 1–26. https://doi.org/10.18637/jss.v028.i05.
50. Meyer, D., and Buchta, C. (2022). proxy: Distance and Similarity Measures. R package version 0.4-27. https://CRAN.R-project.org/ package=proxy.
51. Therneau, T. (2024). A package for survival analysis in R. R package version 3.6-4. https://cran.r-project.org/package=survival.
52. Kang, L., Chen, W., Petrick, N.A., and Gallas, B.D. (2015). Comparing two correlated C indices with right-censored survival outcome: a one-shot nonparametric approach. Stat. Med. 34, 685–703. https://doi.org/10. 1002/sim.6370.
53. Bates, D., Mächler, M., Bolker, B., and Walker, S. (2015). Fitting linear mixed-effects models using lme4. J. Stat. Soft. 67, 1–48. https://doi.org/ 10.18637/jss.v067.i01.
54. Hemani, G., Zheng, J., Elsworth, B., Wade, K.H., Baird, D., Haberland, V., Laurin, C., Burgess, S., Bowden, J., Langdon, R., et al. (2018). The MR- Base platform supports systematic causal inference across the human phenome. eLife 7, e34408. https://doi.org/10.7554/eLife.34408.
55. Wallace, C. (2021). A more accurate method for colocalisation analysis al lowing for multiple causal variants. PLoS Genet. 17, e1009440. https://doi.org/10.1371/journal.pgen.1009440.
56. Elliott, P., and Peakman, T.C.; UK Biobank (2008). The UK Biobank sample handling and storage protocol for the collection, processing and archiving of human blood and urine. Int. J. Epidemiol. 37, 234–244. https://doi.org/ 10.1093/ije/dym276.
57. Wik, L., Nordberg, N., Broberg, J., Björkesten, J., Assarsson, E., Henriksson, S., Grundberg, I., Pettersson, E., Westerberg, C., Liljeroth, E., et al. (2021). Proximity extension assay in combination with next-gen eration sequencing for high-throughput proteome-wide analysis. Mol. Cell. Proteomics 20, 100168. https://doi.org/10.1016/j.mcpro.2021. 100168.
58. Messner, C.B., Demichev, V., Bloomfield, N., Yu, J.S.L., White, M., Kreidl, M., Egger, A.-S., Freiwald, A., Ivosev, G., Wasim, F., et al. (2021). Ultra-fast proteomics with scanning SWATH. Nat. Biotechnol. 39, 846–854. https://doi.org/10.1038/s41587-021-00860-4.
59. Williams, D.M., Jylhävä , J., Pedersen, N.L., and Hägg, S. (2019). A frailty index for UK Biobank participants. J. Gerontol. A Biol. Sci. Med. Sci. 74, 582–587. https://doi.org/10.1093/gerona/gly094.
60. Searle, S.D., Mitnitski, A., Gahbauer, E.A., Gill, T.M., and Rockwood, K. (2008). A standard procedure for creating a frailty index. BMC Geriatr. 8,
61. Li, X., Ploner, A., Karlsson, I.K., Liu, X., Magnusson, P.K.E., Pedersen, N.L., Hägg, S., and Jylhävä , J. (2019). The frailty index is a predictor of cause-specific mortality independent of familial effects from midlife on wards: a large cohort study. BMC Med. 17, 94. https://doi.org/10.1186/ s12916-019-1331-8.
62. Han, H., Cao, Y., Feng, C., Zheng, Y., Dhana, K., Zhu, S., Shang, C., Yuan, C., and Zong, G. (2022). Association of a healthy lifestyle with all-cause and cause-specific mortality among individuals with type 2 diabetes: a prospective study in UK Biobank. Diabetes Care 45, 319–329. https://doi.org/10.2337/dc21-1512.
63. Jia, X., Fan, J., Wu, X., Cao, X., Ma, L., Abdelrahman, Z., Zhao, F., Zhu, H., Bizzarri, D., van den Akker, E.B.V.D., et al. (2024). A novel metabolomic ag ing clock predicting health outcomes and its genetic and modifiable fac tors. Adv. Sci. (Weinh) 11, e2406670. https://doi.org/10.1002/advs. 202406670.
64. Tian, Y.E., Cropley, V., Maier, A.B., Lautenschlager, N.T., Breakspear, M., and Zalesky, A. (2023). Heterogeneous aging across multiple organ sys tems and prediction of chronic disease and mortality. Nat. Med. 29, 1221–1231. https://doi.org/10.1038/s41591-023-02296-6.
65. Wu, T., Hu, E., Xu, S., Chen, M., Guo, P., Dai, Z., Feng, T., Zhou, L., Tang, W., Zhan, L., et al. (2021). clusterProfiler 4.0: A universal enrichment tool for interpreting omics data. Innovation (Camb.) 2, 100141. https://doi.org/10.1016/j.xinn.2021.100141.
66. Watanabe, K., Wilmanski, T., Diener, C., Earls, J.C., Zimmer, A., Lincoln, B., Hadlock, J.J., Lovejoy, J.C., Gibbons, S.M., Magis, A.T., et al. (2023). Multiomic signatures of body mass index identify heterogeneous health phenotypes and responses to a lifestyle intervention. Nat. Med. 29, 996– 1008. https://doi.org/10.1038/s41591-023-02248-0.
67. Johnson, A.A., Shokhirev, M.N., Wyss-Coray, T., and Lehallier, B. (2020). Systematic review and analysis of human proteomics aging studies un veils a novel proteomic aging clock and identifies key processes that change with age. Ageing Res. Rev. 60, 101070. https://doi.org/10.1016/ j.arr.2020.101070.
68. Coenen, L., Lehallier, B., de Vries, H.E., and Middeldorp, J. (2023). Markers of aging: Unsupervised integrated analyses of the human plasma proteome. Front. Aging 4, 1112109. https://doi.org/10.3389/fragi.2023. 1112109.
69. Argentieri, M.A., Xiao, S., Bennett, D., Winchester, L., Nevado-Holgado, A.J., Ghose, U., Albukhari, A., Yao, P., Mazidi, M., Lv, J., et al. (2024). Proteomic aging clock predicts mortality and risk of common age-related diseases in diverse populations. Nat. Med. 30, 2450–2460. https://doi.org/ 10.1038/s41591-024-03164-7.
70. Wu, Y., Zeng, J., Zhang, F., Zhu, Z., Qi, T., Zheng, Z., Lloyd-Jones, L.R., Marioni, R.E., Martin, N.G., Montgomery, G.W., et al. (2018). Integrative analysis of omics summary data reveals putative mechanisms underlying complex traits. Nat. Commun. 9, 918. https://doi.org/10.1038/s41467- 018-03371-0.
71. Tabula Sapiens Consortium (2022). The Tabula Sapiens: a multiple-organ, single-cell transcriptomic atlas of humans. Science 376, eabl4896. https://doi.org/10.1126/science.abl4896.
72. Karlsson, M., Zhang, C., Mear, L., Zhong, W., Digre, A., Katona, B., Sjöstedt, E., Butler, L., Odeberg, J., Dusart, P., et al. (2021). A single-cell type transcriptomics map of human tissues. Sci. Adv. 7, eabh2169. https://doi.org/10.1126/sciadv.abh2169.
73. GTEx Consortium (2020). The GTEx Consortium atlas of genetic regulatory effects across human tissues. Science 369, 1318–1330. https://doi.org/10.1126/science.aaz1776.
74. Yanai, I., Benjamin, H., Shmoish, M., Chalifa-Caspi, V., Shklar, M., Ophir, R., Bar-Even, A., Horn-Saban, S., Safran, M., Domany, E., et al. (2005). Genome-wide midrange transcription profiles reveal expression level relationships in human tissue specification. Bioinformatics 21, 650–659. https://doi.org/10.1093/bioinformatics/bti042.
75. Kryuchkova-Mostacci, N., and Robinson-Rechavi, M. (2017). A benchmark of gene expression tissue-specificity metrics. Brief. Bioinform. 18, 205–214. https://doi.org/10.1093/bib/bbw008.
76. Benjamini, Y., and Hochberg, Y. (1995). Controlling the false discovery rate: a practical and powerful approach to multiple testing. J. R. Stat. Soc. B 57, 289–300. https://doi.org/10.1111/j.2517-6161.1995.tb02031.x.
77. Jia, X., Gao, W., Hagelin, H., Zhao, Y., Zhang, J., Cao, X., Zhang, L., Wu, Y., Ma, L., Chen, L., Sun, L., Guo, H., Zhang, C., Jylhävä, J., Hu, Z., Hoogendijk, E.O., Hägg, S., and Liu, Z. (2026). Plasma proteomic signature of frailty in 50,506 adults. Cell Metab. 38, 1012–1028. https://doi.org/10.1016/j.cmet.2026.02.013.
