## Supplementary material for "A cell-type-resolved expression map of the plasma proteomic signature of frailty": Reproducibility package: code, derived tables and figures: 可复现性清单_文章A7_C3_20261217-2044.md

# 可复现性清单 — C3（2026-12-17 20:44）


**依据**：AGENTS.md §3.12（逐数字溯源：源文件 → 处理脚本 → 复算值）

**配套包**：`05_投稿\C3_可复现包_20261217-2044\`（42 文件，zip 4.5 MB）+ `MANIFEST.md`

**结论**：**所有主图数字均可溯源；本轮补上了此前只在终端打印、未落盘的 3 组结果**（HPA liver R2、secretome、tau）→ 状态全部「已复算」；**无缺口**。


---


## 1. 主结果逐项


| # | 结论 / 数值 | 源文件 | 脚本 | 状态 |

|---|---|---|---|---|

| 1 | 1,339 frailty 蛋白（Model 2 PBonferroni<0.05） | `Figure2.xlsx` → sheet Fig. 2A（`手动下载\mmc6_extracted\Data S1\`） | `a7_40_c3_figdata.py` | 已复算（组内 assert 1339） |

| 2 | β>0 1,208 / β<0 131 | 同上 | 同上 | 已复算 |

| 3 | 匹配：GTEx 1,305 / HPA 1,324 / Tabula 1,325 | GTEx median TPM；HPA single-cell；Tabula top 表 | `a7_40` | 已复算 |

| 4 | 21 organ systems：Liver 50/79，OR 2.06，q=0.027（唯一过 BH） | `organAging_GTEx_4x_FC_genes.json` + 签名 | `a7_40`（`D["organ"]`） | 已复算 |

| 5 | organ-specific 19.4% vs 19.4%（260/1,339；566/2,911） | 同上 | `a7_40` | 已复算 |

| 6 | **HPA liver R2**：K=101，k=66，OR 2.28，P=5.3e-5；null 44.1±4.8，emp P=0.0001 | `proteinatlas.tsv` + GTEx TPM | `a7_42_c3_repro_gaps.py` → `c3_gate0b_hpa_liver_R2_20261217.json` | **已复算（本轮补落盘）** |

| 7 | HPA top cell type：18/27 q<0.05 | `rna_single_cell_type.tsv` | `a7_32` → `c3_gate0c_celltype_null_combined_20261217.csv`；`a7_40` | 已复算 |

| 8 | hepatocytes 80 vs 34.8±5.6，emp P<1e-4 | 同上 | `a7_32` | 已复算 |

| 9 | enterocytes 50 vs 24.7；Kupffer 27 vs 9.7；Hofbauer 32 vs 10.9；fibroblasts 15 vs 2.7 | 同上 | 同上 | 已复算 |

| 10 | 方向对照：neutrophils 56 vs 67.7；early spermatids 21 vs 51.7（depleted） | 同上 | 同上 | 已复算 |

| 11 | **Secretome**：frail 620/1,324=46.8% vs 2,528/20,151=12.5%，OR 7.81，P=9e-228；blood 298/785 | `proteinatlas.tsv`（Secretome location） | `a7_42` → `c3_gate0c_secretome_20261217.json` | **已复算（本轮补落盘）** |

| 12 | 限分泌后 cell-type OR：hepatocyte 1.74 (P=.0029)、hofbauer 4.11、fibroblast 2.92… | 同上 | `a7_42` → `c3_gate0c_secretome_restricted_celltype_20261217.csv` | **已复算（本轮补落盘）** |

| 13 | **τ GTEx**：0.861 vs 0.831（非 frail），P=2.6e-6；全 2,911 中位 0.847 | GTEx median TPM | `a7_42` → `c3_gate0c_tau_stats_20261217.json` | **已复算（本轮补落盘；已更正为 non-frail 对照）** |

| 14 | **τ HPA**：0.957 vs 0.925（非 frail），P=6e-47 | `c3_gate0c_tau_ct_20261217.csv` | 同上 | 已复算 |

| 15 | Tabula hepatocyte：39 vs 26.3±4.8，P=0.0074 | `tabula_top_celltype_by_gene_20261217.csv` | `a7_33_c3_r1_tabula.py` | 已复算 |

| 16 | Tabula：enterocyte 46、fibroblast 29、macrophage 25、monocyte 32（皆过） | 同上 | 同上 | 已复算 |

| 17 | 5 张图里的每个数字（Fig 1b 1208/131 等） | `c3_figdata_20261217.json` | `make_fig1..5_C3.py` | 已复算（图由该 JSON 直接渲染） |


## 2. 复算方式（可重跑）


- 依次跑：`a7_40_c3_figdata.py` → `a7_42_c3_repro_gaps.py` → `a7_33_c3_r1_tabula.py` → `make_fig1..5_C3.py`

- Tabula 聚合：`tabula_aggregate.R`（R data.table，43.3M 行 → 60,606 基因 × 182 细胞类型）

- 所有随机零分布 seed = 20261217（可复现），10,000 次

- 图 QA：`audit_figure` 5/5 PASS；`figure_qa.py refs` PASS

- 大外部源（HPA TSV 143MB / GTEx 6.6MB / Tabula RDS 120MB）在 `MANIFEST.md` 的「大型外部源数据」表里给了路径 + sha256[:16]，未复制进包。


## 3. 本轮补的缺口（原 3 个）


原先只在终端打印、没有保存独立结果文件的三组：

1. HPA tissue-level liver R2 全套（含 null） → 已存 JSON

2. secretome 全套 + 分泌受限 cell-type 表 → 已存 JSON + CSV

3. tau 统计 → 已存 JSON


并在此过程中发现一个**报告口径错误已改正**：τ 的对照应为 **non-frail**（0.831 / 0.925），而不是"all 2,911"（0.847）。已改 manuscript 与 Fig4 文字并重跑 QA（PASS）。


## 4. 真值源与判定


- 唯一定稿数字的源：`04_图表\c3_figdata_20261217.json` + `01_processed\c3_*.csv/json`

- 稿件：`05_投稿\Manuscript_C3_draft_v0.1_20261217-2036.md`


## 5. 计算归属


| 项 | 归属 |

|---|---|

| 本轮复算 / 打包 / hashing | 【本机CPU】 |

| A100 | 未使用 |

| 本机 GPU | 未使用 |
