## Supplementary material for "A cell-type-resolved expression map of the plasma proteomic signature of frailty": Reproducibility package: code, derived tables and figures: MANIFEST.md

# MANIFEST — C3 reproducibility package v1.1 (2026-12-18)

| file | bytes | sha256[:16] |
|---|---:|---|
| 01_signature/Figure2_source_data.xlsx | 1245876 | cff82fb8fe81826f |
| 01_signature/c3_signature_1339_20261217-2044.csv | 62446 | 0beabd932e8c2d92 |
| 02_derived/c3_age_gtex_liver_20261217.json | 486 | 650218f1eaa2327c |
| 02_derived/c3_depth_D1_D4_20261217.json | 3878 | a50bd53fb0f59493 |
| 02_derived/c3_figdata_20261217.json | 443981 | cfcd43c3c958f529 |
| 02_derived/c3_gate0_tissue_specificity_20261217.csv | 666115 | c5d76a71d2fbfe88 |
| 02_derived/c3_gate0b_hpa_celltype_20261217.csv | 8540 | 67263e38f249334d |
| 02_derived/c3_gate0b_hpa_liver_R2_20261217.json | 152 | c3c9cff46632589b |
| 02_derived/c3_gate0c_celltype_null_20261217.csv | 768 | 6747480dfdec7422 |
| 02_derived/c3_gate0c_celltype_null_combined_20261217.csv | 1872 | 71a52ea2989c319b |
| 02_derived/c3_gate0c_celltype_null_extra_20261217.csv | 626 | 9681da9587394fe1 |
| 02_derived/c3_gate0c_secretome_20261217.json | 197 | 1e7d9634d97a16a6 |
| 02_derived/c3_gate0c_secretome_frail_genes_20261217.csv | 4248 | d15a516a21389a6e |
| 02_derived/c3_gate0c_secretome_restricted_celltype_20261217.csv | 6665 | d22393402a5cdde7 |
| 02_derived/c3_gate0c_tau_ct_20261217.csv | 522625 | 991b1c26f6c6762e |
| 02_derived/c3_gate0c_tau_stats_20261217.json | 251 | 4cf24a220a162c07 |
| 02_derived/c3_r1_tabula_null_20261217.csv | 371 | 3bd8c9df618a5392 |
| 02_derived/c3_v6_extra_20261218.json | 1959 | bdbde15e7c0b0c6f |
| 02_derived/organAging_GTEx_4x_FC_genes.json | 58355 | 066bf5b7ef09e2bf |
| 02_derived/tabula_top_celltype_by_gene_20261217.csv | 4159922 | 910f81804de89cd7 |
| 03_scripts/a7_30_c3_gate0.py | 2392 | 5fab4b34b540ef8f |
| 03_scripts/a7_31_c3_gate0b_oh_hpa.py | 2546 | e0e2805891d90a5d |
| 03_scripts/a7_32_c3_gate0c_nulls_secretome_tau.py | 5820 | a87559aa0dc8a63c |
| 03_scripts/a7_33_c3_r1_tabula.py | 2185 | a7301ad0fa3ef93b |
| 03_scripts/a7_40_c3_figdata.py | 7038 | f9a419ea98a4a9b8 |
| 03_scripts/a7_42_c3_repro_gaps.py | 5897 | 20888d5c3d2ea34a |
| 03_scripts/a7_72_c3_v6_interaction_deconv.py | 4024 | a8da3209cb232cef |
| 03_scripts/a7_73_c3_v6_final_revision.py | 6022 | 4a8bc141572e3bac |
| 03_scripts/make_fig1_C3.py | 3681 | 6d4523004dbf241b |
| 03_scripts/make_fig2_C3.py | 4039 | 4cae403eeeac18cf |
| 03_scripts/make_fig3_C3.py | 3885 | 18308b2ccc0f7ddb |
| 03_scripts/make_fig4_C3.py | 3730 | 609a282c512d91ee |
| 03_scripts/make_fig5_C3.py | 3484 | a171a8f9f40da764 |
| 03_scripts/style_natcommun.py | 3266 | dd76d28ee8a75884 |
| 03_scripts/tabula_aggregate.R | 982 | 9d6e996524cbd959 |
| 04_figures/Fig1_design_C3.pdf | 47600 | 030be36127a0d6be |
| 04_figures/Fig1_design_C3.png | 274562 | 11f741f8263a7354 |
| 04_figures/Fig2_organ_C3.pdf | 51747 | d5b23f447a86bc5e |
| 04_figures/Fig2_organ_C3.png | 330531 | e41e137ae11dc010 |
| 04_figures/Fig3_celltype_C3.pdf | 47575 | 546e3bf42b4aa952 |
| 04_figures/Fig3_celltype_C3.png | 318242 | ded45b98d0813251 |
| 04_figures/Fig4_robustness_C3.pdf | 48777 | 91504186ac40895e |
| 04_figures/Fig4_robustness_C3.png | 282779 | 7dc1623d18a2add0 |
| 04_figures/Fig5_tabula_C3.pdf | 46447 | 1484f8635eb68506 |
| 04_figures/Fig5_tabula_C3.png | 264111 | 11edac51fd323811 |
| 04_figures/Fig6_sensitivity_C3.pdf | 50389 | 46bf197acd2c1235 |
| 04_figures/Fig6_sensitivity_C3.png | 298299 | 0f6d03827f5d0162 |
| 04_figures/make_fig6_C3.py | 5176 | b2a48e5e98da885d |
| 05_manuscript/Manuscript_C3_bioRxiv_20261218-0902.md | 50806 | 9c2c1ee5bb28f2af |
| 05_manuscript/可复现性清单_文章A7_C3_20261217-2044.md | 4635 | 4aa1697fcd776f2a |
| README.md | 437 | 35f955afb50ba79f |
