## Supplementary material for "A cell-type-resolved expression map of the plasma proteomic signature of frailty": Reproducibility package: code, derived tables and figures: README.md

# C3 reproducibility package v1.1 (2026-12-18)

Code, derived tables and figures for: A cell-type-resolved expression map of the plasma proteomic signature of frailty.

Contents: 01_signature, 02_derived (incl. c3_v6_extra_20261218.json), 03_scripts (incl. a7_72/a7_73 and make_fig6), 04_figures (Fig1–Fig6), 05_manuscript (final v6 text + reproducibility checklist).
See MANIFEST.md for every file with bytes and sha256 prefix.
