## Supplementary figures and images for "A cell-type-resolved expression map of the plasma proteomic signature of frailty"

### Fig1_design_C3.pdf

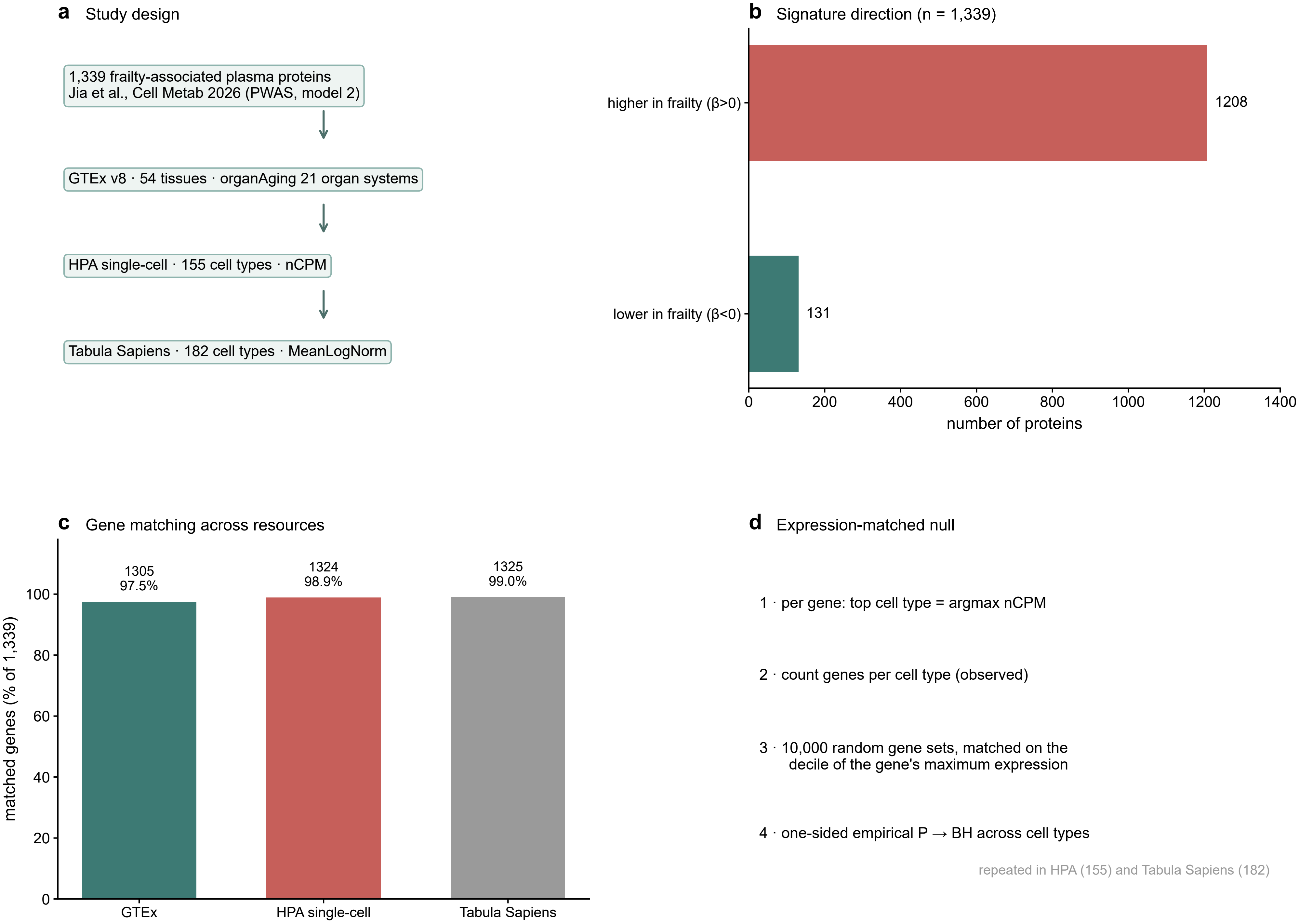

a Study design
1,339 frailty-associated plasma proteins
Jia et al., Cell Metab 2026 (PWAS, model 2)
GTEx v8 · 54 tissues · organAging 21 organ systems
HPA single-cell · 155 cell types · nCPM
Tabula Sapiens · 182 cell types · MeanLogNorm
b Signature direction (n = 1,339)
higher in frailty (β>0)
1208
lower in frailty (β<0)
131
0 200 400 600 800 1000 1200 1400
number of proteins
c Gene matching across resources
matched genes (% of 1,339)
0 20 40 60 80 100
1305
97.5%
1324
98.9%
1325
99.0%
GTEx
HPA single-cell
Tabula Sapiens
d Expression-matched null
1 · per gene: top cell type = argmax nCPM
2 · count genes per cell type (observed)
3 · 10,000 random gene sets, matched on the
decile of the gene's maximum expression
4 · one-sided empirical P → BH across cell types
repeated in HPA (155) and Tabula Sapiens (182)

### Fig1_design_C3.png

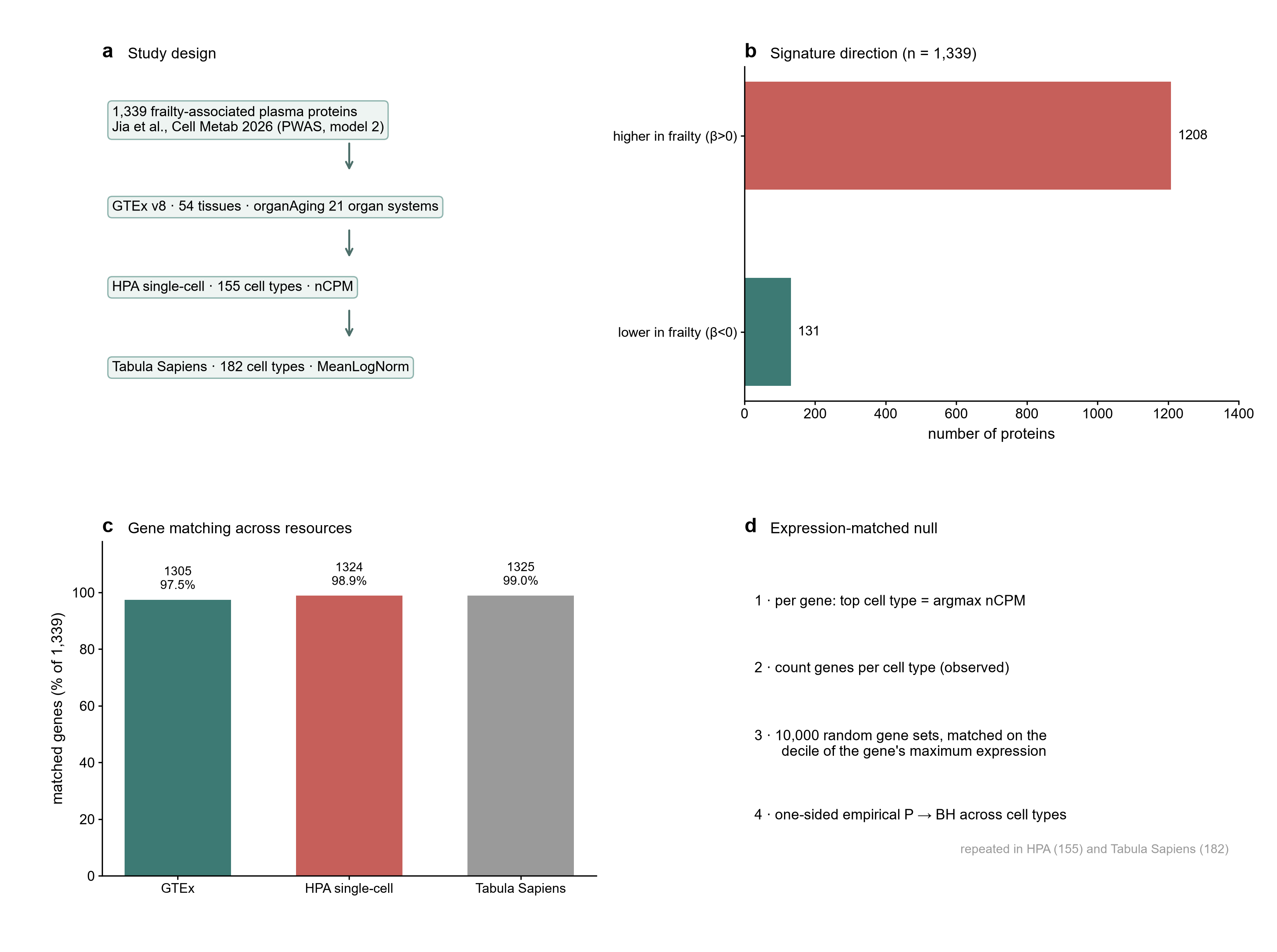

### Fig2_organ_C3.pdf

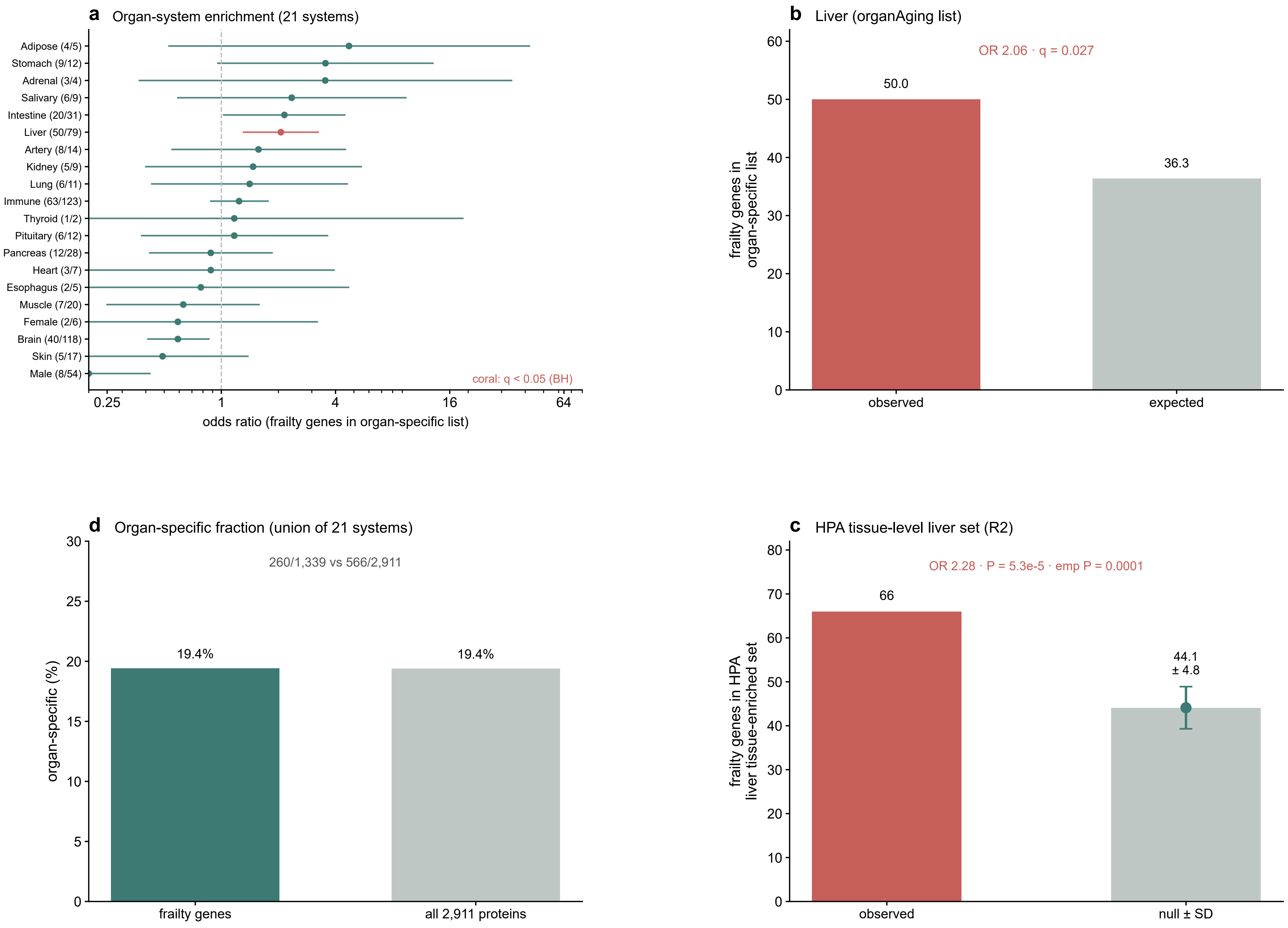

a Organ-system enrichment (21 systems)
Adipose (4/5)
Stomach (9/12)
Adrenal (3/4)
Salivary (6/9)
Intestine (20/31)
Liver (50/79)
Artery (8/14)
Kidney (5/9)
Lung (6/11)
Immune (63/123)
Thyroid (1/2)
Pituitary (6/12)
Pancreas (12/28)
Heart (3/7)
Esophagus (2/5)
Muscle (7/20)
Female (2/6)
Brain (40/118)
Skin (5/17)
Male (8/54)
coral: q < 0.05 (BH)
0.25 1 4 16 64
odds ratio (frailty genes in organ-specific list)
b Liver (organAging list)
OR 2.06 · q = 0.027
50.0
36.3
0 10 20 30 40 50 60
frailty genes in organ-specific list
observed
expected
d Organ-specific fraction (union of 21 systems)
260/1,339 vs 566/2,911
19.4%
19.4%
0 5 10 15 20 25 30
organ-specific (%)
frailty genes
all 2,911 proteins
c HPA tissue-level liver set (R2)
OR 2.28 · P = 5.3e-5 · emp P = 0.0001
66
44.1 ± 4.8
0 10 20 30 40 50 60 70 80
frailty genes in HPA liver tissue-enriched set
observed
null ± SD

### Fig2_organ_C3.png

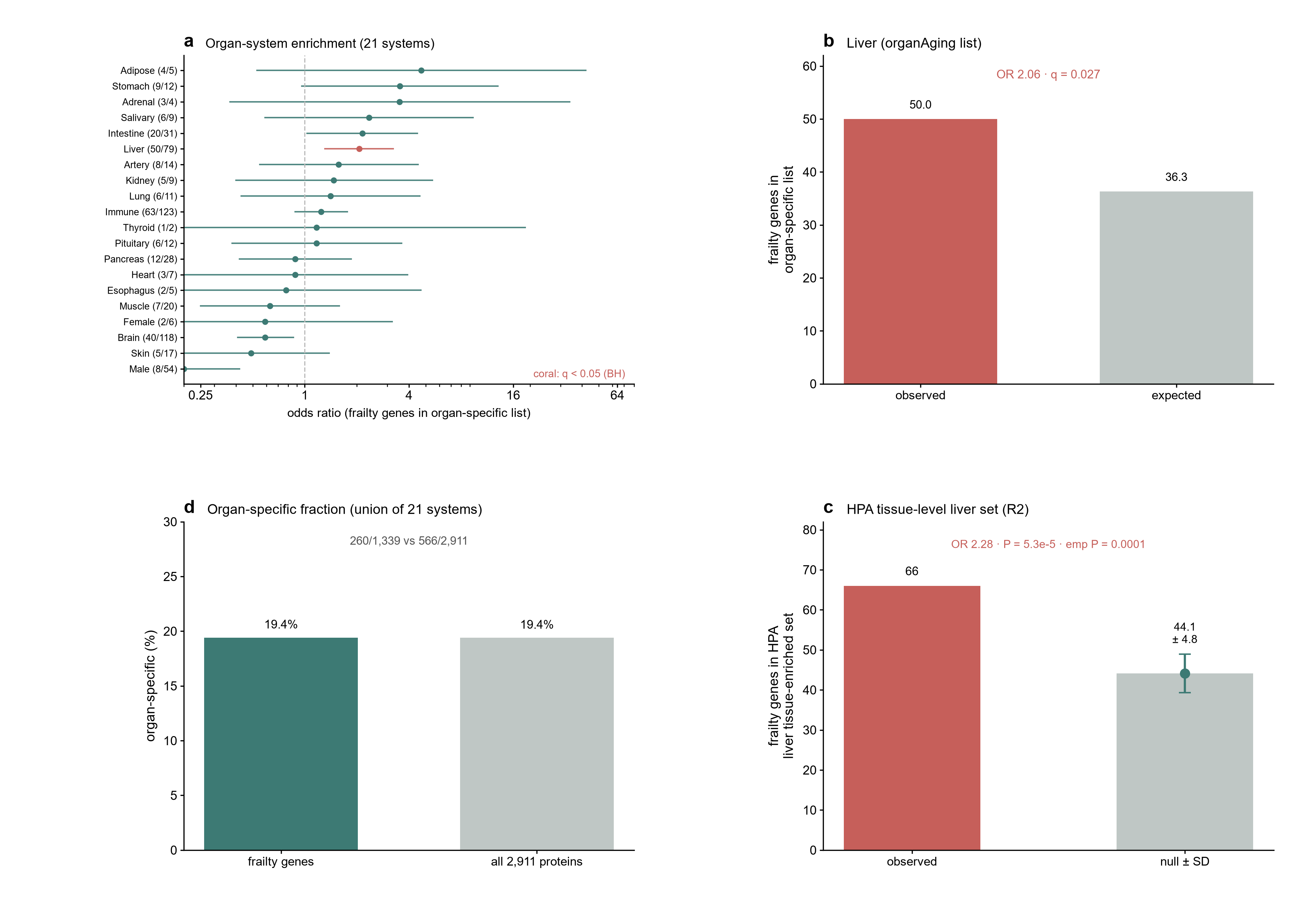

### Fig3_celltype_C3.pdf

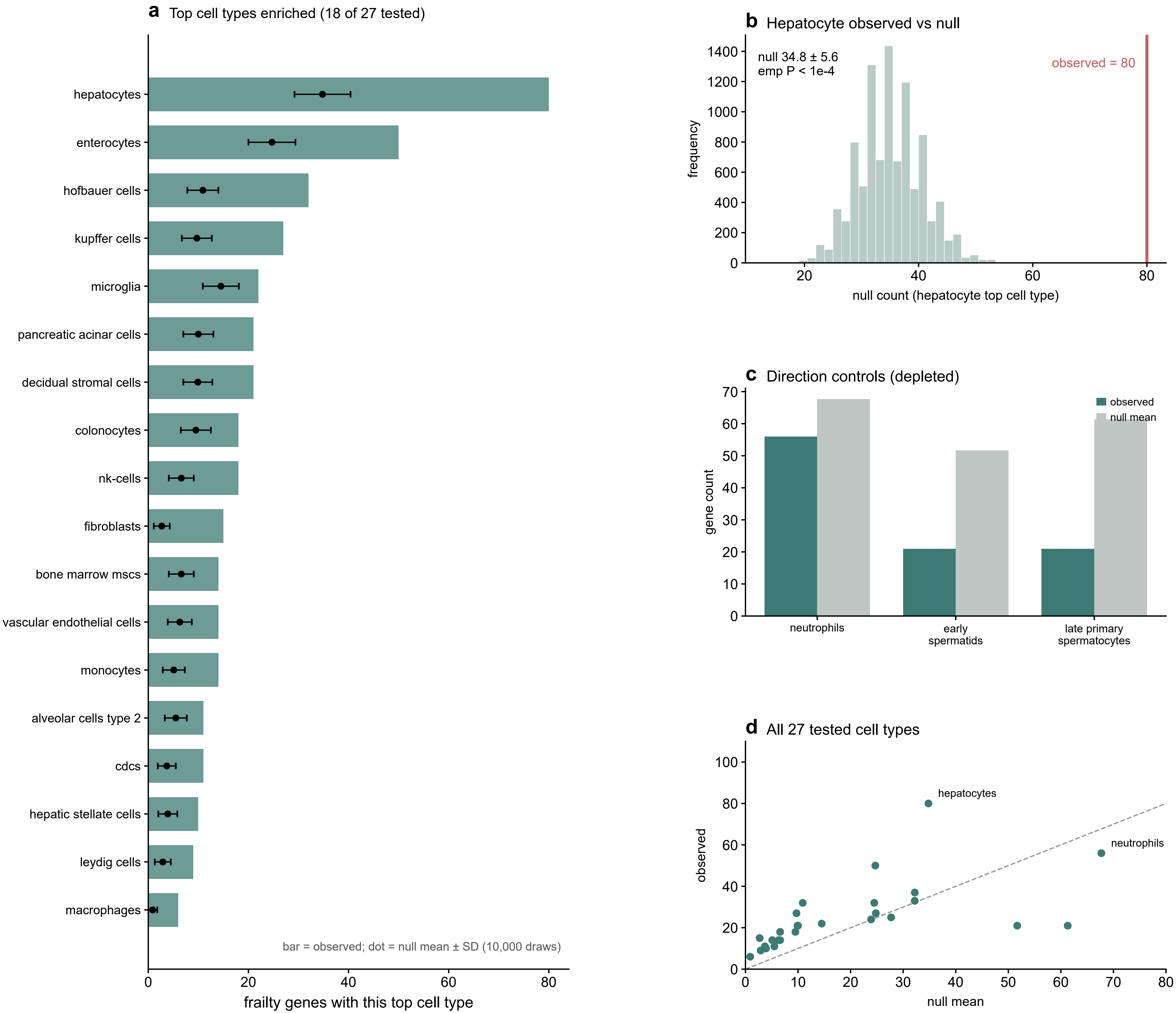

a Top cell types enriched (18 of 27 tested)
hepatocytes
enterocytes
hofbauer cells
kupffer cells
microglia
pancreatic acinar cells
decidual stromal cells
colonocytes
nk-cells
fibroblasts
bone marrow mscs
vascular endothelial cells
monocytes
alveolar cells type 2
cdcs
hepatic stellate cells
leydig cells
macrophages
bar = observed; dot = null mean ± SD (10,000 draws)
0 20 40 60 80
frailty genes with this top cell type

b Hepatocyte observed vs null
null 34.8 ± 5.6
emp P < 1e-4
observed = 80
frequency
1400
1200
1000
800
600
400
200
0
20 40 60 80
null count (hepatocyte top cell type)

c Direction controls (depleted)
observed
null mean
gene count
70
60
50
40
30
20
10
0
neutrophils
early spermatids
late primary spermatocytes

d All 27 tested cell types
hepatocytes
neutrophils
observed
100
80
60
40
20
0
0 10 20 30 40 50 60 70 80
null mean

### Fig3_celltype_C3.png

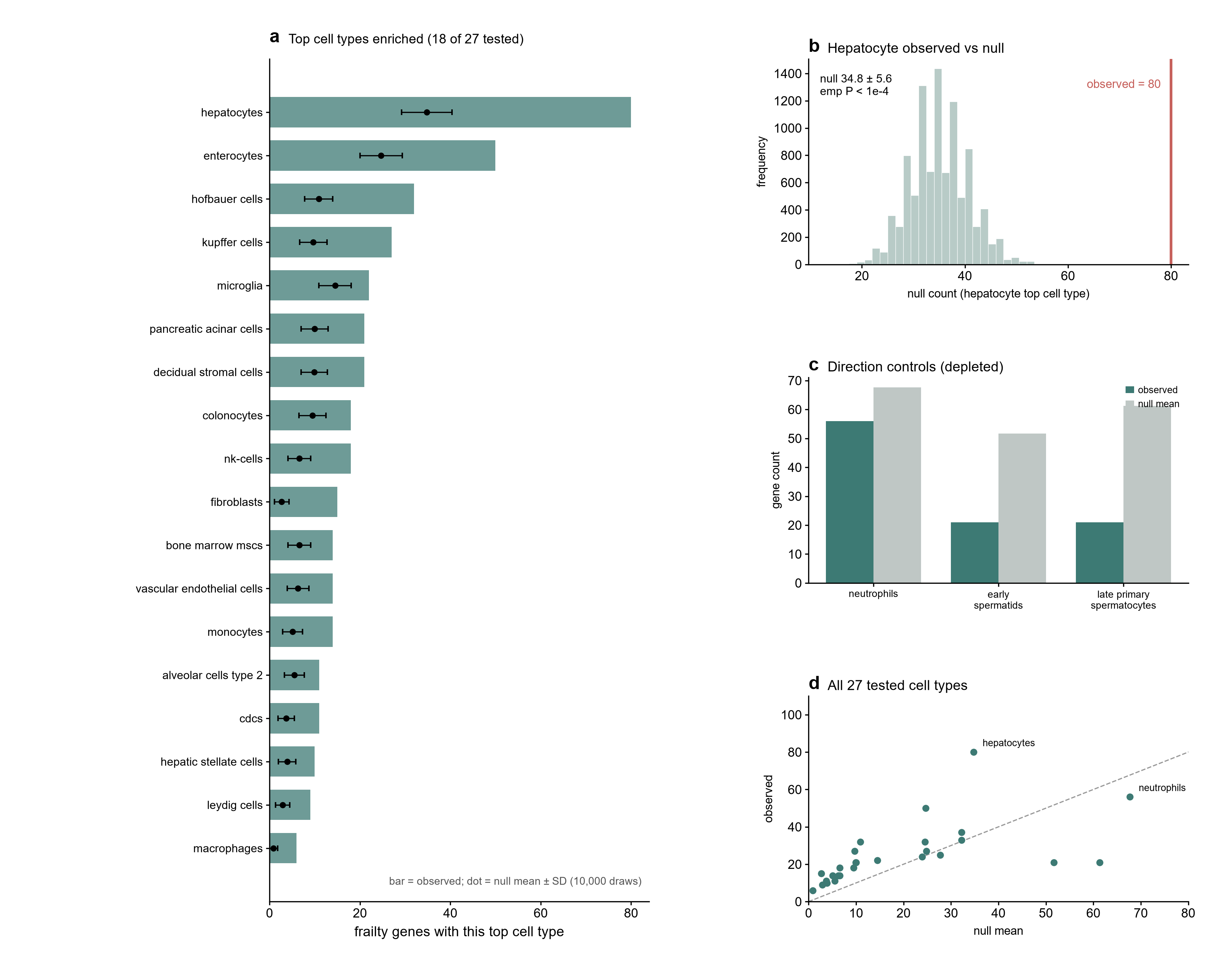

### Fig4_robustness_C3.pdf

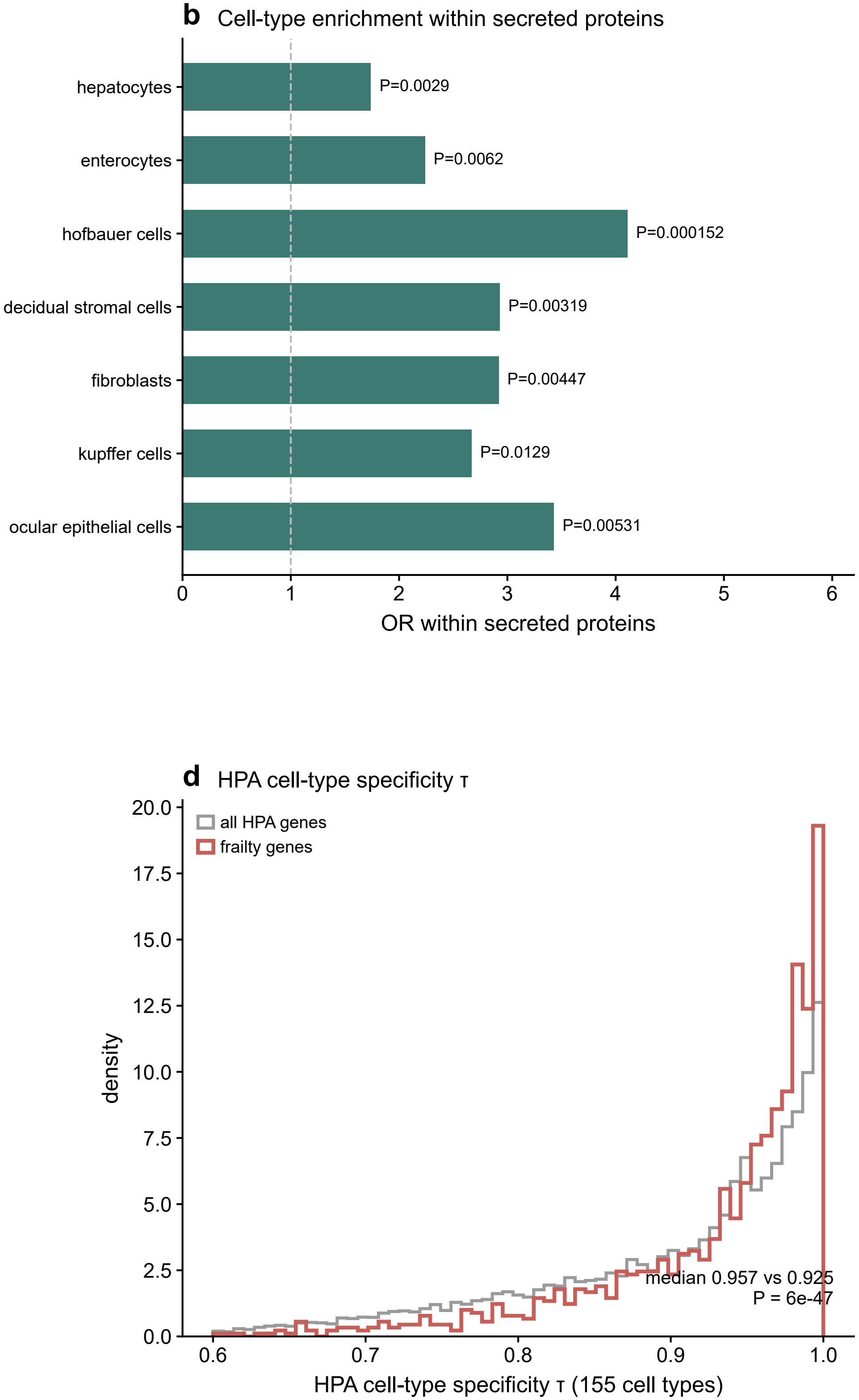

a Secretome annotation (HPA)
OR 7.81 · P = 9e-228 · 620/1,324
secreted (%)
0
20
40
60
46.8%
12.5%
frailty genes
all HPA genes
b Cell-type enrichment within secreted proteins
hepatocytes P=0.0029
enterocytes P=0.0062
hofbauer cells P=0.000152
decidual stromal cells P=0.00319
fibroblasts P=0.00447
kupffer cells P=0.0129
ocular epithelial cells P=0.00531
0 1 2 3 4 5 6
OR within secreted proteins
c GTEx tissue-specificity τ
all 2,911 proteins
frailty genes
density
0 2 4 6 8
median 0.861 vs 0.831
P = 2.6e-6
0.3 0.4 0.5 0.6 0.7 0.8 0.9 1.0
GTEx tissue specificity τ (54 tissues)
d HPA cell-type specificity τ
all HPA genes
frailty genes
density
0.0 2.5 5.0 7.5 10.0 12.5 15.0 17.5 20.0
median 0.957 vs 0.925
P = 6e-47
0.6 0.7 0.8 0.9 1.0
HPA cell-type specificity τ (155 cell types)

### Fig4_robustness_C3.png

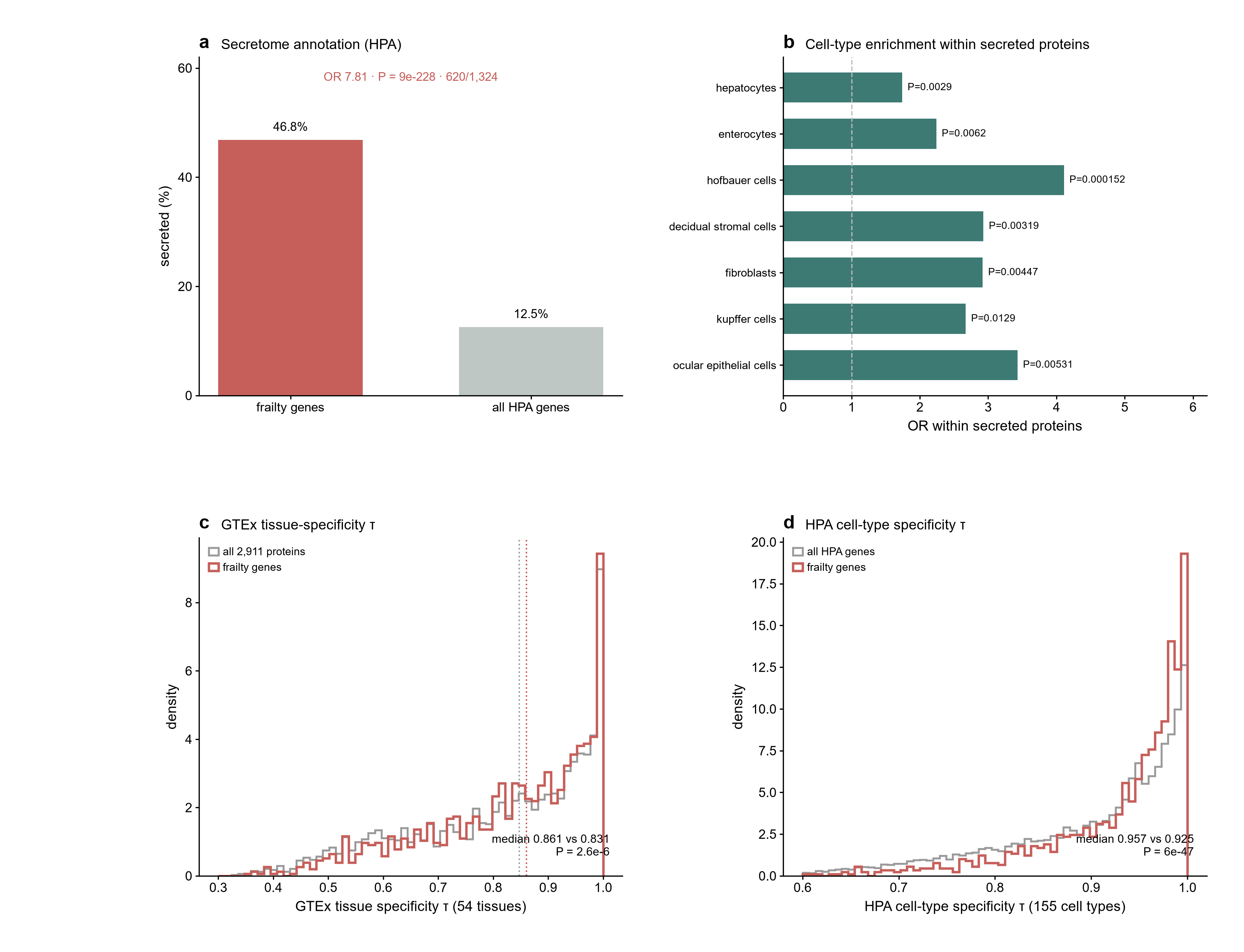

### Fig5_tabula_C3.png

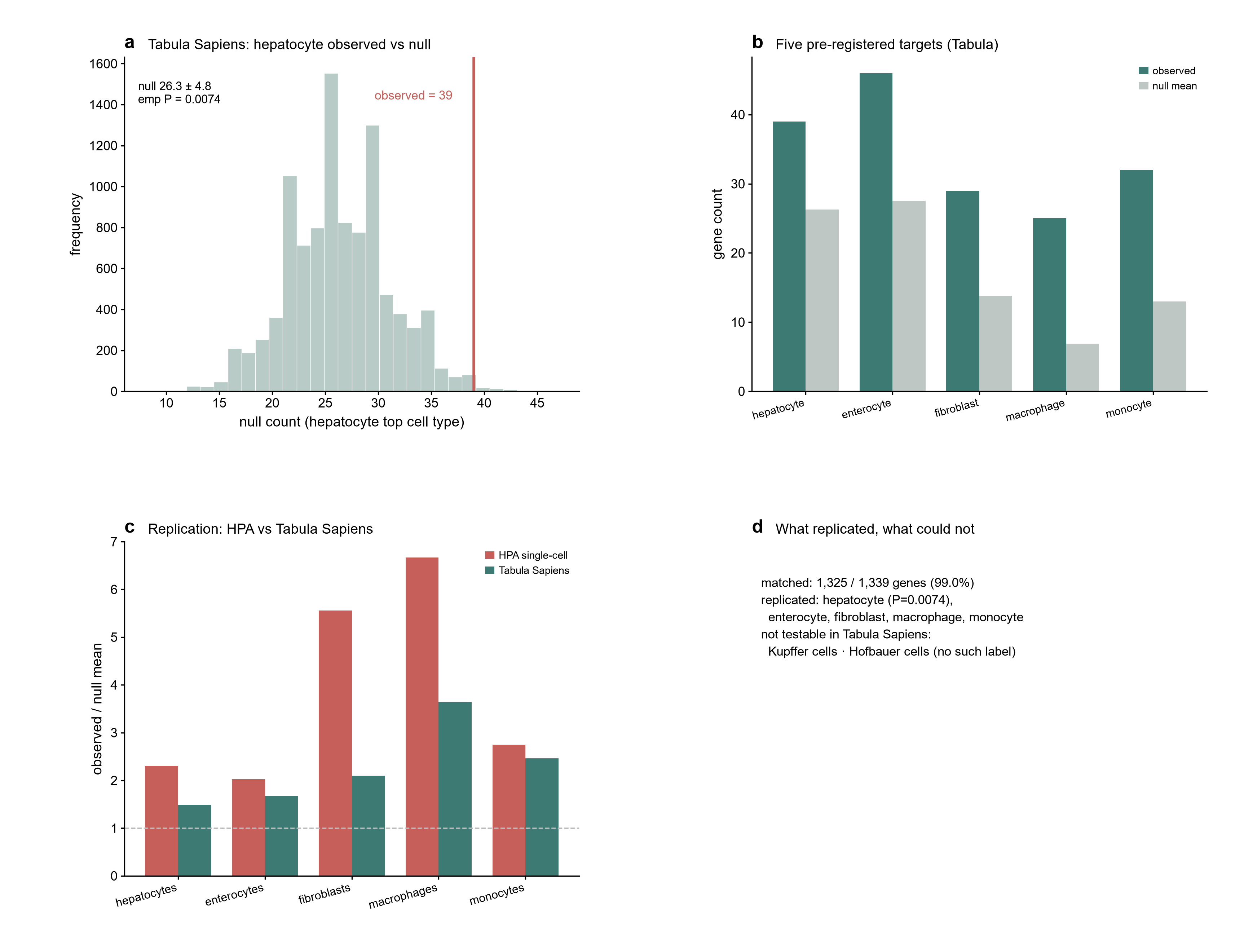

### Fig6_sensitivity_C3.pdf

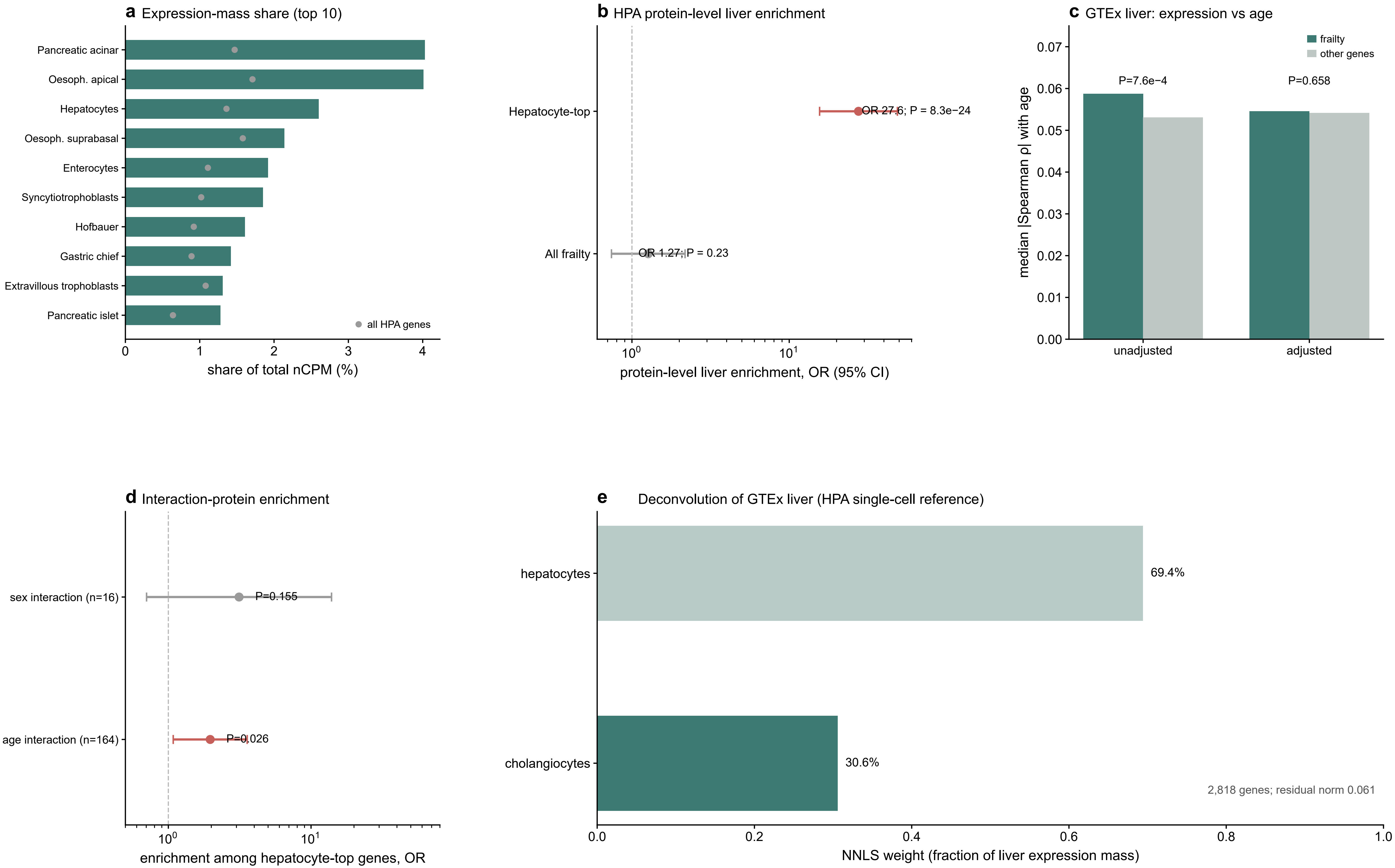

a Expression-mass share (top 10)
Pancreatic acinar
Oesoph. apical
Hepatocytes
Oesoph. suprabasal
Enterocytes
Syncytiotrophoblasts
Hofbauer
Gastric chief
Extravillous trophoblasts
Pancreatic islet
all HPA genes
0 1 2 3 4
share of total nCPM (%)
b HPA protein-level liver enrichment
Hepatocyte-top
OR 27.6; P = 8.3e−24
All frailty
OR 1.27; P = 0.23
$10^0$ $10^1$
protein-level liver enrichment, OR (95% CI)
c GTEx liver: expression vs age
frailty
other genes
P=7.6e−4
P=0.658
0.07
0.06
0.05
0.04
0.03
0.02
0.01
0.00
median |Spearman ρ| with age
unadjusted
adjusted
d Interaction-protein enrichment
sex interaction (n=16)
P=0.155
age interaction (n=164)
P=0.026
$10^0$ $10^1$
enrichment among hepatocyte-top genes, OR
e Deconvolution of GTEx liver (HPA single-cell reference)
hepatocytes
69.4%
cholangiocytes
30.6%
2,818 genes; residual norm 0.061
0.0 0.2 0.4 0.6 0.8 1.0
NNLS weight (fraction of liver expression mass)

### Fig6_sensitivity_C3.png

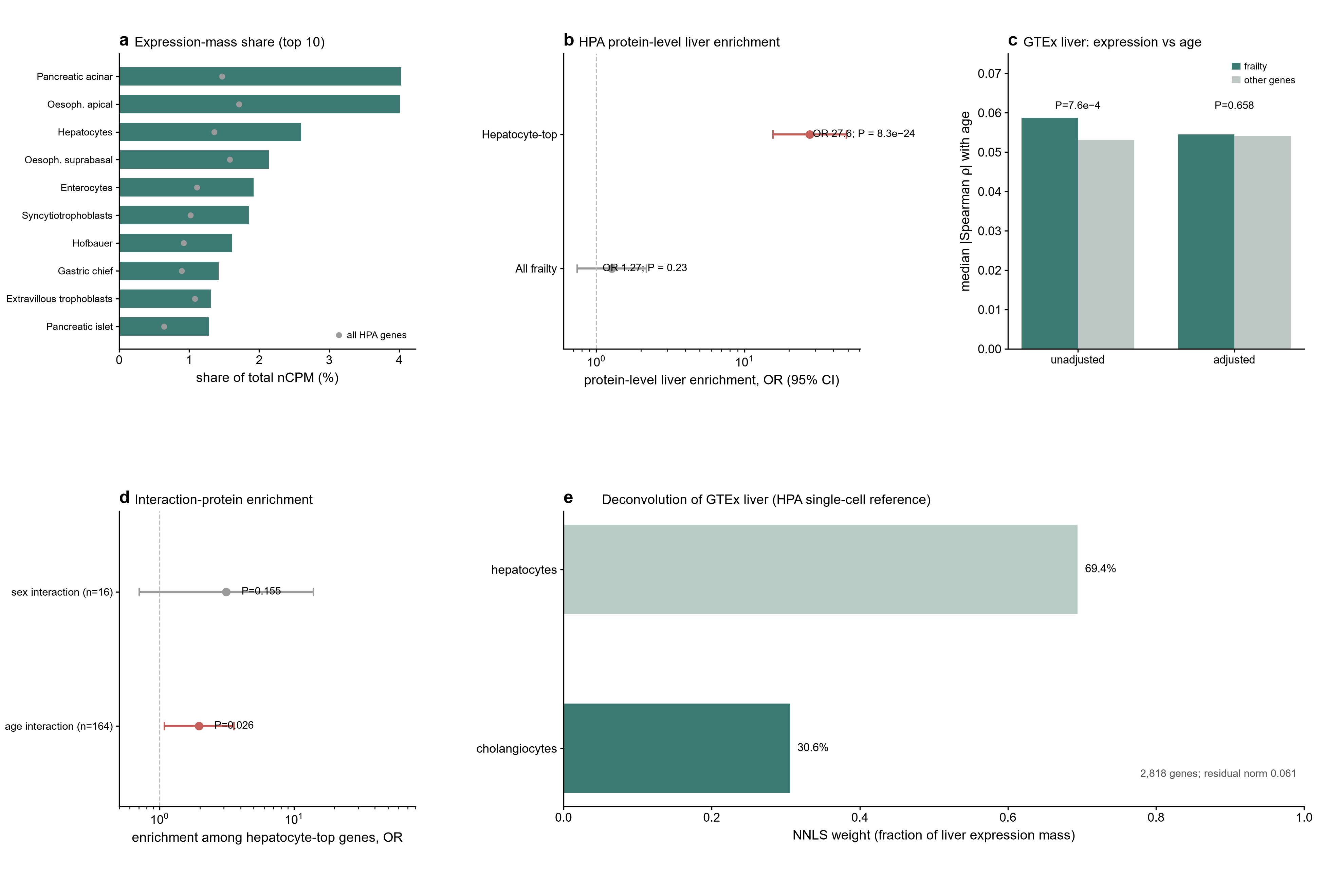
